# Delay-Compensated Distributed Coordination Across Brain Areas Reconciles Functional Specialization And Brain-Wide Representations

**DOI:** 10.64898/2026.12.06.771751

**Authors:** Sneha Aenugu, John C. Doyle, Terrence J. Sejnowski

**Affiliations:** Salk Institute for Biological Studies, La Jolla, CA, USA; Division of Engineering and Applied Sciences, California Institute of Technology, Pasadena, CA, USA; Department of Neurobiology, University of California at San Diego, La Jolla, CA, 92093, USA

## Abstract

Recent brain-wide recordings have revealed widespread representations of behavioral variables across functionally diverse neural circuits, challenging traditional notions of functional specialization [1–5]. Here, we ask whether distributed representations themselves arise from the computational requirements of coordination among specialized regions. We introduce delay-compensated distributed coordination (DC^2^), a theoretical framework in which modules exchange predictive information to maintain temporally aligned representations despite communication delays. Because accurate prediction often requires contextual information about other task variables, individual modules acquire representations relevant to computations elsewhere in the network. Using recurrent neural networks trained with module-specific predictive and reinforcement learning objectives, we demonstrate this principle in two behavioral tasks. In a real-time sensorimotor tracking task, reciprocal predictive communication gives rise to mixed sensory and motor representations, with the sensory module anticipating the consequences of motor actions before they occur. In silico perturbations identify experimentally testable signatures of this coordination. In reward-guided navigation, visual, motor, hippocampal, and basal ganglia modules coordinate through learned communication pathways, giving rise to widespread spatial representations despite distinct computational objectives. The coexistence of distributed representations and differentiated task engagement in hypothetical metabolic signals suggests a possible reconciliation between brain-wide electrophysiological observations and functional localization inferred from neuroimaging. Together, our results suggest that distributed representations may emerge from the computational requirements of coordinating functionally specialized circuits under biological constraints, positioning DC^2^ as a candidate mechanism for brain-wide coordination of behavior.

**Author summary:** Different regions of the brain are thought to perform specialized functions. Yet recent experiments show that information about movement, location, and reward is represented throughout the brain. Why should brain regions performing different functions contain so much overlapping information? We propose that this overlap arises from the need for brain regions to coordinate their activities despite the time it takes for neural signals to travel. Rather than communicating only what is happening now, brain regions can predict what will happen by the time their signals arrive. Making these predictions often requires information from other regions. For example, to anticipate what we will see, sensory regions need information about how we are about to move. Using computational models of movement and navigation, we demonstrate how this principle, which we call delay-compensated distributed coordination (DC^2^), can give rise to widespread representations across specialized brain regions. Our findings suggest that the widespread representation of information across the brain may be a consequence of how specialized regions work together to generate behavior.

## 1 Introduction

The brain is a distributed system, with its highly interconnected regions operating in concert to generate behavior. Even in primary sensory areas, where one might expect neural activity to be predominantly driven by sensory inputs, intracortical connectivity dominates. In the primary visual cortex, thalamic afferents conveying sensory information account for less than 10% of excitatory synapses in their principal target layer, while intracortical connections constitute the predominant source of synaptic input [6]. Together with extensive reciprocal projections between cortical areas, this anatomical organization suggests that specialized neural computations are embedded within a broader network of recurrent interactions. A fundamental question, then, is how the computations performed by individual neural circuits are coordinated across this distributed architecture to generate coherent behavior.

Reductionist investigations in neuroscience have helped identify functional circuits underlying specific behaviors — the Drosophila head-direction circuit [7], the vestibulo-ocular reflex circuit [8], and the songbird song-production circuit [9]. Understanding the contributions of these circuits to coordinated behavior, however, is complicated by the recurrent nature of their interactions. Motor efference copies, for instance, provide sensory regions with information about impending motor actions, embedding sensory processing within the context of ongoing motor computations [10]. On a broader anatomical scale, extensive fiber tracts connect the cortex with the basal ganglia and the cerebellum through recurrent pathways spanning multiple timescales [11, 12]. Even within local spinal circuits, alternating movements during locomotion emerge through reciprocal interactions between populations of inhibitory neurons [13]. Across these spatial and temporal scales, neural activity within a circuit is both a product of its interactions with other circuits and a contributor to their ongoing computations, making it difficult to disentangle the computational contributions of individual circuits.

Investigations of neural activity across multiple brain regions have begun to reveal the extent of these distributed computations. Early evidence emerged from multivariate analyses of fMRI data, which revealed representations of faces across cortical regions beyond the fusiform face area [14]. Recent advances in neural recording techniques have enabled these investigations at cellular resolution through simultaneous recordings from numerous brain regions in behaving animals [15, 16]. A striking observation emerging from these studies is the extent to which individual behavioral variables are represented across the brain. Widespread representations have been observed for impending motor actions and reward feedback [1], prior information guiding decision-making [2], and spontaneous facial movements [3, 4]. More recently, spatial representations resembling hippocampal place fields have been observed across anatomically and functionally diverse brain regions [5]. These observations have prompted a reconsideration of traditional notions of functional specialization [17–19]. Yet evidence for regional specialization remains compelling, both from well-characterized functional circuits and from anatomical and molecular mapping studies revealing a highly structured spatial organization of neuronal cell types [20, 21]. A fundamental challenge is therefore to understand how functional specialization and distributed representations coexist within the same neural architecture.

Here, we ask whether the widespread representation of behavioral variables is itself a consequence of the computational requirements of coordination among functionally specialized regions. A central dimension of this problem is *time*. Because neural processing and transmission introduce delays, information received from other regions may describe a task state that has already evolved by the time it becomes available. How, then, can distributed neural circuits maintain temporally aligned representations of an evolving task state despite these delays?

The challenge of coordinating distributed computations in the presence of delays is not unique to biological systems but is also a central problem in control theory. Classical centralized control architectures rely on a controller that collects sensory information and issues control commands, an organization that is poorly suited to systems with spatially distributed sensing and actuation and constrained communication. System-level synthesis (SLS) provides a mathematical framework for designing distributed controllers that operate under spatial and temporal communication constraints [22], with applications to large-scale interconnected systems such as power grids, transportation systems, and communication networks.

Rather than directly parameterizing the controller, SLS parameterizes the closed-loop system responses — mappings from disturbances to system states and control actions — allowing optimization subject to constraints on their spatial and temporal structure. This formulation enables global control objectives to be achieved through localized computations and constrained communication, providing an architectural perspective particularly relevant to biological neural systems. However, while SLS establishes principles for synthesizing distributed control architectures [23], it does not inherently prescribe how individual modules learn the internal representations necessary for coordination.

Two computations central to extending this framework to biological systems are memory and prediction. Because individual circuits have access to only partial and delayed observations of the task state, they must integrate information over time to infer its underlying state. Memory, supported by recurrent neural dynamics, provides a substrate for this computation. Prediction, in turn, enables neural circuits to anticipate the evolution of task variables and compensate for delays [24]. In a distributed architecture, such predictions may serve not only the computational objectives of individual circuits but also the temporal requirements of computations performed elsewhere in the network.

The role of memory and prediction in inter-module coordination was explored in a previous control-theoretic study of motor efference copies [25], which demonstrated how recurrent feedback within and between modules enables state estimation and predictive compensation for sensing, actuation, and communication delays. While this study established a computational basis for predictive coordination, it left open the question of how the representations and communication pathways necessary for such coordination could emerge through learning.

To address this question, we draw upon the architectural principles of SLS to formulate a theory of brain-wide coordination — delay-compensated distributed coordination (DC^2^) — in which predictive representations and inter-module communication are acquired through learning. We model individual modules as recurrent neural networks trained according to their specialized computational objectives. These modules communicate through predictive latent embeddings whose information content is shaped by the computational requirements of receiving modules. By anticipating the evolution of task variables over the duration of neural transmission delays, these messages enable interacting modules to maintain approximately temporally aligned representations of the evolving task state. Crucially, when the dynamics of task variables are interdependent, predicting their evolution requires contextual information about other variables, some of which may be represented in other modules. Consequently, in learning to perform their specialized computations, individual modules may also acquire representations of variables relevant to computations elsewhere in the network. DC^2^ thereby provides a mechanistic account of how distributed representations can emerge from the computational requirements of coordination among functionally specialized modules.

We investigate the computational principles of DC^2^ in two case studies. First, using a two-module sensorimotor system performing a real-time tracking task, we examine how predictive communication enables coordination in the presence of sensing, actuation, and communication delays. Through in silico perturbation experiments, we investigate the causal contributions of predictive messages to sensorimotor coordination and identify potential signatures of such interactions in biological neural systems. We then extend DC^2^ to a more heterogeneous architecture comprising visual, motor, hippocampal, and basal ganglia modules performing a reward-guided navigation task derived from [5]. This model allows us to investigate how modules with distinct computational objectives coordinate through learned communication pathways, giving rise to distributed representations of task variables across the network. Together, these case studies illustrate how predictive coordination can integrate specialized neural computations in pursuit of a common behavioral objective.

## 2 Results

### 2.1 Delay-compensated distributed coordination (DC^2^) as a framework for brain-wide coordination

In the DC^2^ framework, we consider a distributed system of functionally specialized modules whose local computations collectively serve a global behavioral objective. Each module operates under constraints imposed by delays in local processing and inter-module communication. Within this architecture, each module uses recurrent processing to forecast task variables relevant to its local computational objective and communicates these forecasts to neighboring modules through predictive latent states. Receiving modules learn to extract information from these messages that is relevant to their own computations, thereby compensating for communication delays.

Figure 1a illustrates the sensorimotor architecture of DC^2^, in which modules interact through sparse, recurrent connections. Sensory and motor modules couple the system to the environment, with delays associated with sensing (*τ*_*s*_), actuation (*τ*_*a*_), and environmental dynamics (*τ*_*e*_). To illustrate how DC^2^ facilitates temporal alignment within this architecture, we consider a pair of interacting modules, *X* and *Y* , responsible for estimating task variables *x* and *y*, respectively (Figure 1b). At time *t*, module *X* uses its recurrent state to generate forecasts of variable *x* over a prediction horizon *H*. These forecasts, or a compressed latent representation thereof, are communicated to module *Y* through a channel with transmission delay *τ*_*xy*_. When the message arrives at time *t* + *τ*_*xy*_, the forecast 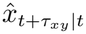 provides an estimate of the current value of *x*, provided that *H ≥ τ*_*xy*_. Through learning, module *Y* can extract temporally relevant information from the incoming message in service of its local computational objective. By communicating predictions of their future states, interacting modules can maintain approximately time-aligned estimates of task-relevant variables, facilitating coordinated behavior despite communication delays.

**Figure 1:**
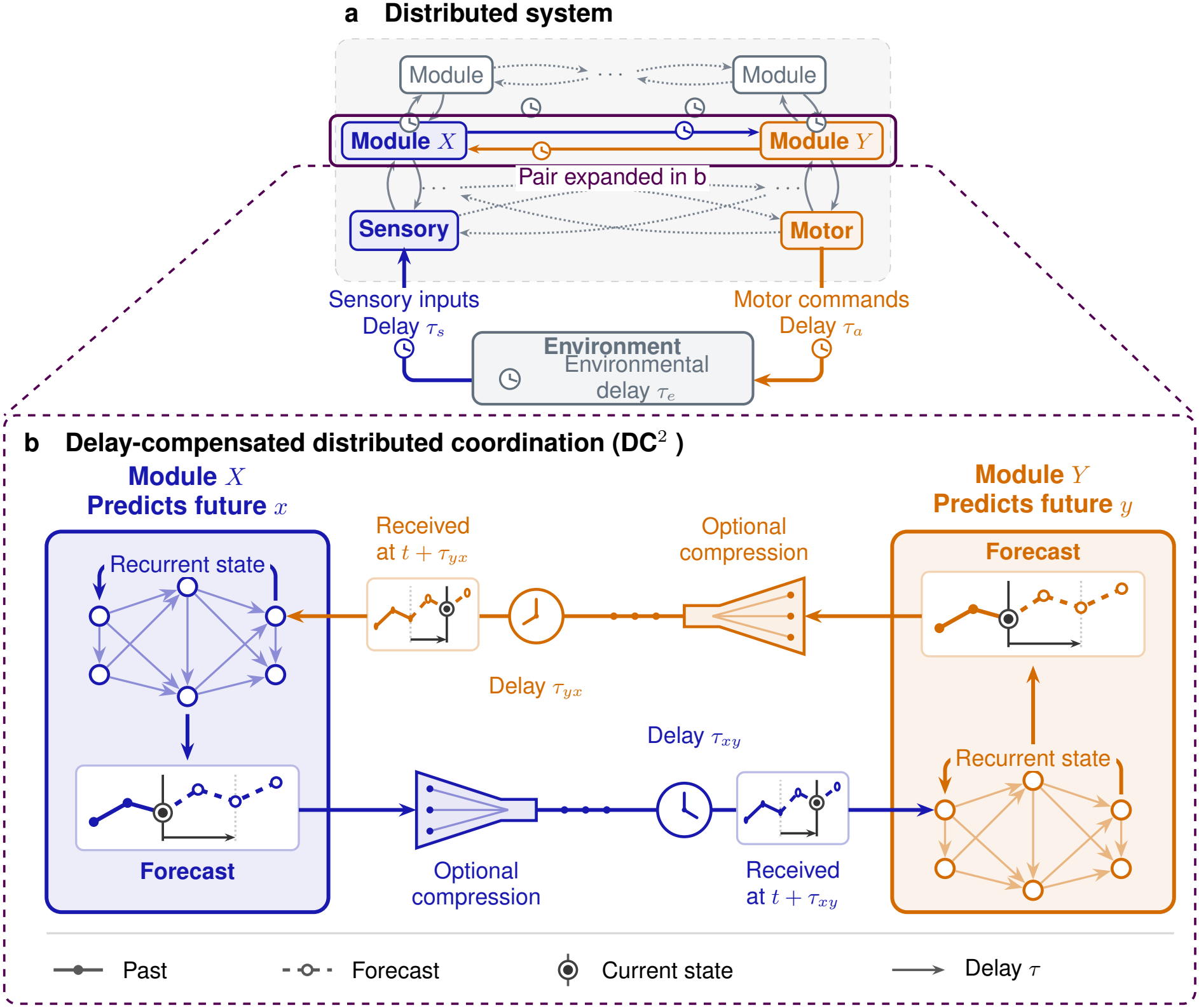
Delay-compensated distributed coordination (DC^2^) as a framework for brain-wide coordination (*Results 2.1*) **(a)** Functionally specialized modules interact through delayed communication within a distributed network. Sensory and motor modules close the sensorimotor loop through the environment, with sensing delay *τ*_*s*_, actuation delay *τ*_*a*_, and environmental delay *τ*_*e*_. The highlighted intermediate modules X and Y are expanded in panel (b). **(b)** Modules X and Y integrate incoming information through recurrent processing to predict the evolution of their respective task variables *x* and *y*. Predictive information is communicated through latent embeddings, from which receiving modules extract information relevant to their computational objectives. Clock symbols denote communication delays *τ*_*xy*_ and *τ*_*yx*_. Solid traces and filled markers indicate available history, while dashed traces and open markers indicate forecasts. The current-state marker advances during transmission, illustrating how a previously predicted state can become relevant at message arrival. Predictive communication thereby supports the temporal alignment of task representations across interacting modules.

The ability of module *X* to forecast *x* depends on its access to other task variables that influence the dynamics of *x*. If the evolution of *x* depends on *y*, predictive messages from module *Y* provide context for state estimation in module *X*. In learning to estimate the dynamics of *x*, module *X* may therefore acquire representations of *y*, despite not being explicitly tasked with estimating it. If this dynamical dependence is reciprocal, module *Y* may similarly acquire representations of *x*. Within the DC^2^ framework, functional specialization is thus defined by the computations performed within a module rather than by the exclusive representation of particular task variables.

We first examine these principles in a two-module sensorimotor tracking task, investigating how predictive communication between sensory and motor modules facilitates control under delays.

### 2.2 DC^2^ improves sensorimotor tracking performance in the presence of delays

We consider a one-dimensional tracking task in which an agent must minimize the deviation of a cursor from a moving target (Figure 2c). Target trajectories are generated by superimposing sinusoids whose periods, amplitudes, and phases are sampled independently in each episode. To introduce uncertainty in motor execution, the agent’s nominal motor command is mixed with a randomly selected positive or negative command with a probability of 25%. The continuously evolving target and stochastic motor perturbations pose a challenge for accurate tracking in the presence of sensorimotor delays.

**Figure 2:**
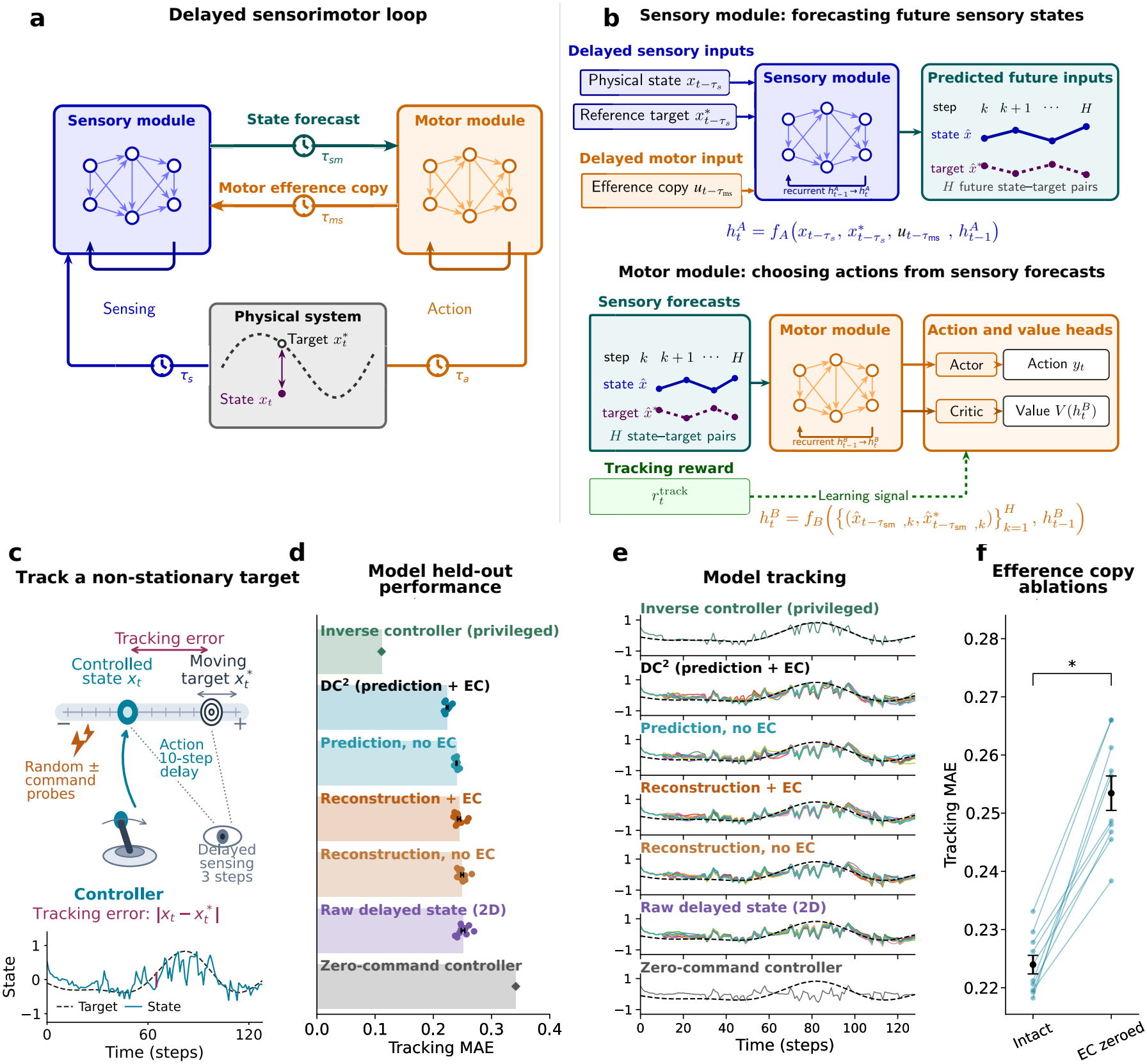
Predictive communication enables sensorimotor coordination under delays (*Results 2.2*) **(a)** Delayed sensorimotor loop performing a tracking task within the DC^2^ framework. The sensory module receives observations with sensing delay *τ*_*s*_, while motor commands affect the environment after actuation delay *τ*_*a*_. Sensory forecasts reach the motor module with communication delay *τ*_*sm*_, and efference copies of issued motor commands reach the sensory module with delay *τ*_*ms*_. *Figure 2a: Methods* **(b)** Specialized computational objectives of the sensory and motor modules. The sensory module integrates delayed sensory observations and motor efference copies to forecast future states. The motor module integrates incoming sensory forecasts to generate motor commands, learning its control policy through an actor–critic objective. *Figure 2b: Methods* **(c)** One-dimensional tracking task in which the agent follows a moving target despite sensing and actuation delays. After the first 20 simulation steps, motor commands are randomly perturbed with a probability of 25% per step, providing probes of predictive sensorimotor coordination. *Figure 2c: Methods* **(d)** The DC^2^ model achieves the lowest mean absolute tracking error (MAE) among the learned models, including matched controls in a 2 *×*2 factorial design varying predictive supervision and efference copy (EC) availability, and a raw delayed-state baseline. Two fixed controllers provide reference benchmarks. The zero controller always issues a nominal command of zero. The inverse controller has access to the true state, actual command history, system dynamics, and target at *t* + *τ*_*a*_ + 1, but not future noise or command perturbations. **(e)** Illustrative tracking trajectories from a shared test episode with matched initial state, reference trajectory, process noise, and command-perturbation schedule. Dashed black line: target trajectory; colors: ten independent training seeds. **(f)** Test-time ablation of efference copies (EC) in trained DC^2^ networks increases tracking MAE relative to the corresponding EC-intact networks (two-sided paired *t*-test across ten seeds, *p* = 1.88 *×* 10^*−*6^). *Figure 2d,e,f: Methods*

Consider a sensorimotor system performing this task in the presence of sensory, communication, and actuation delays. At time *t*, the cursor position *x*_*t*_ and target position 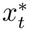 define a tracking error of 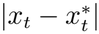. Information about these states reaches the sensory module at time *t* + *τ*_*s*_ and is subsequently relayed to the motor module, arriving at time *t* + *τ*_*s*_ + *τ*_*sm*_. The resulting control command is executed at time *t*^*′*^ = *t* + *τ*_*s*_ + *τ*_*sm*_ + *τ*_*a*_. By the time the command is executed, both the cursor and target may have moved, rendering the original sensory information outdated.

To compensate for these delays, we implement the DC^2^ architecture through recurrent interactions between sensory and motor modules (Figure 2a). The sensory module communicates forecasts of sensory states to the motor module, which in turn provides information about impending motor actions through efference copies. As illustrated in Figure 2b, the sensory module integrates delayed observations of the cursor 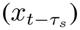 and target 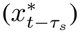 with delayed efference copies 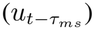 through its recurrent dynamics to forecast the evolution of both sensory variables over a prediction horizon *H*. The motor module integrates incoming sensory forecasts through its recurrent dynamics to generate control commands. Although the two modules interact recurrently, they are trained using distinct local learning objectives. The sensory module updates its recurrent weights by minimizing the discrepancy between its forecasts and the corresponding sensory observations when they arrive. The motor module learns its control policy through reinforcement learning, using the delayed tracking error communicated by the sensory module. Importantly, neither module has access to privileged information during training or execution; all observations, inter-module messages, and reinforcement signals are subject to the delays imposed by the system.

To isolate the contributions of predictive estimation and efference copy communication to tracking performance, we constructed matched control models using a 2 *×*2 factorial design, varying the objective of the sensory module (future state estimation versus current-state reconstruction) and the availability of efference copies (intact versus absent). We additionally considered a model in which the sensory module relays raw delayed observations to the recurrent motor module. Two reference controllers were included for comparison: a hand-built inverse controller with privileged access to sensory states and a controller that always outputs zero. The DC^2^ model, which combines future state estimation with efference copy communication, achieves the lowest mean absolute tracking error (MAE) among the matched control models. Its performance remains below that of the privileged inverse controller, which operates without the same informational constraints (Figure 2d). To determine whether the trained DC^2^ network relies on efference copy communication during task execution, we ablated the efference copy at test time. This intervention significantly increased tracking error, consistent with the role of impending motor commands in informing sensory forecasts (Figure 2f).

Together, these results demonstrate the behavioral advantage of DC^2^-mediated predictive communication between functionally specialized sensory and motor modules. We next examine whether the computational requirements of this coordination give rise to distributed representations of sensory and motor variables across the network.

### 2.3 DC^2^ results in distributed representation of sensorimotor signals in the network

A central prediction of DC^2^ is that the computational requirements of coordination give rise to distributed representations across functionally specialized modules. In the sensorimotor tracking task, the sensory module uses efference copies to forecast sensory states and should therefore encode information about impending motor actions. Conversely, the motor module should encode information about the evolving sensory state to formulate its control policy. To test these predictions, we decoded sensory and motor variables from the recurrent states of each module in the DC^2^ model and the matched controls introduced in the previous section.

To assess temporal alignment across modules, we decoded the environmental state at three time points: the current state (*t*), the sensory-delayed state (*t −τ*_*s*_), and the motor-delayed state (*t −τ*_*s*_ *−τ*_*sm*_) (Figure 3a). As expected, the sensory-delayed state is decoded with near-perfect accuracy from the sensory module across models with recurrent sensory processing, reflecting its direct access to these observations. In the matched control models, the motor module accurately represents the motor-delayed state, corresponding to the cumulative delay along the sensory-to-motor pathway. In contrast, the current environmental state is decoded with substantially higher accuracy from both modules in the DC^2^ model than in the matched controls. Predictive estimation and communication thus enable interacting modules to maintain approximately time-aligned representations of the evolving environmental state despite sensory and communication delays.

**Figure 3:**
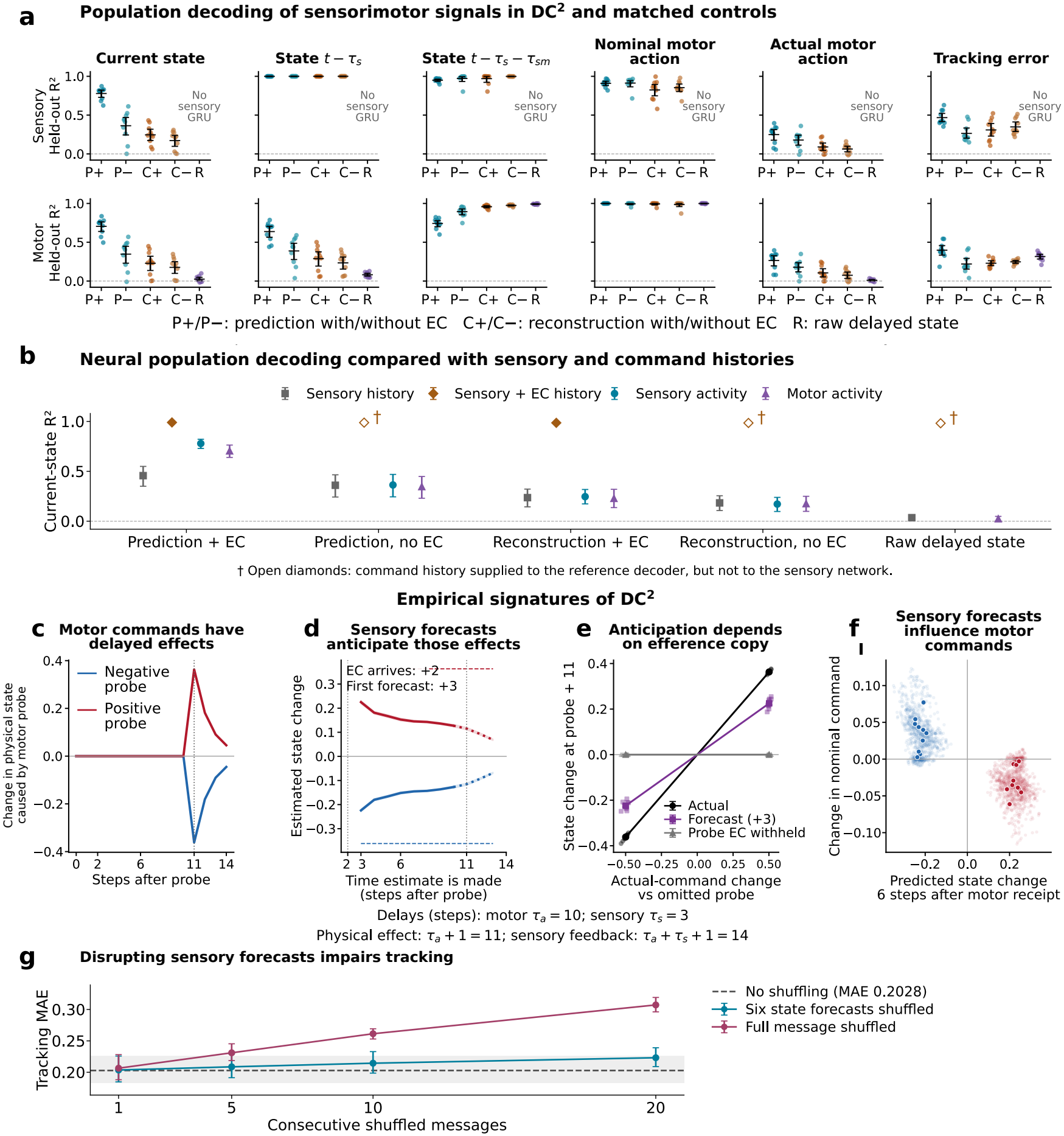
Distributed representations of sensorimotor signals in the DC^2^ network (*Results 2.3, Results 2.4*) **(a)** DC^2^ network shows better decoding of current sensory state and motor commands compared to matched controls despite delays in the system. Held-out population decoding of current and delayed states, nominal and actual commands, and absolute tracking error over ten training seeds. P+/P*−* : prediction with/without efference copy (EC); C+/C *−*: matched reconstruction with/without EC; R: raw delayed state model. *Figure 3a: Methods* **(b)** DC^2^ network shows reasonable current-state decoding from its sensory and motor module activity as compared to a linear decoder trained on a 21-step sensory and efference copy histories. Open diamonds in (*†*) mark EC available to the decoder but absent from the control network. *Figure 3b: Methods* **(c)** Command perturbations change the physical state only after the action delay, at lag *τ*_*a*_ + 1. **(d)** The sensory module predicts these changes before delayed sensory feedback arrives. Solid: future forecasts; dotted: current/past estimates; dashed: actual state difference. **(e)** Removing the perturbation’s efference copy prevents this early prediction, showing that advance warning depends on the motor-command copy. **(f)** Replacing six sensory forecasts while holding the motor context fixed changes the immediate motor command, demonstrating that forecasts influence action selection. Faint points: episode contexts; large points: seed means. **(g)** Tracking error increases with both the duration and extent of forecast disruption. Shuffling the full message impairs tracking more than shuffling only six future-state forecasts. *Figure 3c–g: Methods*

We further examined the distribution of sensorimotor representations by decoding the nominal motor command generated by the motor module, the actual motor action following stochastic perturbations, and the tracking error (Figure 3a). Although the sensory module is trained to forecast sensory states rather than motor commands, its recurrent state encodes information about motor actions. In particular, the actual motor action is more accurately decoded from the sensory module in the DC^2^ model than in the matched controls, consistent with the importance of motor context in forecasting sensory states. Conversely, the motor module acquires a representation of the current environmental state despite being trained to generate control commands rather than explicitly estimate sensory variables. These observations illustrate how distinct computational objectives can give rise to overlapping representations of task-relevant variables.

To assess how effectively the recurrent states integrate information over time, we compared current-state decoding from each module with that of a reference linear decoder given access to a 21-step history of sensory observations and efference copies (Figure 3b). In the DC^2^ model, decoding accuracy from the recurrent states of both modules substantially exceeds that of the decoder based on sensory history alone and approaches that of the decoder with access to both sensory and motor histories. This suggests that the recurrent states retain information from past observations and motor commands that is relevant to estimating the current environmental state.

The emergence of distributed sensorimotor representations illustrates a central principle of DC^2^: functional specialization need not entail representational segregation. Rather, individual modules acquire representations of variables computed elsewhere in the network when these variables are instrumental to their local computations. This provides a possible computational explanation for the widespread representation of motor-related signals in the visual cortex [26]. Although decoding reveals the availability of such information within individual modules, it does not establish its causal role in coordination. We next investigate this through targeted perturbations of the communication channels.

### 2.4 Experimentally testable signatures of DC^2^

The decoding analyses in the preceding section establish that task-relevant information is distributed across sensory and motor modules. We next investigated whether this information is causally instrumental to their respective computations by selectively perturbing the two directions of communication: motor efference copies supporting sensory prediction and sensory forecasts supporting motor control.

DC^2^ predicts that the sensory module can anticipate the consequences of motor actions before the corresponding sensory feedback arrives. To test this prediction, we exploited the stochastic perturbations to motor commands incorporated into the tracking task, using them as probes of predictive sensory computation. Figure 3c illustrates the delayed physical consequences of positive and negative perturbations to the motor command, quantified relative to the state trajectory resulting from the nominal command. Owing to the actuation and sensory delays, information about these perturbation-induced changes becomes available through sensory feedback only after a further delay.

The sensory module begins to anticipate the consequences of the motor perturbation at *t* = *τ*_*ms*_, coinciding with the arrival of the efference copy and preceding the corresponding sensory feedback (Figure 3d). To determine whether this anticipatory response depends on motor context, we replaced the efference copy of the perturbed command with that of the original nominal command. This intervention abolished the early perturbation-related change in the sensory forecast (Figure 3e), demonstrating the causal contribution of efference copy communication to anticipatory sensory estimation.

Having established the role of efference copies in sensory prediction, we next asked whether the resulting forecasts causally influence motor control. We selectively perturbed six components of the sensory forecast while holding the motor context fixed. The resulting motor commands changed in a direction consistent with compensating for the induced deviation in the predicted sensory state (Figure 3f), demonstrating that predictive information directly influences action selection. To assess the behavioral consequences of disrupting predictive communication over extended periods, we compared partial message perturbations, in which six later state-forecast components were replaced, with perturbations of the entire message. Tracking MAE increased with the duration of both interventions, with full-message perturbations producing greater impairments than partial perturbations (Figure 3g). These results establish the importance of predictive sensory communication for sustained closed-loop control.

Together, these interventions identify experimentally testable signatures of DC^2^: anticipatory sensory representations that depend on motor-to-sensory communication, and motor responses that depend on predictive sensory information. Targeted perturbations of these communication pathways, combined with neural recordings during sensorimotor behavior, could therefore provide a means of testing the computational principles of DC^2^ in biological systems.

Having established these computational principles in a two-module sensorimotor system, we next investigate whether they generalize to coordination among multiple functionally specialized modules in a reward-guided navigation task.

### 2.5 DC^2^ coordinates distinct functional modules to support reward-guided navigation

To investigate whether the principles of DC^2^ generalize to coordination among multiple functionally specialized regions, we considered a reward-guided navigation task previously employed in mice [5]. The mice navigate a virtual one-dimensional corridor with a recurring landmark structure A-B-A-B-A and learn to slow down near a specific rewarding location. Upon completing each lap, the mice encounter a blank screen before being transported to the beginning of the next lap. Wheel gain varies randomly across episodes, and reward delivery is probabilistic. Successful performance requires the integration of sensory information with spatial context to anticipate the reward location and regulate movement accordingly. Notably, [5] found widespread representations of position and other task-relevant variables across brain regions, a phenomenon that DC^2^ may help explain.

We modeled four regions implicated in reward-guided navigation (Figure 4a): the visual cortex, motor cortex, hippocampus, and basal ganglia. Each module was assigned a distinct computational objective motivated by its putative functional role in navigation (Figure 4b). The modules interact through a distributed network, with delays imposed on all inter-module communication pathways, as well as on sensing and actuation. Although the computational objectives are biologically motivated, the network connectivity is a modeling choice rather than an empirically constrained reconstruction of neuroanatomy.

**Figure 4:**
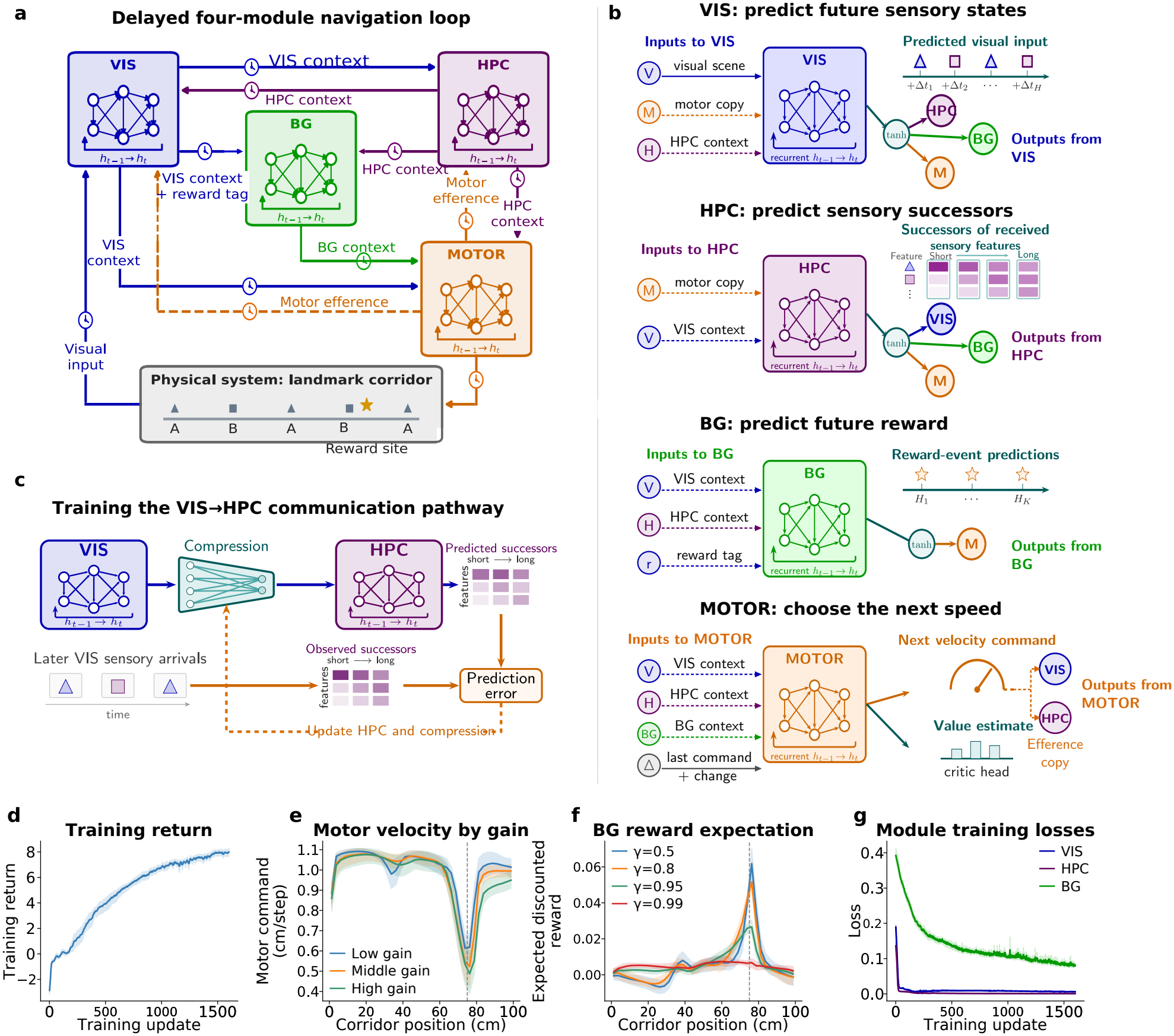
Reward-guided navigation with DC^2^ (*Results 2.5*) **(a)** Delayed four-module navigation loop implemented with vision (VIS), motor (M), hippocampus (HPC), and basal ganglia (BG) modules. The network receives sensory features of a virtual corridor of length 100 cm and controls the wheel speed to slow down in anticipation of the reward at the 75 cm location point (orange star). Individual modules exchange context information through delayed communication channels. Clock icons indicate sensory, inter-module communication, and actuation delays. *Figure 4a: Methods* **(b)** Individual modules, their inputs, their specialized objectives, and their outgoing messages. Visual (VIS) module predicts future sensory states, hippocampus (HPC) module predict multi-timescale sensory successors, basal ganglia (BG) module predicts future rewarding events, and the motor (MOTOR) module chooses the next wheel speed. *Figure 4b: Methods (BG) · Figure 4b: Methods (MOTOR)* **(c)** Training the VIS-to-HPC communication pathway. A learned communication head compresses the VIS recurrent state into a delayed message to HPC. HPC predicts multi-timescale sensory successors, with targets constructed from subsequent sensory arrivals. Prediction error updates the HPC module and the VIS-to-HPC communication head, while gradients stop at the VIS recurrent state. VIS recurrent dynamics remain trained by their own sensory-prediction objective. *Figure 4b: Methods (VIS) · Figure 4b: Methods (HPC)* **(d)** The network learns to increase its return with training (15-update centered moving mean within each seed, with mean calculated across ten seeds). **(e)** The network learns to slow down its speed near the rewarding location across position at low, middle, and high gains. **(f)** The basal ganglia (BG) module learns to ramp up its reward expectations near the rewarding locations for different *γ*. **(g)** VIS, HPC, and BG training losses for their specialized objectives reduces with training. *Figure 4d–g: Methods*

As in the sensorimotor tracking task, the visual module integrates delayed sensory observations with motor efference copies to forecast sensory states. In addition, it receives contextual information from the hippocampal module. Predictive representations from the visual module are communicated to the hippocampal, motor, and basal ganglia modules, with the latter also receiving a reward tag indicating the presence or absence of reward.

Whereas the visual module forecasts sensory states at specific future time points, the hippocampal module learns successor representations that encode discounted summaries of future sensory features across multiple timescales. By integrating predictive context from the visual module with motor efference copies, the hippocampal module can learn the underlying sequential structure of the environment. Its recurrent representations provide context to the visual, motor, and basal ganglia modules.

The basal ganglia module integrates predictive context from the visual and hippocampal modules with reward tags to estimate the occurrence and discounted accumulation of future rewards across multiple timescales. It additionally computes a reward-imminence signal indicating proximity to an upcoming reward. These predictive signals are communicated to the motor module to guide action selection.

The motor module integrates delayed predictive context from the visual, hippocampal, and basal ganglia modules to generate updates to wheel velocity, learning a control policy through reinforcement learning. Efference copies of its impending motor commands are communicated to the visual and hippocampal modules, providing motor context for their respective predictive computations.

To preserve functional specialization while enabling coordination, each module’s recurrent dynamics are optimized according to its own computational objective, whereas inter-module communication is learned according to the objectives of the receiving modules. Each communication pathway implements a learned compression of the sender’s recurrent state, optimized using the downstream receiver’s training loss (Figure 4c). Gradients from this loss do not propagate into the sender’s recurrent network, allowing each receiver to extract task-relevant information without altering the sender’s specialized computation. Thus, although the computational objectives and connectivity of the modules are prescribed, their internal representations and the content of their communication are acquired through learning.

Despite their distinct learning objectives and delayed interactions, the four modules collectively learn to solve the navigation task. Task return increases over training (Figure 4d), and the agent learns to slow down near the rewarding location across different wheel gains (Figure 4e). Concurrently, the basal ganglia module develops anticipatory reward representations that ramp up near the rewarding location (Figure 4f), while prediction losses decrease in the visual, hippocampal, and basal ganglia modules (Figure 4g). Thus, improvement in global behavioral performance is accompanied by the acquisition of specialized predictive computations within individual modules.

Having established that modules with distinct computational objectives can collectively learn reward-guided navigation, we next examine whether their predictive interactions give rise to distributed representations of position and other task-relevant variables, as observed experimentally [5].

### 2.6 Distributed representation of navigation signals in the network with DC^2^

In the reward-guided navigation task, information about the agent’s position provides context for sensory prediction, reward anticipation, and motor control. DC^2^ therefore predicts that spatial representations can emerge across modules despite their distinct computational objectives. We examined this prediction by characterizing spatial tuning across all four modules.

We estimated spatial tuning curves by averaging each unit’s activity within 2.5-cm position bins across complete corridor traversals, using odd-numbered laps to determine preferred positions and even-numbered laps to visualize tuning. Spatially tuned activity emerged not only in the hippocampal module but also in modules specialized for sensory prediction, reward prediction, and motor control (Figure 5a), consistent with the widespread spatial representations observed experimentally [5] (Figure 5b). Despite the widespread distribution of spatial representations, their organization differed across modules. VIS and HPC exhibited prominent tuning around landmarks, whereas BG showed pronounced spatial tuning near the reward site. These differences are consistent with the distinct predictive objectives assigned to the modules, suggesting that distributed representations retain signatures of functional specialization.

**Figure 5:**
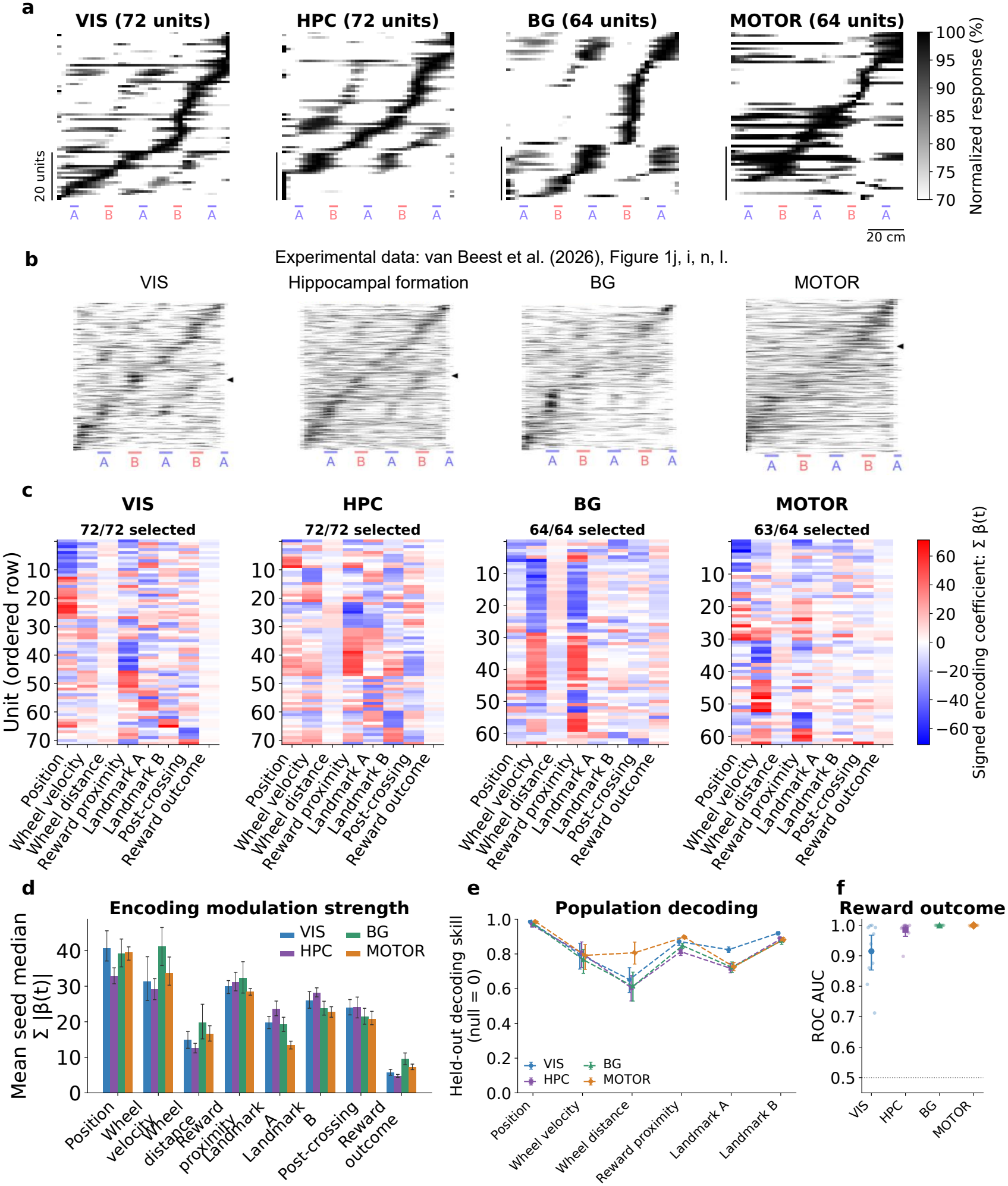
Distributed representation of navigational signals in DC^2^ (*Results 2.6*) **(a)** Reliable spatial tuning appears across VIS, HPC, BG, and MOTOR modules. Rows show normalized single-unit activity across corridor position, ordered by preferred position on odd laps and evaluated on even laps. A and B mark landmarks. **(b)** Published experimental tuning (van Beest et al., 2026, Fig. 1j,i,n,l), preserving ordering and landmarks. *Figure 5a,b: Methods* **(c)** Time-varying linear models jointly predict unit activity from eight navigation-related variables. Signed coefficients, summed across time and averaged across validation folds, reveal heterogeneous tuning to multiple task variables across all four modules. **(d)** Median summed absolute encoding coefficients, averaged across networks, reveal distributed task-variable associations with differing strengths across modules. *Figure 5c,d: Methods* **(e)** Population decoding of six continuous navigation variables shows that all four modules carry task information beyond a time-dependent baseline. **(f)** Reward-outcome decoding reveals information about delivered versus omitted rewards across all four modules (area under the receiver operating characteristic curve, ROC AUC; chance, 0.5). *Figure 5e,f: Methods*

We next investigated the distribution of other navigation-related signals at both the single-unit and population levels using complementary encoding and decoding analyses. To characterize single-unit representations, we fitted time-varying linear encoding models with eight predictors: within-lap position, wheel velocity, cumulative wheel distance, distance to the next reward site, signed distances to landmarks A and B, and indicators of reward-site crossing and reward delivery. All predictors were fitted jointly, and model performance was evaluated on held-out sessions relative to a baseline accounting for elapsed session time. The signed encoding coefficients revealed heterogeneous tuning to multiple navigation-related variables within each module (Figure 5c). To compare encoding profiles across modules, we summarized the magnitude of these coefficients across units and ten independently trained networks (Figure 5d). Although associations with task variables were distributed throughout the network, their relative strengths differed across modules.

At the population level, all four modules supported decoding of the six continuous navigation-related variables in held-out sessions beyond a time-dependent baseline (Figure 5e). Reward outcome was also decodable across the network, as assessed by a classifier distinguishing delivered from omitted rewards using activity during the 0–20 steps following reward-site crossing (Figure 5f), although decoding performance was more variable in the visual module. Thus, representations of spatial, motor, and reward-related variables extended beyond the modules whose prescribed computational objectives were most directly associated with those variables.

These findings extend the representational consequences of DC^2^ beyond two-module sensorimotor coordination to a network with heterogeneous computational objectives and learned, receiver-specific communication pathways. Although task-relevant information is broadly represented across the network, its presence within a module does not establish the computational role it serves. We next investigate whether perturbations of inter-module communication reveal distinct functional contributions underlying these distributed representations.

### 2.7 Differentiating functional contributions through perturbations in the DC^2^ network

Although navigation-related variables are represented across all four modules, the widespread availability of this information need not imply that it is generated or maintained through the same computations. A central question is whether the communication pathways underlying these distributed representations retain signatures of the specialized computations performed by individual modules. To investigate this, we selectively silenced learned messages along each of seven pathways in ten trained networks with fixed parameters and fitted separate population decoders to activity under intact and perturbed conditions (Figure 6a).

**Figure 6:**
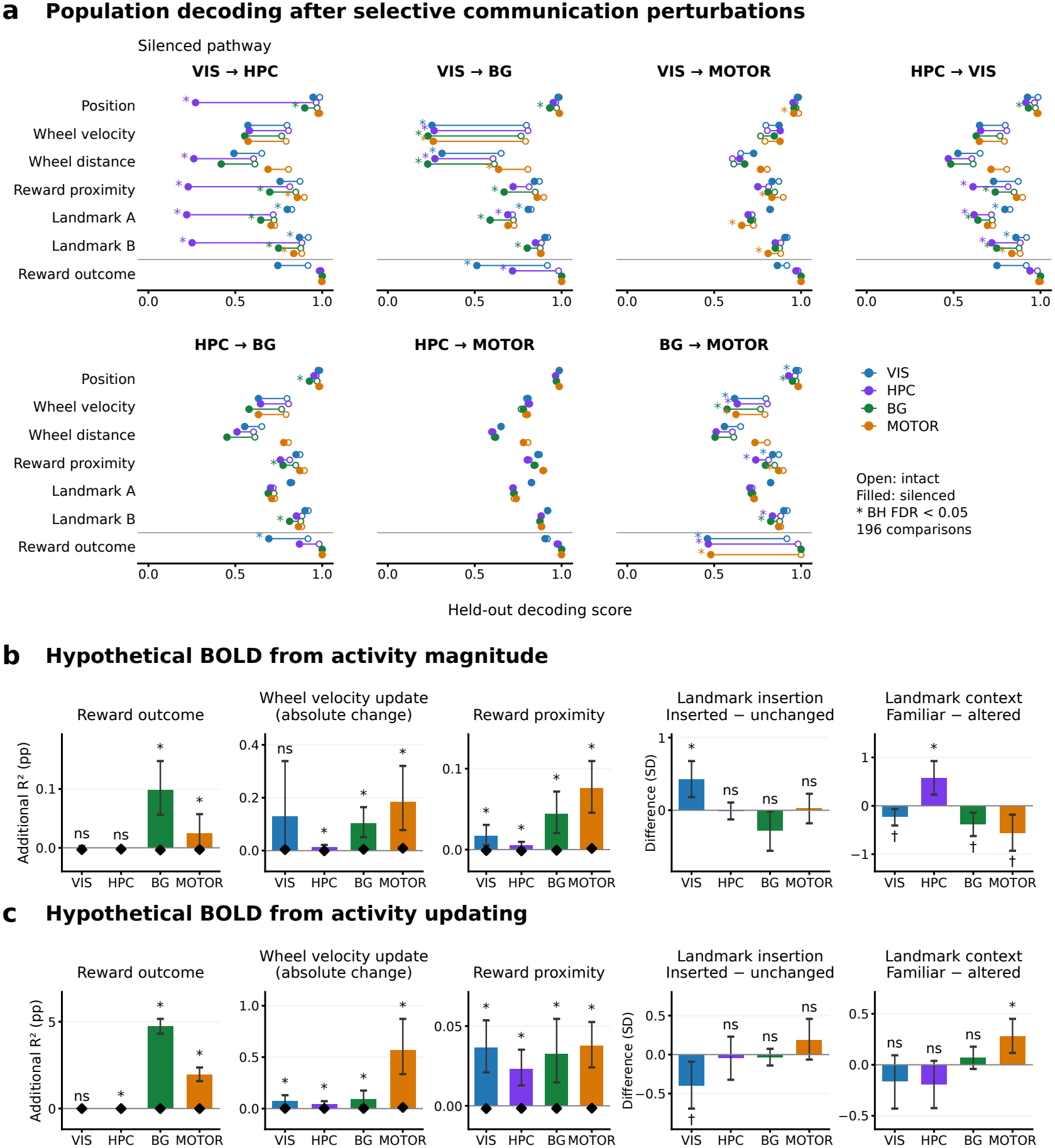
Differentiating functional contributions through perturbations and hypothetical metabolic signals (*Results 2.7, Results 2.8*) **(a)** Population decoding before (open circles) and after (filled circles) silencing learned message content on each indicated pathway. Colors identify decoded modules; lines join ten-seed means. Each condition comprised 300 autonomous sessions per seed, with separate decoder fitting and held-out session evaluation. Continuous-variable scores are skill beyond a time-only baseline; reward outcome is post-crossing ROC AUC (chance, 0.5). Stars mark paired changes at Benjamini–Hochberg FDR-adjusted *p <* 0.05 across all 196 comparisons. *Figure 6a: Methods* **(b**,**c)** Hypothetical BOLD signals constructed from the magnitude of hidden-state activity (b) or its changes between time steps (c), using a hemodynamic response function across 30 independent seeds. The first three subplots ask whether reward delivery, changes in wheel velocity, and proximity to the next reward site help predict each module’s BOLD signal beyond other task variables. Bars show improvements in held-out prediction (100Δ*R*^2^, percentage points); black diamonds show the improvements expected under whole-session residual shuffling. The last two subplots compare responses when an extra B landmark is inserted (inserted minus unchanged) or the same A landmark follows different landmark sequences (familiar minus altered context), in normal-run BOLD standard-deviation units. Context comparisons match movement and subsequent visual input, while retaining effects of earlier events. Asterisks (*\**) indicate prediction gains above the shuffled reference or positive landmark differences; daggers (*†*) indicate negative landmark differences (FDR-adjusted *q <* 0.05). *Figure 6b,c: Methods*

Despite the widespread distribution of task representations, their dependence on individual communication pathways was highly structured. Silencing VIS-to-HPC messages markedly reduced spatial and landmark decoding in HPC, whereas disrupting HPC-to-BG communication selectively impaired the decoding of position, reward proximity, and landmark B in BG. Conversely, disrupting HPC-to-VIS communication affected the representation of reward position and landmarks in VIS. These observations are consistent with the complementary computational roles of visual prediction, sensory successor prediction, and reward anticipation. The consequences of communication perturbations, however, were not confined to the immediate receivers. Silencing VIS-to-BG messages reduced wheel-velocity decoding across all four modules, while disrupting BG-to-MOTOR communication brought reward-outcome decoding close to chance in VIS, HPC, and MOTOR. Such network-wide effects illustrate how perturbing a single communication pathway can propagate through recurrent interactions and the sensorimotor loop. In contrast, silencing HPC-to-MOTOR communication produced no significant changes in the decoding of the measured task variables. Across the full analysis, 61 of 196 comparisons survived 5% FDR correction.

Thus, beneath the apparent overlap in representational content lies a heterogeneous organization of communication dependencies. These dependencies, however, cannot be attributed exclusively to the direct transfer of information along individual pathways, because communication perturbations also alter behavior and subsequent sensory experience. Furthermore, the statistical comparisons assess changes relative to each module’s intact baseline rather than directly establishing differences in pathway dependence between modules.

An important distinction in distributed systems is that dependence on a particular computation within a trained network need not imply that the computation is indispensable for learning the task. To investigate this distinction, we silenced HPC before training, allowing the remaining modules to develop alternative computational strategies. Despite the prominent spatial representations and communication dependencies associated with HPC in the intact network, task performance was only slightly diminished, and population decoding of navigation-related variables remained comparable to that in the intact network (see Appendix, Pre-training hippocampal lesion). Given the relatively simple sequential structure of the navigation task, interactions between VIS and BG may provide sufficient contextual information for reward anticipation without explicit hippocampal successor prediction. Such computational flexibility may be relevant to experimental observations that mice retain some capacity for navigation following extensive cortical and hippocampal lesions [27].

Together, these findings suggest that distributed representations can be supported by structured yet potentially reconfigurable interactions among specialized modules. While communication perturbations provide a window into this underlying organization, they do not uniquely identify the computations performed within individual modules. We next examined whether proxies of metabolic demand could provide complementary signatures of functional specialization.

### 2.8 Hypothetical metabolic signals in DC^2^ reveal functional differentiation despite distributed representations

Blood-oxygen-level-dependent (BOLD) measurements have been instrumental in identifying regional specialization through differences in task-related activity. In contrast, recent large-scale electrophysiological recordings have revealed widespread representations of task variables across brain regions. How can these seemingly contrasting observations of regional specialization and distributed representation be reconciled?

One possible reconciliation is that aggregate activity measurements capture aspects of computational engagement that are not directly reflected in representational content. Although a module may encode multiple task variables, variations in those most relevant to its specialized computation may elicit stronger overall activity or larger updates to its recurrent state. Either of those quantities could contribute to metabolic demand, although neither constitutes a calibrated measure of metabolic cost.

To investigate how functional specialization might manifest in aggregate activity measurements, we constructed hypothetical BOLD signals from two alternative proxies: activity magnitude, defined as the mean squared hidden-state activity within each module (Figure 6b), and hidden-state updating, defined as the mean squared change in activity between consecutive time steps (Figure 6c). Each measure was transformed using an assumed hemodynamic response function, sampled once per second, and combined with temporally correlated noise.

To assess the sensitivity of hypothetical BOLD signals to individual task variables beyond their associations with other behavioral covariates, we compared nested regression models with and without the variable of interest. We examined reward outcome, wheel velocity, absolute changes in wheel velocity, and distance to the next reward site. The improvement in explained variance on independent held-out sessions (Δ*R*^2^) quantified the additional predictive contribution of each variable.

Although reward and motor variables were decodable from both BG and MOTOR, their hypothetical BOLD signals revealed differentiated sensitivity to these variables. Under the hidden-state-updating proxy, reward outcome contributed more strongly to BOLD prediction in BG, whereas absolute changes in wheel velocity contributed more strongly in MOTOR (Figure 6b,c). Paired comparisons between the two modules supported both contrasts, consistent with their respective objectives of reward prediction and motor control. The stronger reward-related response in BG may, however, partly reflect its direct access to the reward tag. The differentiation of task engagement also depended on the choice of metabolic proxy. Reward proximity contributed more strongly to BOLD prediction in MOTOR than in VIS and HPC under the activity-magnitude proxy, whereas no significant between-module differences were detected under the hidden-state-updating proxy.

To investigate whether aggregate activity measurements reveal signatures of the specialized computations in VIS and HPC, we introduced violations of the familiar landmark structure. Inserting an additional familiar landmark at an unexpected location significantly increased the hypothetical BOLD response in VIS under the activity-magnitude proxy (Figure 6b). This response is consistent with sensitivity to altered sensory input, although the intervention does not isolate sensory surprise from changes in sensory experience and subsequent behavior.

Given the hippocampal module’s objective of learning sequential structure, we next examined whether its aggregate activity was particularly sensitive to the sensory history preceding a landmark. We compared responses around the same landmark following familiar and altered landmark sequences, while matching movement and current visual input. Under the activity-magnitude proxy, the familiar-minus-altered BOLD difference was significantly larger in HPC than in VIS and MOTOR (Figure 6b), consistent with its specialized predictive objective.

Together, these contrasts show that differentiated functional signatures can emerge in hypothetical metabolic signals even when the underlying neural populations exhibit broadly distributed representations of task variables. The differences across modules were not always consistent between the two metabolic proxies, highlighting the importance of the observation model in interpreting these signals. These findings suggest that aggregate activity measurements may complement analyses of representational content when characterizing module-specific task engagement, without uniquely identifying the underlying specialized computations.

## 3 Discussion

The present study suggests that the widespread representation of behavioral variables across the brain may arise from the computational requirements of coordination among functionally specialized regions. Through predictive communication, distributed neural systems can maintain temporally aligned representations of task variables despite communication delays, while retaining distinct local computational objectives. DC^2^ thus provides a mechanistic account of how distributed representations can emerge within a functionally specialized neural architecture.

A key architectural principle of DC^2^ is that the information communicated between modules is shaped by the computational objectives of the receiving modules. Rather than reconstructing the complete state of the environment, individual regions extract predictive information relevant to their specialized computations. Consequently, the distribution of task representations across the network is shaped by the dependencies among task variables and the information required by individual regions to perform their specialized computations. The widespread representation of a task variable, therefore, need not imply that all regions perform the same computation on that variable.

The sensorimotor model provides a concrete illustration of how predictive coordination may operate in biological circuits. Motor efference copies, traditionally studied in the context of interactions between perception and action [10, 26, 28–30], assume a specific computational role within DC^2^: providing motor context for anticipating the sensory consequences of behavior. In turn, predictive sensory messages inform motor control. This reciprocal computational dependence provides a mechanistic explanation for the intermingling of sensory and motor representations across functionally specialized regions.

The navigation model extends this principle of reciprocal contextual dependence to a more heterogeneous architecture, in which modules with distinct predictive and control objectives coordinate through learned communication pathways. Here, coordination requires not only anticipating the sensory consequences of actions but also integrating sequential environmental structure, reward expectations, and motor context. Importantly, the information exchanged between modules is acquired through learning rather than explicitly prescribed, allowing diverse specialized computations to be integrated in pursuit of a common behavioral goal.

Although the present models demonstrate coordination within individual tasks, biological systems must continually adapt to changing behavioral demands. Extending DC^2^ to continual and multitask learning raises the possibility that behavioral flexibility arises through task-dependent reorganization of predictive communication while drawing upon existing specialized computations [31]. This perspective may also help reconcile experimental observations of stable neural representations and representational drift [32–36]. Persistent computational objectives may constrain certain aspects of neural representations, whereas changing contextual demands and ongoing learning may drive adaptations in others. As local representations evolve, interacting regions may adapt their communication pathways to preserve effective coordination. Representational stability and drift may thus reflect complementary aspects of the continual co-adaptation of functionally specialized neural systems.

The distinction between representational content and computational function also has implications for interpreting neural measurements across spatial and temporal scales. Just as the evolution of neural representations need not imply changes in the underlying computational objectives, the widespread representation of a task variable need not imply equivalent computational engagement across regions. The coexistence of distributed representations and differentiated aggregate activity in the navigation model suggests a possible reconciliation between large-scale electrophysiological observations and functional localization inferred from fMRI. We hypothesize that metabolic measurements may partly reflect the demands associated with generating and updating representations, rather than simply the availability of information about task variables [37–40]. This perspective is consistent with recent observations that information distributed across brain regions may be formatted differently according to their computational roles [41]. However, the relationship between neural computations, metabolic demand, and BOLD activity remains complex, and establishing this interpretation will require a more detailed understanding of neurovascular coupling [42].

Several theoretical frameworks and empirical findings support the hypothesis that prediction is a fundamental computation in the brain [43–46]. Predictive coding proposes that internal representations are iteratively refined through the hierarchical exchange of top-down predictions and bottom-up prediction errors [47], while active predictive coding extends this principle to predicting the sensory consequences of actions [48]. Predictive routing, in turn, emphasizes the selective suppression of predictable information and the transmission of behaviorally relevant signals through recurrent interactions [49]. While these frameworks offer complementary accounts of the mechanisms underlying predictive processing in neural circuits, DC^2^ provides an integrative architectural perspective on how predictive computations performed by functionally specialized regions can be harnessed for brain-wide coordination in the presence of communication delays. From this perspective, the diverse predictive computations observed across brain regions may serve not only their respective local computational objectives but also a broader role in coordinating distributed neural processes.

Evidence for the constituent predictive computations of such a distributed architecture comes from studies of functionally diverse brain regions. The hippocampus, for instance, has been proposed to function as a predictive map encoding expected future state occupancies, a perspective that informed the construction of the hippocampal module in our navigation network [50]. Related work implicates hippocampal circuitry in representing upcoming states, with interactions between CA3 and CA1 potentially supporting the comparison of predictions with sensory inputs [51, 52].

Predictive representations are similarly prevalent in neural systems supporting perception, action, and decision-making. Visual and auditory cortices exhibit anticipatory representations of upcoming sensory events [53–55], while posterior parietal neurons predictively update spatial representations before eye movements [56]. Internal dynamical models that anticipate the sensory consequences of actions have been proposed to underlie sensorimotor integration and cerebellar function [57–60], and preparatory activity in the motor cortex reflects upcoming movements [61–63]. Beyond sensorimotor processing, orbitofrontal populations encode inferred future outcomes [64], while prospective representations in the prefrontal cortex during working memory and decision-making [65–67] are consistent with theoretical accounts of planning as inference over future states [68, 69].

The coordination of these diverse predictive computations may be supported by the extensive recurrent connectivity within and between brain regions. In particular, the highly recurrent circuitry of cortical layers 2/3 may provide a substrate for learning predictive representations that support inter-regional coordination [70, 71]. A possible physiological signature of such coordination is the precise temporal organization of neural activity across cortical regions. Recent studies have reported co-occurring 80–90 Hz cortical ripples associated with widespread spike synchrony at millisecond precision during working memory tasks [72–75], as well as coordinated activity in the human motor cortex during sleep [76, 77]. Whether such physiological synchrony is related to the temporal alignment of distributed predictive representations proposed by DC^2^ remains an open question.

Identifying empirical signatures of DC^2^-mediated coordination will require carefully designed perturbation experiments informed by neuroanatomical connectivity and physiological communication delays. During continuous behavior, recurrent interactions and the resulting distributed representations obscure the causal contributions of individual brain regions. Behavioral discontinuities, whether occurring naturally or induced experimentally, may provide a window into these interactions by allowing us to distinguish where a signal is generated through specialized local computations from where it is used in the service of other computational objectives.

We exploited experimentally induced discontinuities in our sensorimotor model by perturbing nominal motor commands and tracing their consequences across modules. Naturally occurring behavioral transitions may provide analogous experimental opportunities, as illustrated by a recent study that leveraged speech onset to infer a causal role for Wernicke’s area in generative speech production [78]. By tracing the emergence and propagation of predictive representations following behavioral discontinuities, such experiments could reveal both the computational origins of task-relevant signals and the mechanisms through which they become temporally aligned across regions. Predictive receptive-field remapping in the parietal cortex before saccadic eye movements [79] provides another promising setting for investigating these principles. Such anticipatory shifts may reflect the computational requirements of maintaining temporally aligned spatial representations across interacting sensory and motor regions.

Complementing these perturbation-based approaches, data-driven analyses of population activity during continuous behavior could help characterize how predictive representations are communicated across regions. Recent approaches to identifying inter-regional communication subspaces provide a means of investigating the structure and content of these interactions [80–86]. Within the DC^2^ framework, these communication subspaces could be interrogated to determine whether the temporal content of transmitted representations is shaped by communication delays and the computational objectives of receiving regions. Functional signatures derived from metabolic measurements may provide additional constraints on the nature of these objectives.

Together, these considerations motivate a multimodal approach to understanding brain-wide coordination, guided by the computational principles of DC^2^. Neuroanatomical connectivity constrains the pathways through which regions interact, metabolic signatures may inform hypotheses about their functional specialization, and temporally precise neural recordings combined with targeted perturbations can reveal the content, timing, and causal relevance of inter-regional communication. Integrating these complementary sources of evidence could help identify the specialized computations performed within individual brain regions and elucidate how their predictive interactions give rise to globally coordinated behavior.

DC^2^ thus offers a conceptual framework in which functional specialization and distributed representations are not competing descriptions of brain organization. Rather, the widespread representation of behavioral variables may emerge from the computational requirements of predictive coordination among specialized neural systems operating under time delays.

## 4 Methods

### 4.1 Figure 2 — Sensorimotor coordination task with DC^2^

We implemented DC^2^ in a sensorimotor system with two recurrent modules connected by delayed, bidirectional communication. The sensory module (A) combined delayed observations of the physical state and reference trajectory with an efference copy of the issued motor command to predict future sensory inputs. These predictions were transmitted to the motor module (B), which used them to generate one motor command per simulation step. The motor module had no direct access to the physical state or reference trajectory; it relied on the communicated sensory predictions and its own recurrent state.

**Figure 2c: Methods: Sensorimotor coordination task with DC**^2^ **: Task and environment dynamics** — *The agent must follow a moving target despite delays in sensing and acting. Results 2.2 · Appendix*

#### What is the task?

We simulated a one-dimensional tracking task in which an agent controlled a physical state *x*_*t*_ to follow a continuously changing reference trajectory 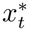 over 128 simulation steps. At each step, the motor system generated a command to move the physical state toward the target. Successful performance required minimizing the deviation between the actual and target states, 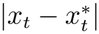, while avoiding unnecessarily large or abrupt motor commands. The physical state was initialized randomly as *x*_0_ *∼ U* (*−*1, 1). Importantly, the agent could not observe the current physical state directly, and its motor commands affected the environment only after a delay. Thus, accurate tracking required anticipating both the future target and the delayed consequences of motor actions.

#### Generating trajectories

To create smoothly varying but nontrivial targets, each episode used a new reference trajectory generated by adding three sinusoidal components with different periods, amplitudes, and starting phases:

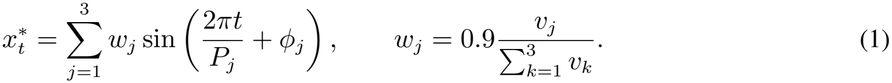

The relative amplitudes *v*_*j*_*∼ U* (0.5, 1.5) and phases *ϕ*_*j*_ *∼ U* (0, 2*π*) were sampled independently for each episode. We independently sampled the three periods from *P*_1_ *∼ U* (40, 65), *P*_2_ *∼ U* (65, 100), and *P*_3_ *∼ U* (100, 150) simulation steps, introducing fast, intermediate, and slow variations in the target. The normalized amplitudes ensured that |*x*_*t*_^∗^| ≤ 0.9. Combining these components produced a single target trajectory whose shape differed across episodes (Figure 7). The agent was not given the underlying sinusoidal parameters and had to infer the evolving target from its sensory observations.

**Figure 7:**
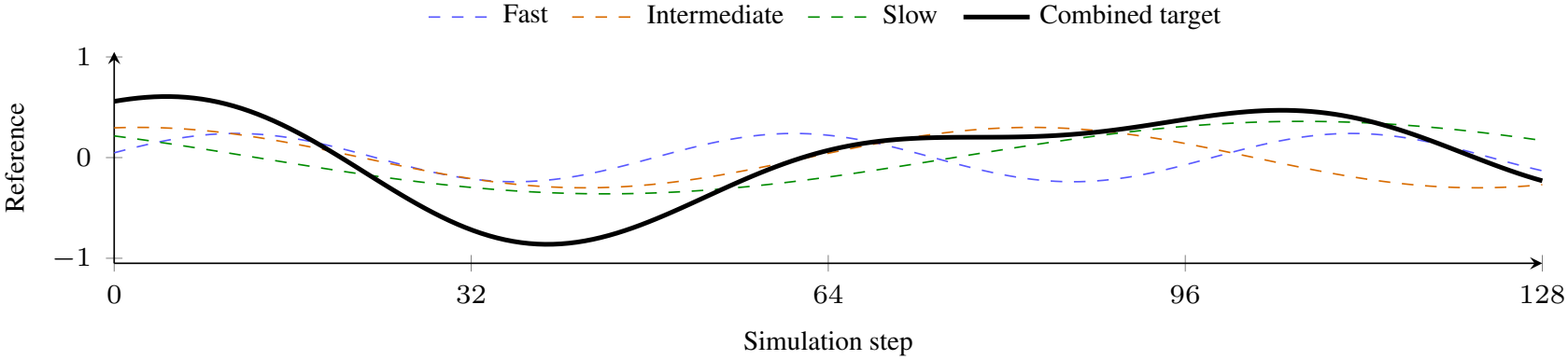
Generation of the reference trajectory. An illustrative episode showing three sinusoidal components with different periods and phases (dashed lines). Their sum (solid black line) defines the one-dimensional target 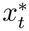 that the agent must track. Parameters are resampled independently for each episode.

#### Unreliable motor commands

To introduce unpredictable disturbances, the motor command generated by the policy was occasionally modified before being applied to the environment. We distinguished the nominal command *y*_*t*_ *∈* [*−* 1, 1], selected by the motor system, from the actual issued command *u*_*t*_. During the first 20 simulation steps, commands were executed without perturbation. Thereafter, each step had an independent 25% probability of perturbation. On a perturbed step, the issued command was a mixture of the nominal command and a randomly chosen positive or negative command:

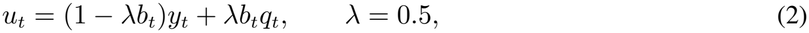

*u*_*t*_ = (1 *− λb*_*t*_)*y*_*t*_ + *λb*_*t*_*q*_*t*_, *λ* = 0.5, (2) where *b*_*t*_ = 0 for *t <* 20 and *b*_*t*_ *∼* Bernoulli(0.25) otherwise, while *q*_*t*_ *∈* {*−* 1, +1} was sampled with equal probability. Consequently, *u*_*t*_ = *y*_*t*_ on unperturbed steps and *u*_*t*_ = 0.5*y*_*t*_ *±* 0.5 on perturbed steps. This construction kept the issued command within [*−*1, 1] without clipping. Importantly, the perturbation was applied after the policy selected its command, so the motor system could not anticipate the current perturbation when choosing *y*_*t*_. However, the actual issued command was subsequently available to the sensory system through a delayed efference copy.

#### Physical control dynamics

The environment evolved according to a simple dynamical system in which the next physical state depended on the current state and a previously issued motor command:

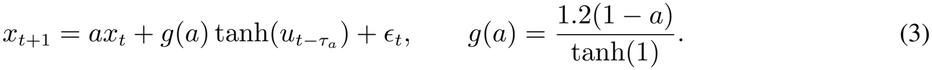

Here, *a* = 0.5 controlled how much of the previous physical state persisted, tanh(*·*) bounded the influence of the motor command, and *ϵ*_*t*_ *∼ N* (0, 0.025^2^) represented independent environmental noise. The gain *g*(*a*) normalized the maximum noise-free steady-state magnitude to 1.2 under a constant maximal command. The actuation delay was *τ*_*a*_ = 10 simulation steps, meaning that a command issued at time *t* first influenced the physical state at *t* + 11. The environment therefore continued evolving under previously issued commands even as the motor system generated new ones.

#### Delayed access to state and motor information

In addition to delayed actuation, the agent experienced delays in sensing the environment and communicating between modules. The sensory module received the physical state and target trajectory with a sensing delay of *τ*_*s*_ = 3 steps, so its observation at time *t* was 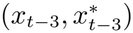. It also received an efference copy of the actual issued motor command *u*_*t−*2_, transmitted from the motor module with a two-step delay (*τ*_*ms*_ = 2). The sensory module used these inputs to predict upcoming sensory states and communicated its predictions back to the motor module with another two-step delay (*τ*_*sm*_ = 2).

Consequently, information about a physical event reached the motor module through the ordinary sensory-feedback pathway only after *τ*_*s*_ + *τ*_*sm*_ = 5 steps. In contrast, information about an issued motor command could reach the sensory module after two steps, before the command produced its physical consequence. This asymmetry provided an opportunity for DC^2^ : the sensory module could use the efference copy to anticipate the consequences of motor actions and inform the motor module before delayed sensory feedback became available. Neither module received privileged measurements of the current physical state. At the beginning of an episode, unavailable delayed state and target observations were initialized by repeating their initial values, while unavailable past motor commands and communication messages were initialized to zero.

**Figure 2b: Methods: Sensorimotor coordination task with DC**^2^ **: Sensory module: predictive objective and communication** — *The sensory module uses delayed observations and motor-command copies to predict future sensory inputs. Results 2.2 · Appendix*

1. *Functional objective*. The sensory module predicted how its incoming sensory observations would evolve over the horizon *H*. By combining sensory history with an efference copy of issued motor commands, it could learn to anticipate changes in the physical state and reference trajectory. The sensory objective was prediction accuracy.
2. *Inputs*. At time *t*, the sensory module received three scalar inputs: the delayed physical state 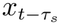, the delayed reference trajectory 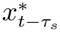, and an efference copy of the actual issued command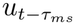. The sensing delay was *τ*_*s*_ = 3 steps and the motor-to-sensory delay was *τ*_*ms*_ = 2 steps. The command copy included any task-imposed perturbation. The module had no direct access to the current physical state or target.
3. *Recurrent architecture*. A gated recurrent unit (GRU) with 64 hidden units integrated the three inputs with its previous hidden state. The recurrent update was

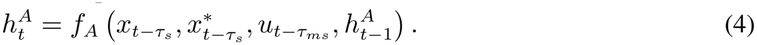
4. *Outputs*. The sensory module predicted both the physical state and reference trajectory over a future horizon *H*:

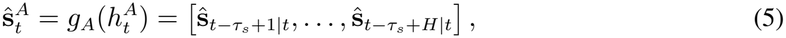

where

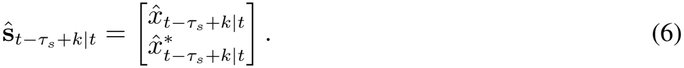

The prediction horizon was fixed at *H* = 11 future sensory observations. The sensory prediction head mapped the 64-dimensional recurrent state to a 2*H* = 22 dimensional output. This complete prediction vector was communicated to the motor module after delay *τ*_*sm*_ without an additional compression bottleneck.
5. *Training procedure*. The sensory module was trained to minimize the discrepancy between its predictions and subsequently experienced sensory observations. Let 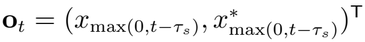 denote the observed sensory pair, and let **ô**_*t*+*k*|*t*_ denote the *k*th predicted pair in 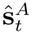. The implemented loss was

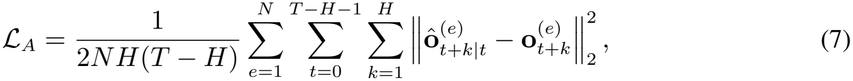

where *N* = 48 episodes, *T* = 128 steps, and *H* = 11. Prediction targets were obtained retrospectively from the sensory stream; no privileged future simulator states were supplied to the sensory module.

The prediction loss trained the sensory GRU and its linear output head.

**Figure 2b: Methods: Sensorimotor coordination task with DC**^2^ **: Motor module: action generation and reinforcement learning** — *The motor module turns delayed sensory messages into actions and learns from tracking feedback. Results 2.2 · Appendix*

1. *Functional objective*. The motor module learned to issue commands that made the physical state follow the reference trajectory despite sensory and actuation delays. Its objective balanced accurate tracking against penalties for large commands and abrupt changes in the actual issued command. It learned this control policy from reinforcement feedback, using sensory forecasts to inform its actions.
2. *Inputs*. At time *t*, the motor module received the sensory prediction vector 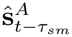 after the communication delay *τ*_*sm*_ = 2 steps. This 22-dimensional message contained predictions of physical state and reference trajectory at 11 sensory horizons. The module did not directly observe the current physical state or target. Delayed reinforcement feedback entered the learning procedure separately from the recurrent input.
3. *Recurrent architecture*. A GRU with 64 hidden units integrated the delayed sensory message with its previous hidden state:

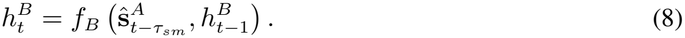

Separate linear actor and critic heads read out the recurrent state.
4. *Outputs*. The actor parameterized a Gaussian distribution,

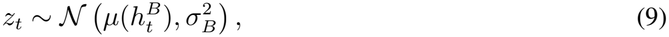

from which a bounded nominal motor command was generated:

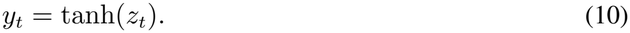

The task then transformed *y*_*t*_ into the actual issued command *u*_*t*_ using the bounded perturbation described above. The actual command *u*_*t*_ was transmitted to the sensory module as an efference copy after delay *τ*_*ms*_ = 2. PPO likelihoods were evaluated for the sampled nominal action, while rewards reflected the resulting perturbed command. The critic produced a scalar value estimate used during PPO training.
5. *Training procedure*. The motor parameters were optimized using recurrent proximal policy optimization (PPO) [87]. Each update used four PPO epochs over 32-step recurrent sequences, with 24 sequences per minibatch. Sequences began from stored rollout hidden states, and gradients were computed within each sequence. Sensory messages were detached so motor updates did not train the sensory module. Additional optimization and validation settings are listed in Table 1. The motor module was trained using reinforcement feedback derived from delayed sensory observations. At time *t*, the sensory stream contained the physical state and target observed *τ*_*s*_ steps earlier. The tracking reward was calculated as

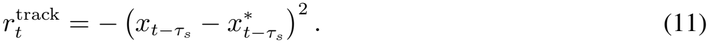 This feedback reached the motor learning procedure after an additional delay *τ*_*sm*_. Thus, the tracking reward available at time *t* was

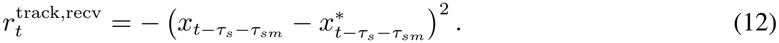 The motor module additionally received instantaneous local penalties for control magnitude and changes in the issued motor command:

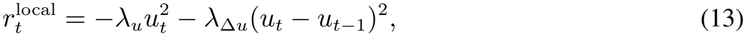

where *λ*_*u*_ = 0.03 and *λ*_Δ*u*_ = 0.015, with *u*_*−*1_ = 0. The delayed tracking term was zero until the first valid feedback arrived at *t* = *τ*_*s*_ + *τ*_*sm*_ = 5; local penalties applied from the first step. The total motor reinforcement signal was

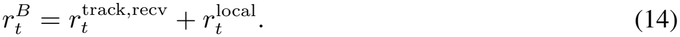 The true current physical state and reference trajectory were not used directly in the motor learning objective. Tracking feedback was derived from experienced sensory observations and delivered through an independent delayed pathway, while control costs were computed locally and instantaneously.

**Figure 2: Methods: Sensorimotor coordination task with DC**^2^ **: Delayed sensorimotor loop training procedure** — *The two modules learn their own objectives while interacting through delayed messages. Results 2.2 · Appendix*

Sensory and motor modules were trained concurrently with separate objectives and optimizers. Tables 1 and 2 collect the settings and model differences.

The primary performance measure was the mean absolute error between the true physical state and the reference trajectory:

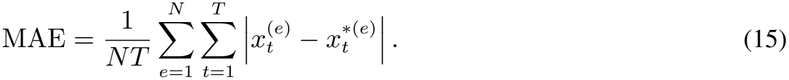

The true physical state was used for environment evolution, evaluation, and checkpoint selection, but not for constructing the motor reinforcement signal.

**Figure 2d,e,f: Methods: Sensorimotor coordination task with DC**^2^ **: Comparison with theoretical controls** — *Tracking performance is compared across prediction, reconstruction, command-copy availability, reference controllers, and test-time efference copy ablation. Results 2.2 · Appendix*

We evaluated seven conditions: the predictive DC^2^ reference, three matched neural controls, a raw delayed-state neural baseline, and two fixed controllers. The first four conditions formed a prediction-versus-reconstruction by EC-present-versus-absent factorial design. Their architectures, parameter counts, message widths, and seeded initial weights were matched. Table 2 lists the factors that differed across the matched conditions.

1. *DC*^2^ *with efference copy* The sensory module received delayed physical-state and reference-target observations together with the delayed actual motor command. It predicted eleven future received state–target pairs and sent all 22 output components to the motor module. This condition combined predictive supervision with access to command history.
2. *Matched DC*^2^ *without efference copy*. This control retained the predictive objective and the same recurrent architectures and 22-dimensional message, but zeroed the sensory module’s command-copy input during training and evaluation. Its comparison with the predictive reference isolated EC availability within the predictive architecture.
3. *Matched reconstruction with efference copy*. This control retained EC and the same architecture but replaced the eleven future observation targets with eleven copies of the currently received delayed state–target pair. Its comparison with the predictive reference tested predictive versus reconstruction supervision with EC available.
4. *Matched reconstruction without efference copy*. This control combined reconstruction supervision with a zeroed command-copy input. It allowed the supervision objectives to be compared without EC and the effect of EC to be tested within the reconstruction objective. Both reconstruction conditions used observations available to the sensory module, not privileged current simulator states. Repeated targets matched output width but not effective information content or representational rank.
5. *Raw delayed-state communication*. This baseline sent the received physical-state and reference-target observations directly to MOTOR, without a sensory GRU, learned message head, or EC input. Its two-dimensional message was

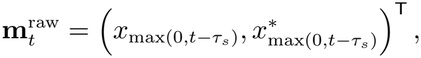

and reached MOTOR after an additional delay *τ*_*sm*_. MOTOR therefore received observations delayed by *τ*_*s*_ + *τ*_*sm*_, beyond initial padding. It retained the 64-unit motor GRU, actor, critic, and recurrent PPO procedure, but had no sensory prediction or reconstruction loss. This baseline tested tracking from raw sensory history and was not architecture-matched to the four factorial conditions.
6. *Hand-built inverse-dynamics reference*. This fixed controller was given four privileges unavailable jointly to the learned models: the true current physical state *x*_*t*_ without sensing delay, the history of actual issued commands *u*_*j*_ for *j < t* including realized past probes, the exact plant dynamics and action delay, and the future reference trajectory. It had no learned parameters. For the implemented plant

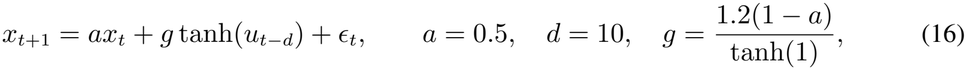

it first propagated the current state through the already-issued commands in the actuator queue:

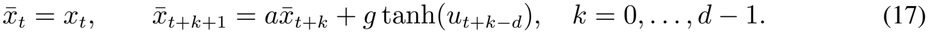

The bounded nominal command was then

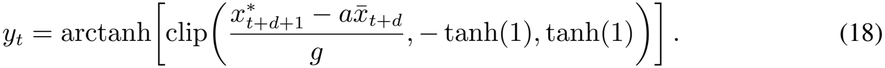

A command issued at *t* first changes physical state at *t* + *d* + 1 = *t* + 11, which determines the target-preview time. For command times whose effects fall beyond the scored episode, preview was held at the final target value; those commands cannot change the evaluated trajectory. The environment subsequently applied the same random bounded command probe and process noise as in neural-model evaluation.
7. *Zero-command reference*. This fixed controller supplied the nominal command *y*_*t*_ = 0 at every step, without using observations, target information, or command history. This reference identified performance without an active tracking.

All learned conditions used the same physical dynamics, sensing and actuation delays, sensory-to-motor communication delay, delayed tracking feedback, and motor-local costs.

#### Performance criterion

The primary performance criterion was mean absolute error (MAE) between the true scalar physical state and target, averaged over every scored transition and test episode:

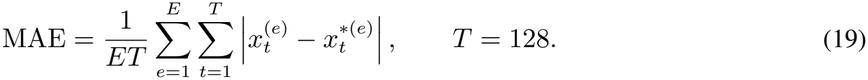

Lower MAE indicated better tracking. The true simulator state was used only for this evaluation criterion and checkpoint selection in the neural conditions.

#### Held-out evaluation and paired trajectories

We tested all ten independently trained models in each learned condition, using the version of each model that performed best on the validation episodes. Testing used new episodes, with the same starting state, target trajectory, random disturbances, and scheduled command probes for every condition. This allowed us to compare how the controllers responded to the same tracking challenges. Each learned controller used its mean policy output rather than sampling an action, while the task still applied command probes and process noise.

#### Test-time efference copy ablation

This intervention was performed only on the main DC^2^ model trained with efference copy. For each of its ten training seeds, we evaluated the same validation-selected checkpoint twice: once with the normal delayed actual-command input *u*_*t−*2_ to the sensory GRU, and once with that scalar input replaced by zero at every evaluation step.

Each intact–ablated pair used 1,536 fresh episodes per training seed with matched initial states, reference trajectories, process noise, and command-probe schedules. We measured the change in tracking MAE within each seed and compared the ten paired seed-level scores. Figure 2f — Sensorimotor coordination task with DC^2^ therefore measures the trained main model’s reliance on EC at test time.

The single acute-ablation comparison used a two-sided paired *t*-test across ten seed-level MAE differences (9 degrees of freedom), yielding *p* = 1.88 *×* 10^*−*6^. Mean MAE increased from 0.2240 with EC intact to 0.2534 with EC zeroed.

**Figure 3a: Methods: Sensorimotor coordination task with DC**^2^ **: Population decoding analysis** — *This analysis measures how accurately task variables can be read out from sensory and motor activity. Results 2.3*

#### Decoding task variables

We asked how accurately a task variable could be estimated by reading the activity of an entire module. A linear readout predicted one task variable from the combined activity of all 64 hidden units in a sensory or motor population.

The figure displays separate decoders for six targets: current physical state, sensory delayed state *x*_*t−*3_, motor delayed state *x*_*t−*5_, nominal motor command, actual issued command after perturbation, and absolute tracking error. Activity was recorded after the module processed its inputs at time *t*. Current-state labels referred to that same time, before the next physical transition.

Each decoder formed a weighted sum of the 64 unit activities, plus an intercept. The weights were fitted by ridge regression. A variable could therefore be decoded from a distributed pattern across units even if no single unit provided an accurate estimate on its own.

#### Independent samples and held-out testing

We analyzed ten independently trained seeds for each of the four matched prediction-by-EC conditions and the raw delayed-state reference. Each model was trained for 2,200 updates, and its checkpoint was selected by the lowest validation tracking error. Each model was evaluated on 1,536 fresh, independent episodes of 128 steps. We sampled one time point uniformly from steps 40–107 in each episode, giving one activity sample per episode. Within each training seed, conditions used matching environment seeds, sampled times, and cross-validation folds.

Decoders used three episode-held-out folds and ridge penalties from {0.01, 0.1, 1, 10, 100, 1000} . A validation split within each training fold selected a penalty separately for each decoded variable and population, minimizing mean squared prediction error. Scaling and penalty selection used training data only; the decoder was then refitted on the full training fold and tested on the held-out episodes. We pooled these test predictions to calculate *R*^2^, measuring the fraction of target variation explained.

#### Reading and interpreting the results

Each dot represents one of the ten independently trained seeds. Black marks show the mean across seeds and a 95% percentile bootstrap confidence interval, calculated by resampling the ten seeds with replacement 20,000 times. Successful decoding shows that information is accessible to a linear readout of population activity.

**Figure 3b: Methods: Sensorimotor coordination task with DC**^2^ **: Input-history decoding baselines** — *This comparison asks how well current state can be read out from network activity versus a recent window of inputs. Results 2.3*

#### History construction

At the same sampled time *t* used for population decoding, the sensory-only decoder received the 21 most recent sensory observation pairs, 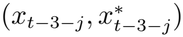 for *j* = 0, … , 20, giving 42 features. The sensory-plus-EC decoder additionally received the 21 corresponding actual-command copies *u*_*t−*2*−j*_, giving 63 features. Neural decoders used the current 64-dimensional sensory or motor hidden state.

#### Decoder protocol and uncertainty

We reused the same 1,536 evaluation episodes per model, sampled times, three held-out episode folds, training-only standardization, and inner validation over the six ridge penalties described for Figure 3a. Each input set had its own validation-selected penalty. Scores were pooled out-of-fold *R*^2^ for current physical state, calculated separately for each of ten trained seeds per condition. Points show seed means and bars show pointwise 95% percentile bootstrap intervals from 20,000 seed resamples.

#### Information matching and interpretation

The main comparison asks whether a quantity is easier to read out from a network’s hidden activity or from its recent inputs. For sensory networks without EC, the appropriate baseline is sensory history alone; for sensory networks with EC, it is sensory plus EC history. These baselines use a fixed window of recent inputs, while recurrent activity may also retain older inputs. EC histories include the actual commands—even in the no-EC and raw conditions, where the networks cannot access them. These decoders therefore have an extra source of information and are marked with open diamonds and a dagger. Motor activity is included for context, but its inputs are delayed messages, so the sensory histories are not matched baselines for the motor network. Better decoding from hidden activity means that the target is easier to extract with the linear decoder used here.

**Figure 3c–g: Methods: Sensorimotor coordination task with DC**^2^ **: Empirical signatures of DC**^2^ — *These tests ask whether sensory forecasts anticipate action consequences, influence motor commands, and support tracking. Results 2.4 · Appendix*

These panels follow the path from a changed motor command to a prediction and then to a new action. The central question is whether a copy of the command gives the sensory module advance notice of what will happen, allowing the motor module to respond before sensory feedback arrives. We used brief command changes already scheduled by the task, called “probes”, selecting the first probe between steps 40 and 99 in each episode. All times below are measured from that change. The command copy reaches the sensory module at step 2, the command first affects the physical state at step 11, and sensory feedback about that effect arrives at step 14. The panels use this separation in time to test each part of the proposed mechanism.

#### Figure 3c — Distributed representations of sensorimotor signals in the DC^2^ network: When does a change in the motor command affect the physical state?

We first established what the sensory module would need to predict. We ran two versions of the same episode: one with the selected command change and one without it. In the second version, the controller’s original command was left in place. Both versions used the same starting state, target trajectory, random noise, and other scheduled probes. The plot shows the difference between their physical states at each time: state with the probe minus state without it. A value of zero means that the command change has not yet made a physical difference. The curves stayed at zero for ten steps and first separated at step 11, reflecting the delay between issuing a command and its effect on the system. Positive and negative command changes produced opposite effects and are shown separately. This gives the next panel a concrete event to predict: the state difference at step 11. The controller remained active in both runs, so later differences also include its responses to the initial disturbance.

#### Figure 3d — Does the sensory module predict the effect before it happens?

We next asked whether the sensory module could anticipate the step-11 difference identified in panel c. Using the same two runs, we compared their estimates of the physical state at step 11. Every point in panel d concerns that same event; moving along the horizontal axis changes only when the estimate was made, from step 3 through step 13. For example, the point at step 3 asks what the module expects to happen eight steps later. By then, it has received the changed command copy, and its prediction window first reaches step 11. Already at this earliest point, the predicted effects closely matched the actual group means: *−*0.364 predicted versus *−*0.361 actual for negative probes, and +0.358 versus +0.357 for positive probes. The module therefore anticipated the effect eight steps before it occurred and eleven steps before sensory feedback arrived. These averages do not imply accurate predictions in every episode. The later points show how the estimate evolves; those at or after step 11 concern a current or past event and do not themselves demonstrate advance prediction.

#### Figure 3e — Does this prediction depend on receiving a copy of the motor command?

Panel d shows that the prediction appears early enough to use the command copy. To test whether it actually depends on that information, we let the changed command act on the physical system but hid the change from the sensory module. At step 2, we supplied a copy of the original command instead of the changed one, leaving every other command copy intact. Thus, the physical disturbance still occurred, but the sensory module no longer received advance notice of this particular change. As before, the run without the probe provided the reference for measuring changes in the command, state, and prediction. We compared the effect predicted at step 3 with the physical effect at step 11. With the correct command copy, the early prediction captured the direction and mean size of the effect. When the change was hidden, that early prediction disappeared. This links the anticipation in panel d to information carried by the efference copy, before the disturbance can be observed through sensory feedback.

#### Figure 3f — Does the motor module act on the sensory prediction?

Finally, we asked whether the forecast changes what the motor module does. We started from the run without the probe and gave its motor module part of the sensory forecast from the probe run. This lets us test the response to a predicted disturbance without applying that disturbance to the run itself. Specifically, in the message generated at step 3 and received at step 5, we replaced the six physical-state forecasts for steps 6–11. These all referred to events still in the future when the message arrived. Target predictions, other message entries, and the motor module’s internal state just before message arrival were held fixed. We then compared the immediate motor commands, before any new task-imposed probe. A forecast of a higher physical state shifted the command downward; a forecast of a lower state shifted it upward. The motor response therefore opposed the predicted disturbance, consistent with an anticipatory correction. Panel f plots this response against the change in the step-11 forecast, although all six forecasts were replaced together. The test shows that communicated predictions influence action; the effect on tracking over the rest of the episode requires a separate test.

For panels c–e, we averaged episode differences within each training seed, separately for positive and negative probes, then plotted the mean and s.e.m. across ten seeds. In panel f, faint dots show individual episodes and solid dots show seed-level means for each probe-sign group.

#### Figure 3g — Does tracking depend on receiving the right sensory messages?

Panel f shows how a changed forecast affects the next motor command. Here we ask what happens to tracking as the controller continues to act. We temporarily gave the motor module sensory messages from another episode, replacing either the six longest-range state forecasts or the entire message, including target forecasts, for 1, 5, 10, or 20 steps. Each altered run was compared with normal communication from the same starting state, target, and noise. The controller remained active: changed commands could alter the physical state, later sensory feedback, and subsequent actions. This continuing interaction is what makes the test closed-loop.

Panel g shows the average distance between the physical state and target over the same 40-step window, beginning when the altered commands could first affect the state. Higher values mean worse tracking; the horizontal baseline and band show performance with normal communication. The comparison tests whether tracking depends on messages that fit the controller’s own situation. It does not isolate the benefit of prediction alone, because full-message replacement also changes target information, and the borrowed messages can become increasingly inconsistent with the recipient’s behavior.

### 4.2 Figure 4: Four-module reward-guided navigation system

**Figure 4a: Methods: Reward-guided navigation with DC**^2^ — *The agent moves through a landmark-filled corridor and adjusts its movement to obtain rewards. Results 2.5*

#### Task

The agent controlled its forward velocity to traverse a one-dimensional virtual corridor, slow at a reward site, and continue into subsequent laps. Each lap consisted of a 100-cm visible corridor followed by a 20-cm blank segment. The corridor contained five landmarks in the order A–B–A–B–A, with A at {10, 50, 90}cm and B at {30, 70} cm. Landmark identity therefore repeated every 40 cm and did not uniquely identify position. The agent had to combine sensory history, motor information, and reward experience to guide its behavior. Each session began at the corridor entrance and lasted 180 simulation steps.

#### Reward structure

A reward opportunity occurred when the agent crossed 75 cm within a lap. Delivery was sampled independently at each crossing with probability 0.85. If delivered, the reward magnitude depended on the applied velocity command 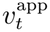:

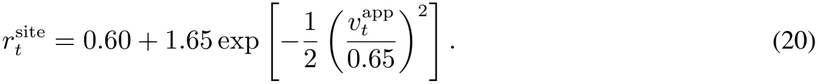

Here 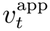 is the delayed wheel-speed command before the gain transformation. Lower values of this command at a crossing earned a larger reward. Reward delivery was a crossing event, not a reward for occupancy. Continuing through the blank segment provided access to another reward opportunity on the next lap. A separate movement reward encouraged continued traversal. If 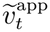 denotes the applied command, this reward was

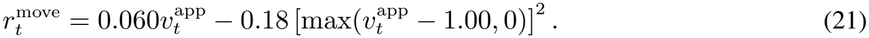

Thus, positive applied commands earned movement reward, with an additional penalty above the preferred-speed threshold. Local costs penalized squared command magnitude, command change, and change in command change, with coefficients 0.004, 0.018, and 0.010, respectively, plus a per-step cost of 0.0025. A penalty of 1.50 applied at session timeout if the agent had never reached the 100-cm corridor endpoint. MOTOR learning also included the learned BG-dependent vigor penalty described in the motor-module section. The resulting objective favored continued, smooth traversal with selective slowing near anticipated rewards.

#### Navigation control

MOTOR issued one nonnegative velocity command per step, bounded by 0*≤ v*_*t*_ *≤*1.45. Commands entered an actuator queue and were applied after three simulation steps. The relationship between applied command and displacement depended on an unobserved gain *g ∼ U* (0.5, 1.5), sampled once per session and held fixed within it. Each session also began with a randomly sampled stationary period, *T*_dwell_ *∼ U{*0, … , 10*}*, during which motor-driven movement was suppressed. With *I*_*t*_ = I[*t ≥ T*_dwell_], displacement was

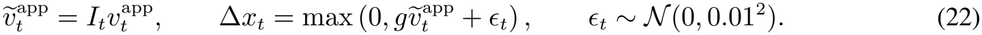

Noise was added after the stationary-period gate, so small noise-driven displacements remained possible during that period. Movement was forward-only, and commanded velocity did not uniquely specify displacement because gain and noise were hidden from the controller.

#### Network organization

The navigation network comprised four recurrent modules—visual (VIS), hippocampal (HPC), basal ganglia (BG), and motor (MOTOR)—with distinct local objectives and learned communication pathways (Figure 4a–c — Reward-guided navigation with DC^2^). Each module maintained its own recurrent state, allowing it to combine its current inputs with information accumulated over time.

VIS predicted upcoming visual observations at several future horizons. HPC predicted discounted future sensory occupancy across multiple timescales, providing a representation of the broader sensory sequence. BG predicted future reward events and their discounted occurrence from received sensory and hippocampal context. MOTOR learned a velocity-control policy through reinforcement learning, balancing continued traversal, lower wheel-speed commands at reward-site crossings, and smooth commands.

VIS and HPC exchanged delayed messages. VIS sent HPC learned context, and HPC returned a 24-dimensional contextual message. The fixed sensory encoding in the VIS packet was masked at the HPC recurrent input and retained only for local teaching targets. Both modules also supplied learned messages to BG and MOTOR. BG sent learned context to MOTOR and separately provided reward-related signals to motor learning. MOTOR acted on the environment and sent command efference copies to VIS and HPC.

The modules were trained concurrently. Local objectives trained each module’s recurrent dynamics and prediction or policy heads. Receiver objectives trained the learned incoming communication heads, with gradients stopped at the sending module’s recurrent state. Thus, a module could learn what information to send to a particular receiver without replacing its own local learning objective.

#### Delayed access to state and motor information

Information about the environment reached VIS with a three-step sensory delay, so VIS observed an earlier state of the world. Other modules received information about the environment through delayed messages from VIS and HPC. VIS and HPC exchanged messages with a four-step delay in each direction. Messages from either module reached BG and MOTOR after three steps, while messages from BG reached MOTOR after two steps. Thus, each module had to use information that had been generated earlier by its communication partners.

Motor commands followed two separate routes: one changed the environment, and the other informed the network about the intended action. Copies of each command reached VIS and HPC three steps after MOTOR issued it. The command also experienced a three-step actuation delay before being applied to the environment; its effect appeared in the next environmental state. That visual consequence then passed through the sensory delay before reaching VIS. A command issued at step *t* therefore reached VIS and HPC as an efference copy at *t* + 3, whereas its first possible visual consequence reached VIS at *t* + 7. The efference copy gave these modules advance information about an action whose sensory consequences were still unavailable. MOTOR also had direct access to its previous command and command change, which described intended control rather than measured movement.

Information about reward delivery also travelled through delayed pathways. A delivered reward first appeared in the sensory observation and reached VIS after the sensory delay. VIS then relayed the reward-delivery tag and magnitude to BG through a three-step pathway. The reward magnitude took another two steps to reach MOTOR’s learning procedure from BG. BG used the delivery tag as an input, while MOTOR used the delayed magnitude to learn from the outcome of earlier actions. Movement reward, overspeed and timeout penalties, and local command costs were available directly to MOTOR learning. This meant that MOTOR received immediate feedback about these local outcomes while waiting for reward-site feedback to arrive through the network.

**Figure 4b: Methods: Reward-guided navigation with DC**^2^ **: Visual module** — *The visual module predicts upcoming sensory observations and sends messages to the other modules. Results 2.5 · Appendix*

1. *Functional objective*. The primary objective of the visual module (VIS) was to predict how the visual environment would evolve over time. As the agent moves through the corridor, the appearance and relative position of landmarks change continuously. VIS therefore needs to integrate incoming visual observations with information about the agent’s movements to anticipate upcoming sensory states. We modeled VIS as a recurrent neural network trained to predict visual observations at multiple future time horizons, without explicit supervision about the agent’s physical position.
2. *Inputs*. VIS combined three inputs, totaling 59 features:
  1. *Visual observation (34 features)*. At each simulation step *t*, VIS received a 34-dimensional visual observation **s**_*t*_. The environment consisted of a 100-cm corridor containing five landmarks with alternating identities A and B, followed by a 20-cm blank segment. Landmarks A were located at {10, 50, 90} cm and landmarks B at {30, 70} cm, creating a repeating visual motif. For each landmark identity, the signed distance *d* to the nearest landmark was transformed into six features describing its visibility, apparent size, and relative bearing. Specifically, visibility was modeled as *e*^*−*|*d*|*/*18^, apparent size as (1 + |*d*| */*3)^*−*1^, and bearing as tanh(*d/*8). Three additional features captured their nonlinear combinations: visibility multiplied by apparent size, positive bearing, and negative bearing. Concatenating these features across both landmark identities produced a 12-dimensional sensory basis. The sensory basis was projected through a fixed random detector bank containing 32 units, with weights sampled from *N* (0, 0.7^2^) and biases from *N* (*−*0.25, 0.2^2^). The resulting responses were passed through a bounded softplus nonlinearity, *u/*(1 + *u*), where *u* = log(1 + *e*^*z*^), followed by independent Gaussian noise (*σ* = 0.02) and rectification at zero. Landmark-driven responses were suppressed in the blank segment. Two additional binary channels indicated whether the agent occupied the visible corridor or the blank segment, giving a 34-dimensional visual input. The visual observations contained no explicit absolute-position information.
  2. *Motor efference copy (one feature)*. The scalar command 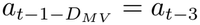 arrived from MOTOR with an effective three-step delay from issuance. It supplied information about intended movement, allowing VIS to learn the sensory consequences of motor commands. The command did not directly specify physical displacement because movement also depended on an unknown wheel gain, a three-step actuation delay, and process noise.
  3. *Hippocampal context (24 features)*. The contextual signal 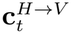 arrived from HPC after a four-step communication delay. This learned representation supplied information from HPC’s sensory history and successor predictions, complementing the current visual observation.
3. *Recurrent architecture*. VIS used a gated recurrent unit (GRU) with 72 hidden units. The recurrent state was updated as

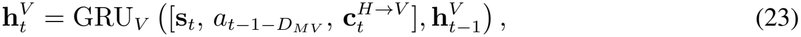

where 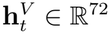 is the VIS recurrent state, *D*_*MV*_ = 2 is the MOTOR-to-VIS queue delay (the effective delay from command issuance is 1 + *D*_*MV*_ = 3 steps), 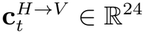 is the contextual feedback received from HPC. The GRU therefore received 59 input features. Its recurrent units were not assigned predefined functions, but learned to retain and update information useful for predicting future sensory observations.
4. *Outputs*. VIS produced local sensory predictions and separate messages for three receiving modules:
  1. *Future visual predictions (136 values)*. From this recurrent representation, VIS predicted the complete 34-dimensional visual observation at four future horizons, *K*_*V*_ = *{*1, 5, 12, 24*}* simulation steps:

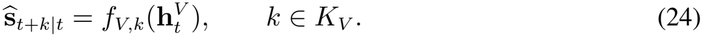

Here, 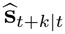 denotes the visual observation expected at time *t* + *k*, predicted using the recurrent state available at time *t*. All four predictions were generated by a shared two-layer prediction head consisting of a 72-unit tanh hidden layer and a linear output layer with 4 *×* 34 = 136 units.
  2. *Sensory packet to HPC (36 features)*. VIS communicated back to HPC through a 36-dimensional packet consisting of the fixed 12-dimensional sensory encoding and a learned 24-dimensional context:

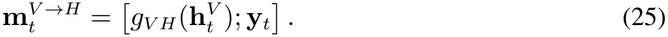

The learned context used a 72 *→*36 *→*24 network with tanh hidden and output activations. The fixed component was **y**_*t*_ = tanh(*P*^*⊤*^**s**_*t*_), where *P ∈ ℝ*^34*×*12^ was an orthonormal random projection (a specific seed) held fixed throughout training. The complete packet was transmitted with a four-step delay.
  3. *Context and reward signals to BG*. The VIS-to-BG pathway transmitted an eight-dimensional learned projection of the VIS recurrent state, together with separately relayed reward-event and sensory-outcome signals, after a three-step delay. BG’s reward-prediction objectives trained the learned communication head.
  4. *Context message to MOTOR (136 features)*. A separate 136-dimensional learned projection of the VIS recurrent state reached MOTOR after a three-step delay and was optimized through the motor policy objective. This message was distinct from the local visual-prediction output. The communication heads were independent of the local visual-prediction head, allowing outgoing information to be shaped by the requirements of each receiving module.
5. *Training procedure*. The local VIS objective was to minimize the difference between predicted and subsequently observed visual features:

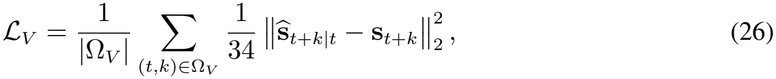

where Ω_*V*_ contains valid time–horizon pairs for which future observations were available within the recorded session. The loss was averaged across sessions and valid prediction horizons.

Thus, VIS learned a recurrent representation of visual dynamics by predicting future sensory observations from current visual inputs, delayed motor commands, and contextual feedback. No explicit position, physical displacement, wheel gain, or delay estimates were supplied as training targets or recurrent inputs.

The HPC-to-VIS context head was optimized through the VIS sensory-prediction loss, with gradients stopped at the sending HPC recurrent state. The VIS-to-HPC context head was optimized through HPC’s successor-feature prediction loss. Gradients from this receiver objective updated the communication head but did not directly modify VIS recurrent dynamics. Consequently, VIS learned what additional information to send according to its usefulness for HPC’s predictive objective, rather than simply reconstructing its current visual input.

**Figure 4b: Methods: Reward-guided navigation with DC**^2^ **: Hippocampus module** — *The hippocampal module predicts future sensory occupancy from delayed visual messages and motor-command copies. Results 2.5 · Appendix*

1. *Functional objective*. The hippocampal module (HPC) predicts the sensory states the agent is likely to encounter over extended temporal horizons. Unlike VIS, which predicts visual observations at specific future time points, HPC learns a successor representation that summarizes the expected future occupancy of sensory features across multiple timescales. This allows HPC to integrate information about the sequence of sensory experiences, rather than representing only the immediately observed visual scene. Because visual landmarks repeat along the corridor, predicting their future occurrence requires integrating sensory history with information about the agent’s movement.
2. *Inputs*. HPC combined two inputs, totaling 37 features:
  1. *Visual sensory packet (36 features)*. The message 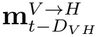 arrived from VIS after *D*_*V H*_ = 4 steps. It contained a fixed 12-dimensional sensory encoding and a learned 24-dimensional context. The fixed channel supplied sensory features with a stable meaning, while the learned context was optimized for HPC’s successor-prediction objective.
  2. *Motor efference copy (one feature)*. The scalar command 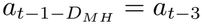 arrived from MOTOR with an effective three-step delay from issuance. The queue delay was *D*_*MH*_ = 2 steps, with one additional step because the queued value was the previous command. It provided information about intended movement, allowing HPC to integrate sensory observations with recent actions. Because physical displacement also depended on an unknown wheel gain and a three-step actuation delay, HPC had to learn the relationship between actions and sensory transitions from experience.
3. *Recurrent architecture*. HPC used a GRU with 72 hidden units. The recurrent state was updated according to

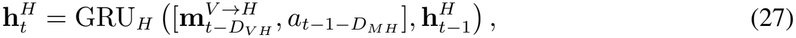

where 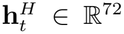 is the HPC recurrent state, *D*_*V H*_ = 4 is the VIS-to-HPC communication delay, and *D*_*MH*_ = 2 is the MOTOR-to-HPC queue delay (the effective delay from command issuance is 1 + *D*_*MH*_ = 3 steps). Thus, the GRU received 37 input features in total.
4. *Outputs*. HPC produced local successor predictions and separate messages for three receiving modules:
  1. *Sensory successor predictions (48 values)*. HPC predicted 12-dimensional sensory successor features at four temporal discount factors, Γ_*H*_ = {0.80, 0.90, 0.95, 0.98} .
The successor predictions were generated by a two-layer network consisting of a 72-unit tanh hidden layer and a linear output layer producing 4 *×* 12 = 48 values:

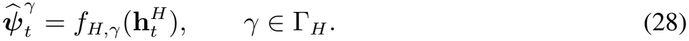
  2. *Context feedback to VIS (24 features)*. HPC projected its recurrent state through a 72 *→* 36 *→* 24 network with tanh hidden and output activations. This context reached VIS after four steps and was trained through VIS sensory-prediction error, with HPC recurrent states detached.
  3. *Context message to BG (24 features)*. The HPC-to-BG pathway used a two-layer network with a 36-unit tanh hidden layer and a 24-dimensional tanh output, transmitted with a three-step delay. This message was optimized through BG’s reward-prediction objectives, allowing information contained in HPC’s sensory successor representation to support the prediction of future reward.
  4. *Context message to MOTOR (eight features)*. The HPC-to-MOTOR pathway similarly projected the 72-dimensional recurrent state through a 36-unit tanh hidden layer to an eight-dimensional output, transmitted with a three-step delay. This message was optimized through the MOTOR policy objective. These communication pathways were trained independently of HPC’s local successor-prediction head, with downstream gradients updating the corresponding communication heads rather than HPC recurrent dynamics.
  5. *Training procedure*. From its recurrent state, HPC predicted sensory successor features at four temporal discount factors, Γ_*H*_ = {0.80, 0.90, 0.95, 0.98}. For each discount factor *γ*, the successor target was defined as

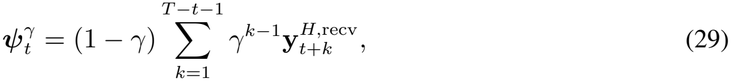

where 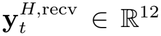 denotes the fixed sensory component of the VIS message received by HPC at time *t*. The discount factor determines how far into the future the representation extends: smaller values emphasize sensory features expected in the near future, whereas larger values integrate sensory information over longer timescales. The factor (1 *− γ*) sets the infinite-horizon normalization; the recorded finite sum was not renormalized or bootstrapped.

HPC was trained to minimize the mean-squared error between predicted and subsequently observed successor features:

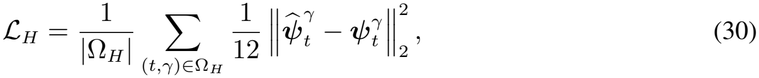

where Ω_*H*_ contains valid time–discount pairs with *t ≥ D*_*V H*_ = 4, excluding startup steps before the first VIS packet arrives. Targets were detached from the optimization graph. Successor targets were constructed from recorded sequences of sensory messages arriving at HPC. To avoid unreliable targets near the end of a session, a time–discount pair was included only when the missing discounted future mass, *γ*^*T −t−*1^, was at most 0.20, where *T* is the session length.

This objective encouraged HPC to maintain a representation of the expected future sensory sequence across multiple timescales. Since repeated landmarks could produce similar instantaneous sensory inputs at different locations, accurate successor prediction could benefit from distinguishing their broader temporal context. However, HPC was not explicitly trained to represent absolute position or individual place fields; any spatial selectivity emerged from learning to predict future sensory features.

HPC training and prediction accessed only its received VIS packets and motor messages. Future fixed sensory components of received packets supplied the local teaching targets; raw environmental observations and ground-truth task variables were not accessed by this objective. Outgoing HPC context heads were trained by receiver objectives with HPC recurrent states detached. The incoming VIS context head was trained by the HPC successor loss with VIS recurrent states detached. Neither module received explicit timestamps or delay indicators.

**Figure 4b: Methods: Reward-guided navigation with DC**^2^ **: Basal ganglia module** — *The basal ganglia module predicts future rewards and communicates reward-related signals to the motor module. Results 2.5 ·Appendix*

1. *Functional objective*. The basal ganglia module was designed to predict the following: given what the visual and hippocampal modules communicate and the rewards encountered so far, when should the agent expect another reward? BG learned two complementary predictions. The first estimated the expected occurrence of future reward signals over multiple timescales, while the second estimated the probability that a reward event would occur within specific upcoming windows. Together, these predictions allowed BG to represent both the longer-term availability and the imminence of reward. BG learned from delayed reward signals actually experienced by the agent, without being told the reward-site position or the appropriate motor command.
2. *Inputs*. BG combined three inputs, totaling 33 features:
  1. *Hippocampal message (24 features)*. The learned message 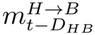 arrived from HPC after *D*_*HB*_ = 3 steps. It supplied context derived from HPC’s recurrent representation of future sensory occupancy. A learned relevance vector weighted its dimensions before they entered the BG GRU, as described below.
  2. *Visual message (eight features)*. The learned message 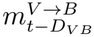 arrived from VIS after *D*_*V B*_ = 3 steps. It supplied visual context through a communication head trained by BG’s reward-prediction objectives.
  3. *Reward-delivery tag (one feature)*. The binary indicator 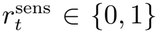 was relayed through the VIS-to-BG pathway with the same three-step delay. It signaled an actual past reward delivery, rather than an advance cue about reward location. Delivered reward magnitude was relayed separately to MOTOR learning and was not an input to the BG GRU.
  BG received neither absolute position nor environmental wheel gain.
3. *Recurrent architecture*. BG used a GRU with 64 hidden units. To allow BG to learn which dimensions of the incoming HPC representation were most relevant for reward prediction, the HPC message was multiplied elementwise by a learned relevance vector *w ∈ ℝ*^24^:

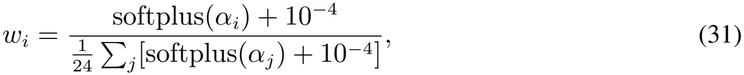

where the trainable parameters *α*_*i*_ were initialized to zero. The normalization maintained a mean relevance weight of one while allowing BG to emphasize different components of the HPC message. The recurrent update was

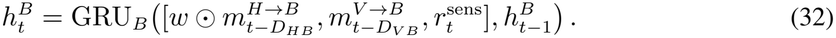

Here 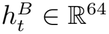 is the BG recurrent state; 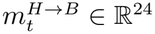 and 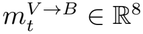 are learned messages emitted by HPC and VIS, respectively; and *D*_*HB*_ = *D*_*V B*_ = 3 are their communication delays in simulation steps. The BG recurrent state was transformed into a 24-dimensional reward representation,

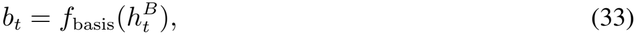

using a two-layer network with a 64-unit tanh hidden layer and a 24-dimensional tanh output. This intermediate representation allowed multiple reward predictions to share a common recurrent context, rather than requiring the network to compress all reward-related information into a single scalar. Two prediction heads operated on this shared representation. The value head consisted of a 24-unit tanh hidden layer followed by four linear outputs, corresponding to different temporal discount factors. The reward-event head consisted of a 12-unit tanh hidden layer followed by three outputs, representing the logits of reward occurrence within different future windows.
4. *Outputs*. BG produced two sets of reward predictions, a learned motor message, and a reward-imminence signal:
  1. *Discounted reward-event predictions (four values)*. A reward signal indicates that a reward has just been encountered, but does not directly specify when another reward will occur. BG therefore learned to predict the expected occurrence of future reward signals over multiple timescales. Smaller temporal discounts emphasized rewards expected soon, whereas larger discounts integrated reward expectations over longer periods.
For each discount factor *γ ∈* Γ_*B*_ = {0.50, 0.80, 0.95, 0.99} , BG predicted a normalized discounted sum of future received binary reward tags:

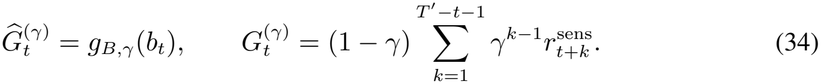

Here *T* ^*′*^ denotes the length of the recorded reward-tag sequence. These predictions estimate discounted future reward-event occupancy, rather than the magnitude of future reward. They are distinct from the value function used by MOTOR’s PPO critic.
  2. *Reward-event probabilities (three windows)*. Because discounted reward predictions do not explicitly distinguish an imminent reward from reward expected over a broader future interval, BG also learned to predict whether at least one reward event would arrive within each of three future windows, *K*_*B*_ = *{*5, 12, 24*}*:

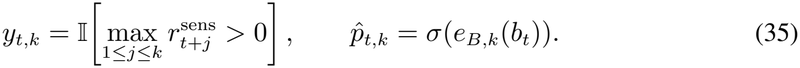

Here *y*_*t,k*_ indicates whether a positive reward tag was received within the next *k* steps, and 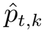 is the predicted probability of that event.
  3. *Context message to MOTOR (eight features)*. BG communicated reward-related information to MOTOR without directly prescribing a motor action. Its recurrent state was projected through a two-layer network with a 32-unit tanh hidden layer and an eight-dimensional tanh output:

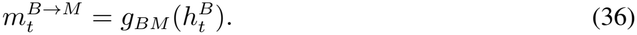

This message reached MOTOR after a two-step communication delay and was optimized through MOTOR’s proximal policy optimization (PPO) objective. The message was distinct from the reward-basis representation and from the explicit reward-prediction outputs.
  4. *Reward-imminence signal (one scalar)*. In addition, BG’s reward-event predictions were combined into a scalar estimate of reward imminence:

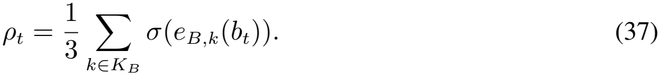

This estimate was transmitted to the motor-learning computation with a two-step delay and used to introduce a velocity-dependent penalty:

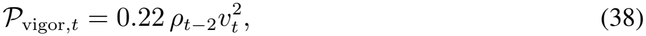

where *v*_*t*_ is the newly selected motor velocity command. This penalty encouraged the motor policy to reduce its velocity when reward was predicted to be imminent, without BG explicitly specifying the appropriate velocity. The reward-imminence estimate was detached from PPO gradients, preventing MOTOR from changing BG’s event predictions merely to reduce its own penalty.
5. *Training procedure*. BG learned reward-value and reward-event predictions from every step of each collected session. The reward-value loss averaged squared prediction errors across the four discount heads:

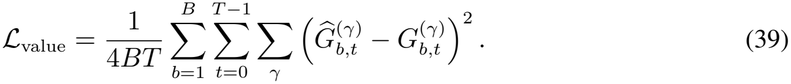

The reward-event loss averaged binary cross-entropy across the three prediction windows:

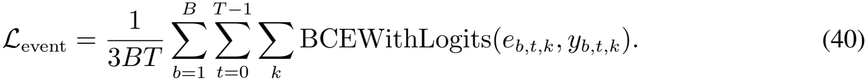

Here *B* = 40 parallel sessions and *T* = 180 steps per session.

In addition to predicting reward, BG was encouraged to preserve information about the sensory and hippocampal context it received. Without this auxiliary objective, optimizing only the reward predictions could allow the intermediate representation to discard aspects of the incoming context that were not immediately useful for predicting reward.

To preserve this information, the concatenated reward-weighted HPC message and VIS message were projected into a fixed 24-dimensional target representation:

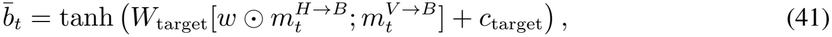

where *W*_target_ maps the 32-dimensional incoming context to 24 dimensions. Here the message notation refers to the signals received by BG at time *t*, after their respective transmission delays.

The auxiliary objective minimized the difference between the learned reward representation and this target:

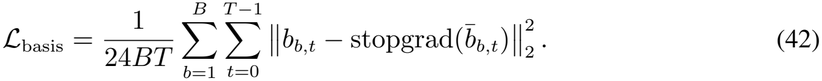

The target projection was randomly initialized and not optimized, so the auxiliary loss encouraged BG to retain a fixed nonlinear projection of its incoming context. The reward-basis representation itself remained trainable, with its reward-related structure shaped by the value and event prediction objectives.

The combined BG loss was

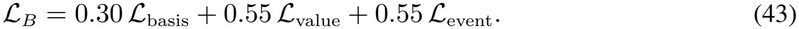

The BG recurrent dynamics, reward-basis representation, reward-value and reward-event heads, and incoming VIS-to-BG and HPC-to-BG communication heads were optimized through *ℒ*_*B*_. The source VIS and HPC recurrent states were detached during these updates, allowing BG’s predictive objectives to train the incoming communication heads without directly modifying the recurrent dynamics of the sending modules. The BG-to-MOTOR communication head was optimized separately through MOTOR’s PPO objective, using detached BG recurrent states.

During training, BG recomputed each recurrent update from the hidden state saved during the rollout. Prediction errors updated the current computation but were not propagated through earlier recurrent states.

**Figure 4b: Methods: Reward-guided navigation with DC**^2^ **: Motor module** — *The motor module combines delayed messages to control movement and learns from experienced reinforcement. Results 2.5 · Appendix*

1. *Functional objective*. The motor module was designed to learn how fast to move through the corridor based on predictive information received from VIS, HPC, and BG. Its objective was to maintain forward movement, slow near anticipated reward opportunities, and avoid unnecessarily large or abrupt changes in motor commands. Unlike VIS, HPC, and BG, which learned local prediction objectives, MOTOR learned an action policy through reinforcement learning. Importantly, MOTOR received no direct information about the agent’s physical position or environmental movement gain, and therefore had to learn appropriate actions from delayed communication and experienced rewards.
2. *Inputs*. MOTOR combined five inputs, totaling 154 features:
  1. *Visual message (136 features)*. The learned message 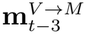 arrived from VIS after three steps. A dedicated communication head transformed the VIS recurrent state into information for motor control; this message was separate from VIS’s local visual-prediction output and was trained through MOTOR’s PPO objective.
  2. *Hippocampal message (eight features)*. The learned message 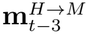 arrived from HPC after three steps. It conveyed a projection of the HPC recurrent state, shaped by the motor policy objective to support control.
  3. *Basal ganglia message (eight features)*. The learned message 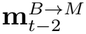 arrived from BG after two steps. It conveyed BG recurrent context through a PPO-trained communication head. Reward magnitude and the BG reward-imminence signal entered the learning objective separately, rather than this recurrent input.
  4. *Previous velocity command (one feature)*. The locally available scalar *v*_*t−*1_ recorded the command issued on the preceding step. It described intended control, not measured physical velocity or displacement.
  5. *Previous command change (one feature)*. The locally available scalar Δ*v*_*t−*1_ = *v*_*t−*1_ *− v*_*t−*2_ described the most recent change in the issued command. Together with the previous command, it supplied local control history without requiring an additional communication pathway. The concatenated recurrent input was

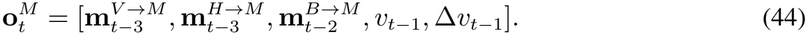
3. *Recurrent architecture*. MOTOR used a GRU with 64 hidden units:

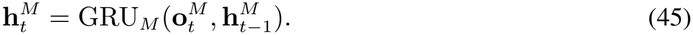

Separate actor and critic heads each used a 64-unit tanh hidden layer followed by a scalar linear output.
4. *Outputs*. MOTOR produced three outputs:
  1. *Velocity command*. The actor selected a nonnegative command bounded by *v*_max_ = 1.45:

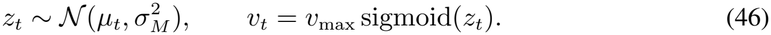

Sampling supported exploration during training; evaluation used the actor mean. The learned log *σ*_*M*_ was initialized to −0.85. Commands affected movement after a three-step actuation delay, with displacement depending on the session’s movement gain and noise. The applied command after this delay is denoted by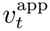.
  2. *Value estimate*. The critic estimated expected future return to guide policy learning.
  3. *Efference copies*. Scalar copies of issued commands reached VIS and HPC after three steps, allowing them to anticipate movement before its visual consequences arrived.
5. *Training procedure*. During movement, the local reward encouraged forward commands while penalizing excessive speed:

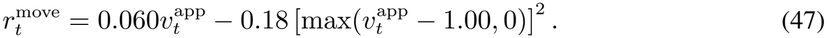

Applied commands earned movement reward, with an increasing penalty above the preferred command-speed threshold. These movement and overspeed terms were provided directly to the MOTOR reinforcement-learning objective rather than being communicated through BG.

A reward opportunity occurred whenever the agent crossed the reward site at 75 cm within a lap. Reward delivery was probabilistic, with an independent probability of 0.85 at each crossing. When reward was delivered, its magnitude depended on the delayed wheel-speed command 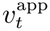, before multiplication by the movement gain:

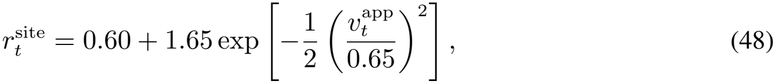

and was zero when reward was omitted. This reward structure favored lower delayed wheel-speed commands at crossings while retaining a positive reward for reaching the site. Because reward was delivered only upon crossing, remaining stationary near the reward location did not generate additional reward.

The reward-site outcome was observed only after the physical crossing and communicated to MOTOR through the VIS-to-BG reward-outcome pathway followed by the BG-to-MOTOR delay. Thus, MOTOR did not receive the reward-site outcome immediately when the crossing occurred. BG separately received a binary indicator of actual reward delivery, rather than the delivered reward magnitude.

MOTOR also incurred locally available penalties for the magnitude and temporal variation of its issued commands:

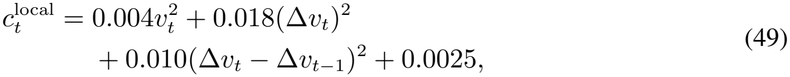

where Δ*v*_*t*_ = *v*_*t*_ *− v*_*t−*1_. These terms penalized large commands, abrupt changes in velocity, and changes in acceleration, encouraging smoother motor behavior. An additional penalty of 1.50 was applied at the end of a session if the agent had not reached the 100-cm corridor endpoint. Reaching the endpoint or completing a lap did not terminate the session.

In addition to its learned contextual message, BG provided an estimate of reward imminence derived from its predictions of future reward events. For the three prediction windows *K*_*B*_ = {5, 12, 24} , the reward-imminence estimate was

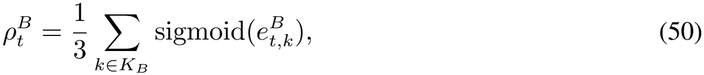

where 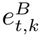 denotes the corresponding reward-event logit.

After a two-step delay, this estimate modulated the cost of the newly issued motor command:

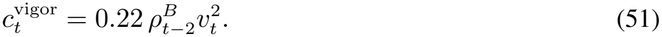

This penalty encouraged MOTOR to reduce its velocity when BG predicted that reward was imminent, without BG explicitly specifying a desired action. The reward-imminence signal was detached from PPO gradients, preventing MOTOR from modifying BG’s predictions merely to reduce the vigor penalty. This signal influenced MOTOR through its reinforcement-learning objective rather than as an additional recurrent input.

MOTOR was trained using a reinforcement signal combining delayed reward-site outcomes, directly available movement feedback, local motor costs, and BG-dependent modulation:

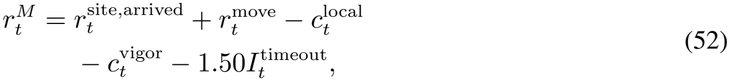

where 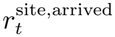 is the reward magnitude received through the VIS-to-BG-to-MOTOR pathway, and 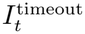 indicates the final step of a session that failed to reach the corridor endpoint.

This reinforcement signal differed from the environment’s immediate reward because reward-site outcomes were delayed through the communication network, whereas movement feedback and locally known motor costs were available directly to the learning procedure. Neither the reward magnitude nor the BG reward-imminence estimate was included in the MOTOR recurrent input.

**Figure 4d–g: Methods: Reward-guided navigation with DC**^2^ **: Network training and performance** *Results 2.5*

We assessed learning at two levels: whether the four-module network improved its navigation behavior, and whether individual modules learned their specialized prediction objectives.

#### Figure 4d: Training return

We tracked the cumulative reward obtained during navigation as training progressed. Return reflects the combined consequences of movement, reward collection, and the costs included in the motor objective. Increasing return therefore indicates that the network learned behavior better suited to the task. For visualization, each training curve was smoothed using a centered moving average over 15 updates, and the mean was calculated across ten independently trained networks.

#### Figure 4e: Motor velocity across position and gain

We examined how the motor module adjusted velocity as the agent approached the reward location. Velocity was summarized as a function of corridor position for low, intermediate, and high movement gains. Gain determines how much displacement results from a motor command, so these conditions change the relationship between commanded movement and progress through the environment. Slowing near the reward site indicates that the network learned to adjust its behavior in anticipation of reward, rather than maintaining the same velocity throughout the corridor.

#### Figure 4f: Basal ganglia reward predictions

We examined the basal ganglia module’s predicted future reward across corridor position. Predictions were evaluated at several discount factors, which emphasize different future timescales: smaller discount factors emphasize imminent rewards, whereas larger factors retain sensitivity to more distant rewards. An increase in predicted reward as the agent approaches the reward site indicates that the module learned to associate its incoming context with subsequent reward events.

#### Figure 4g: Module prediction losses

We tracked the training losses associated with the specialized objectives of the visual, hippocampal, and basal ganglia modules. These objectives concern future sensory states, sensory successors, and future rewards, respectively. Decreasing loss indicates improved agreement between a module’s predictions and its training targets. Because the modules predict different quantities and use different loss definitions, their loss magnitudes should be interpreted within each module rather than compared directly across modules.

**Figure 5a,b: Methods: Reward-guided navigation with DC**^2^ **: Distributed spatial tuning across modules** — *This analysis asks where along the corridor individual units are most active. Results 2.6*

#### Measuring activity at each position

We asked where along the corridor each unit was most active, and whether this pattern repeated across laps. We recorded hidden-state activity in VIS, HPC, BG, and MOTOR from a specific seed, selected in advance as the example network without screening tuning results. We ran 300 independently generated evaluation sessions, extending each session from 180 to 720 steps to collect more complete laps, without further training. We divided the 100-cm visual corridor into 40 bins, each 2.5 cm wide. For each unit, we averaged all recorded activity samples within each bin to obtain a spatial tuning curve: its average activity as a function of position.

Within each session, laps were numbered from one. Complete odd-numbered laps were used to select and order units, while complete even-numbered laps were reserved for the heat maps. This gave 835 fitting laps and 663 display laps; 255 unfinished traversals were excluded. Keeping these data separate let us ask whether a spatial pattern identified on one set of laps was also visible on other laps.

We divided fitting laps by even- and odd-indexed sessions and correlated the two position-dependent tuning curves for each unit. Units with Pearson *R >* 0.15 were retained; all units in the illustrated network passed this criterion (72 VIS, 72 HPC, 64 BG, and 64 MOTOR). Display laps did not contribute to selection. This criterion measured repeatability, without requiring a localized place field.

#### Ordering and displaying units

For each selected unit, we found the position of its largest average response across all fitting laps. We ordered units by this preferred position, with early positions at the bottom of each heat map and late positions at the top. Each row then showed the unit’s tuning curve calculated from the separate display laps. We scaled each displayed curve so that its minimum was 0% and its maximum was 100%. Values at or below 70% were white, and values from 70% to 100% became progressively darker, reaching black at the maximum. This emphasizes where each unit responds most strongly, rather than comparing absolute activity between units. The heat maps displayed the position bins directly, without additional visual smoothing. A/B labels mark the model’s landmark positions; scale bars indicate 20 units and 20 cm.

#### Interpretation and comparison with the experiment

The unit ordering, bottom-to-top orientation, and grayscale range follow the experimental display conventions illustrated in Figure 5b. For the model analysis, we used min–max normalization and a repeatability threshold of *R >* 0.15; these choices were not confirmed to match the experimental analysis. Model hidden-state activity can be negative, unlike spike rates, and the model’s landmark coordinates were retained. Finally, recurrent states continued across lap boundaries: fitting and display laps used different samples, but laps from the same session shared an ongoing network state and were not independent sessions.

**Figure 5c,d: Methods: Reward-guided navigation with DC**^2^ **: Time-varying encoding of task variables and selectivity analysis** — *This analysis asks which task variables explain unit activity beyond the pattern associated with elapsed time. Results 2.6*

#### Encoding unit activity with a time-varying linear model

We asked whether differences in task variables across sessions could help explain differences in each unit’s activity, beyond the activity pattern expected simply from elapsed session time. We analyzed VIS, HPC, BG, and MOTOR in ten seeds, using 300 evaluation sessions of 180 steps per seed. Panel c shows the example seed used in panel a; panel d summarizes all ten seeds.

We fitted eight predictors together: position within the lap, wheel velocity, cumulative wheel distance, forward distance to the next reward site, signed distance to the nearest A landmark, signed distance to the nearest B landmark, a post-crossing indicator, and a reward-outcome indicator. The post-crossing indicator was one during the 0–20 steps after an observed reward-site crossing, whether reward was delivered or omitted. The reward-outcome indicator was one only during that window after a rewarded crossing. Both were zero outside the window. Including both indicators allowed the model to distinguish activity associated with passing the reward site from the additional association with reward delivery. Timing was aligned to the first observation after the environmental crossing, using the same clock for all modules.

For each unit, a linear model combined the eight predictors to estimate its activity. Each predictor had a weight that could change with elapsed session time, allowing its association with activity to become stronger, weaker, or change sign during a session. Predictors and unit activity were standardized separately at each time point using only the training sessions. This placed variables with different units on comparable scales and removed the average activity pattern at each session time.

Rather than estimate an unrelated weight at every time point, we represented the changing weights using a small set of temporal patterns shared across predictors and units. This was a low-rank model: combinations of 2, 5, or 10 learned temporal patterns described all the weights. We also penalized large weights with an *L*_2_ penalty. The fit was initialized from separate ridge regressions at each time point and then optimized jointly. We selected the number of temporal patterns and penalty strength (0.001 or 0.01) by their prediction error on validation sessions drawn only from the training set.

We divided the 300 sessions into three groups. Each group served once as the held-out test set, with the other two groups used for training and internal validation. All samples from a session stayed together, and test sessions were not used to normalize the data or choose model settings. We compared the fitted model with a baseline that predicted only the training-session mean activity at each session time. For each unit, we calculated the improvement in held-out explained variance,

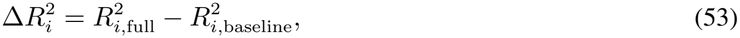

and averaged it across the three test folds. Units with 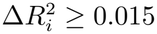 were included in panels c,d. For the specific seed, this selected 72 VIS, 72 HPC, 64 BG, and 63 MOTOR units. Selection meant that the task variables jointly improved prediction; it did not establish that every individual variable was encoded by that unit. The cutoff was an effect-size criterion, not a statistical significance test.

#### Reading the heat maps (panel c)

Each row represents a selected unit and each column a task variable. We summed each variable’s standardized weights across sampled session times and averaged those sums across the three folds. Red indicates a positive summed association, blue a negative one, and white a value near zero, using the same color scale across modules. Opposite signs at different times can cancel in this summary. Within each module, units were grouped by the variable with the largest summed absolute weight, then ordered by their total signed weight across variables. The reward-outcome column therefore summarizes an association with delivered versus omitted reward during the post-crossing window, with the other predictors included in the same model.

#### Reading the summary bars (panel d)

To summarize association strength without cancellation between positive and negative weights, we took the absolute value of each weight before summing across time and averaging across folds. Within each seed, we took the median of this quantity across selected units in a module. Each bar shows the mean of these medians across the ten seeds, with a 95% interval from 10,000 bootstrap resamples of seeds. These values describe the magnitude of the fitted associations, rather than the fraction of units selective for a variable or the amount of variance uniquely explained by it.

#### Interpretation

This analysis asks whether task variables help explain unit activity beyond the average pattern associated with elapsed session time. Panel c shows the direction of each unit’s fitted associations, whereas panel d summarizes their strength across units and networks without cancellation between positive and negative weights. Associations with several variables across modules are consistent with distributed, mixed representations, even when the modules have different learning objectives. The coefficients describe associations within a model containing all eight predictors; they do not measure the variance uniquely explained by each variable or establish that the network uses that information to control behavior. Because task variables are correlated, their contributions cannot always be cleanly separated. A small signed coefficient can also reflect opposing effects at different times, and a weak linear association does not rule out nonlinear encoding.

**Figure 5e,f: Methods: Reward-guided navigation with DC**^2^ **: Population decoding of navigation variables** — *These analyses ask which task variables can be read out from each module’s population activity on held-out sessions. Results 2.6*

#### Networks and evaluation data

We analyzed ten independently trained intact networks, with weights frozen during 300 autonomous evaluation sessions of 180 steps per network. We fitted readouts separately for VIS, HPC, BG, and MOTOR, using all hidden units.

#### Continuous-variable decoding (e)

The six targets were position within the lap, physically applied wheel velocity, cumulative wheel distance, forward distance to the next reward site, and signed distances to the nearest A and B landmarks. Reward distance was calculated modulo the full 120-cm lap, including the blank segment. We used samples within the 100-cm corridor and excluded the blank segment. For each module, linear ridge regression predicted each target from the population state at the same observation step, with a common environmental clock across modules.

We divided the sessions into three outer folds. Within each outer training partition, every fourth session formed an inner validation set. At each elapsed session time, we subtracted the training-session mean from population activity and target values; time points supported by fewer than ten training sessions were excluded. Activity features and target residuals were scaled using training data only. For each target, validation mean squared error selected a ridge penalty from {0.001, 0.01, 0.1} times the number of fitting samples. We then refitted preprocessing and the selected decoder on the complete outer training partition, predicted the held-out sessions, and added back the training-derived target mean at each time.

We pooled held-out squared errors across the three folds and reported decoding skill,

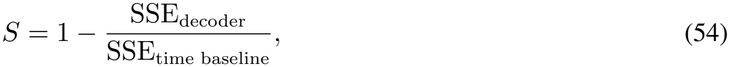

where the baseline predicted the training-session mean target at each elapsed time. A score of zero indicates performance equal to this time-only baseline, one indicates perfect prediction, and negative values indicate worse prediction. Thus, positive skill measures information available beyond the average progression through a session.

#### Reward-outcome decoding (f)

We classified physical reward delivery versus omission at reward-site crossings. Crossings were identified from cumulative traveled distance and aligned to the first observation after crossing, rather than to the delayed reward tag received by BG. Eligible crossings had a complete 0–20-step post-crossing window. For each module, we concatenated all hidden-unit values over these 21 steps into one feature vector per event. A standardized, class-balanced logistic regression with an *L*_2_ penalty classified the outcome. Three-fold outer and inner splits were stratified by outcome and grouped by session, so events from the same session never crossed fitting and test partitions. Inner held-out ROC AUC selected *C∈* { 0.001, 0.01, 0.1, 1} ; feature scaling and the selected classifier were then refitted on all outer-training events. We pooled outer-test predictions to calculate one ROC AUC per module and network; chance performance is 0.5.

#### Summaries

Panels e,f show means across the ten networks, with 95% percentile intervals from 10,000 bootstrap resamples of networks; panel f also shows individual-network scores. Networks were weighted equally.

#### Interpretation

Successful decoding means that a module’s population activity contains information from which an external readout can estimate a task variable in new sessions. In panel e, positive decoding skill indicates information beyond what could be predicted from elapsed session time alone. In panel f, above-chance performance means that activity after a reward-site crossing distinguishes reward delivery from omission; it does not demonstrate anticipation of reward. Recoverable information across VIS, HPC, BG, and MOTOR supports distributed representations despite their different learning objectives. However, decoding does not establish that a module uses this information for its own computation or that it is necessary for behavior.

**Figure 6a: Methods: Reward-guided navigation with DC**^2^ **: Population decoding of navigational signals after selective communication perturbations** — *This analysis asks how silencing learned message content changes held-out population decoding while the network performs the task autonomously. Results 2.7*

We evaluated ten trained networks with frozen weights in 300 sessions of 180 steps per condition and seed. Each network ran intact and with one of seven learned pathways perturbed: VIS-to-HPC, VIS-to-BG, VIS-to-MOTOR, HPC-to-VIS, HPC-to-BG, HPC-to-MOTOR, or BG-to-MOTOR. The selected learned message content was replaced with zeros at queue insertion throughout evaluation. Fixed reward-tag, outcome, and other non-context fields in the VIS-to-BG packet remained intact. Thus, these interventions did not remove every field in a composite packet. Native sensory and communication delays and both MOTOR efference-copy channels were preserved.

In every condition, the network’s own MOTOR commands controlled movement and subsequent sensory input. Initial session randomization was matched, with reproducible reward draws paired by the ordinal reward opportunity within each session. Crossing times, numbers of encounters, and experienced outcomes could therefore differ.

We used the population-decoding procedures described in Figure 5e,f:Methods, fitting new decoders separately to intact and silenced activity. The targets, model families, regularization searches, and held-out scores were unchanged. Continuous-variable outer folds shared session assignments across conditions, but each condition used its own training-derived time means, scaling, selected penalties, and time-only baseline. Reward classification used each condition’s eligible crossings and outcomes.

Open and filled circles show mean intact and silenced scores across seeds. Two-sided paired *t* tests compared silenced with intact scores within each seed. Benjamini–Hochberg correction controlled FDR at 5% across the full family of 196 pathway-by-module-by-variable comparisons; stars mark adjusted *p <* 0.05. Tests assess each module against its own intact baseline, not differences between modules.

The analysis measures information recoverable by these decoder families during autonomous task performance. Changes include altered population activity, behavior, sensory experience, target variability, and reward encounters; they do not isolate a direct neural-information effect or quantify total information. The analysis does not test whether DC^2^ ‘s particular learning rules are necessary.

**Figure 6b,c: Methods: Reward-guided navigation with DC**^2^ **: Probing functional dissociations using hypothetical BOLD signals** — *This analysis asks which task variables and landmark changes are reflected in hypothetical BOLD signals derived from each module’s activity magnitude or hidden-state updating. Results 2.8 · Appendix*

We asked whether a slow, aggregate readout reveals different patterns of task engagement across modules. We evaluated 30 intact networks (1600 training updates) with frozen weights. For each module, the neural proxy was mean squared hidden-state activity,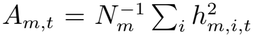. We convolved this signal with a normalized double-gamma hemodynamic kernel (shape 6 minus one-sixth of shape 16, over 32 s), assuming 0.25 s per network step. This produces delayed, overlapping responses to nearby events; it is a hypothetical observation model, not a physiological calibration.

The first three subplots show how much a task variable improves BOLD prediction on held-out sessions beyond its controls. Bars give 100Δ*R*^2^ in percentage points; positive values mean better prediction, and negative values mean worse prediction, not neural suppression. The last two subplots show signed differences between paired experimental conditions, expressed in normal-run reference SDs. Their signs indicate which condition produced the larger response.

#### Reward outcome (first subplot)

We tested whether reward delivery adds information beyond reaching a reward opportunity. The reduced model included opportunity timing, issued and applied motor commands, visual change, blank context, and position harmonics; the full model added delivery versus omission. Both events were aligned to the first observation after crossing, without module-specific lag adjustment. Reward tags were excluded from controls because they encode the tested outcome. The gain measures outcome-related information beyond these controls, without separating receipt from surprise. BG receives the reward tag directly.

#### Wheel velocity update (second subplot)

We tested whether movement-change magnitude adds information beyond movement level and direction. Realized velocity was the change in cumulative traveled distance, *v*_*t*_ = *d*_*t*_ *− d*_*t−*1_; the tested variable was | *v*_*t*_ *− v*_*t−*1_ |. Full and reduced models differed only in this variable. Controls included velocity level and signed change, motor commands, delivered reward and BG reward tags, blank context, position harmonics, visual features and their changes, BG reward expectation and its changes, and visual/forecast summaries including VIS forecast error. Thus the contrast concerns absolute velocity change beyond other movement and sensory signals.

#### Reward proximity (third subplot)

We tested whether forward distance to the next reward site, (75 *− x*_*t*_) mod 120, improves prediction beyond movement, sensory input, and position harmonics. Controls followed the velocity analysis, retaining both velocity-change measures, omitting VIS forecast error, and adding command changes and reward-opportunity timing. The full model added reward distance. Because distance is derived from position, the gain does not establish reward-specific information independent of position, or show that BOLD increases as reward approaches. All task analyses used position sine/cosine harmonics 1–4 and a common environmental clock.

#### Landmark insertion (fourth subplot)

We asked whether an unexpected landmark elicits different BOLD responses across modules by comparing insertion runs with matched unchanged runs. Each network supplied 512 paired 320-step sessions. On a random 20% of first passes, an extra B landmark was inserted at 50 cm alongside the familiar A landmark. Paired runs shared initial conditions, gain, noise, and opportunity-indexed reward draws, but the network controlled its movement freely. We aligned responses to the first altered visual frame reaching VIS after the three-step sensory delay; the scene first differed just after 40 cm because the visual code represents the nearest landmark of each identity. We averaged the paired BOLD difference over 4–12 s after arrival, then across sessions within each network. Positive values indicate a larger response during insertion. The contrast includes altered sensory input and subsequent behavioral effects, so it does not isolate surprise alone.

#### Landmark context (fifth subplot)

We asked whether different preceding landmark sequences lead to different BOLD responses across modules when the network subsequently encounters the same landmark, comparing familiar and altered histories under matched movement and current visual input. The displayed contrast was familiar minus altered context. Familiar runs presented A at 10 cm, B at 30 cm, and target A at 50 cm. On a random 20% of first passes, the first two identities were swapped until 35 cm, where the original scene was restored. Commands and trajectories from familiar runs were replayed in both conditions, matching movement, efference copies, gain, noise, and reward draws while allowing hidden states to evolve. Each network supplied 512 paired 320-step sessions.

We averaged the full BOLD difference over 4–12 s after target crossing plus sensory delay. Visual inputs had already matched for 2.25–10.25 s before this alignment, but the full response retains carryover from the swapped sequence and its restoration. It therefore measures effects of sensory history under subsequently matched input, not a response isolated to the target.

#### Scaling and fitting

For each network, we used 512 sessions to fit the task-regression models and 1,024 independent sessions to test them. Each session lasted 180 steps; we analyzed steps 20–179 to exclude the initial period. We subtracted each signal’s mean within this window so that the analysis focused on changes during a session rather than differences in average activity between sessions.

We then passed both the neural proxies and task predictors through the hemodynamic filter to represent their delayed, temporally smoothed contributions to BOLD. Before filtering, we added 16 s of zero deviation before the task and 32 s after it, allowing the filtered response to extend beyond the task window. We sampled the resulting signals once per second, removed each full run’s mean and linear trend, and divided each channel by its fitting-set standard deviation across the 40 task samples. The same scaling was applied to test data. This expressed signals in comparable units of task-related variation, without assigning them an absolute physiological BOLD amplitude.

To model imperfect observation, we added temporally correlated noise to the BOLD responses, but not to the predictors, and removed the mean and linear trend again. The noise followed a stationary AR(1) process with coefficient 0.4 and standard deviation 0.5 before this final detrending. Sessions and noise used separate seed-specific random streams; the two proxies within each module received the same noise realization.

We fitted two ordinary least-squares models: a reduced model containing the control variables and a full model that also included the variable of interest. Fitting and scoring used only the task samples, with no ridge penalty or additional intercept. We measured how much the added variable improved prediction in the independent test sessions:

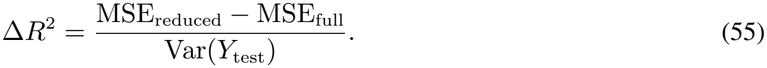

Here, MSE is the mean squared prediction error. A positive value means that adding the variable improved prediction; a negative value means that it worsened prediction. Both errors and the response variance were calculated over held-out task samples, separately for each module and proxy.

For landmark comparisons, we instead filtered complete trajectories at 0.25-s resolution and compared the paired conditions directly, without adding observation noise or removing trends. We expressed these differences relative to the variability of normal-run responses. To calculate that reference standard deviation, we centered normal-run activity using steps 20–179, set earlier deviations to zero, filtered the signal, and measured its standard deviation across sessions and steps 20–179.

#### Uncertainty and significance

We first averaged the sessions from each network, then combined the results with equal weight for all 30 networks. To show uncertainty across networks, we repeatedly sampled networks with replacement and recalculated the mean. Error bars show the resulting 95% bootstrap intervals from 10,000 resamples. These intervals describe uncertainty for each plotted effect separately.

For task variables, we compared the observed improvement in prediction with a shuffled-data reference, shown by the black diamonds. This reference asks how much improvement could arise after disrupting the relationship of interest while retaining the effects of the control variables and the temporal structure within each session. We used 200 Freedman–Lane residual permutations per network and variable (Winkler et al., 2014). We first fitted the controls, shuffled the remaining response time courses between sessions, and added them back to the control-based predictions. We then refitted and tested the models on these shuffled responses. Fitting and test sessions were shuffled separately; predictors stayed fixed, and all module and proxy responses were shuffled together. Fits to test-session controls were used only to construct this reference, not to train the models evaluated on the original data.

We tested whether the observed task-prediction gain exceeded the shuffled reference consistently across networks, using a one-sided *t* test on their difference. This procedure assumes that the residual time courses can reasonably be exchanged between sessions. Restricting shuffles by movement gain and checking the first and last 100 permutations left the significance classifications unchanged, but did not establish that assumption. For landmark experiments, we used two-sided *t* tests to ask whether the paired response difference was consistently above or below zero across networks.

Because we tested multiple effects, we applied Benjamini–Hochberg correction to control the false discovery rate at 5%. Asterisks mark significant positive effects; daggers mark significant negative landmark differences (*q <* 0.05). Negative task gains receive no dagger.

These tests ask whether an effect is present within a module, not whether two modules differ. A significant effect in one module and a nonsignificant effect in another does not establish a difference between them. Direct comparisons instead pair the two modules’ measurements within each network; Figures 16–16 report these comparisons and the individual-network results.

#### Hidden-state-updating proxy (Figure 6c)

We repeated the same five contrasts with mean squared hidden-state change, 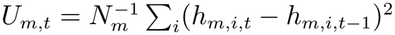, calculated before startup exclusion. A module can sustain large activity with little updating, or change its pattern without increasing its magnitude. Comparing rows therefore asks how task-engagement profiles depend on the assumed neural source of BOLD. Networks, sessions, controls, and tests were matched; each proxy was filtered and scaled separately.

## Code availability

The code for model training, evaluation, and figure generation is maintained at https://github.com/asneha213/DC2. The README’s figure pipelines section lists the scripts and execution order for each figure.

## AI disclosure

GPT-6 Astra has been extensively used as a copilot in several stages of the manuscript: brainstorming, architecture design, code building, figures, writing, and literature review. Opus 5.5 was used for code review and internal revisions of the manuscript.

## Acknowledgments

We thank the CNL lab for their feedback on the study and for brainstorming names for our framework. We also thank the scientific community on bluesky and the NeurIPS 2025 workshop on the Data on the Brain & Mind for spirited discussions that made us think deeply about modularity in the brain. This research was supported by NIH Director’s Pioneer Award 1DP1NS149613-01.

## Appendix Two-module sensorimotor system

### Figure 2: Appendix: Training, validation, and learning curves

#### Results 2.2 · Methods

*This section records the training schedule, checkpoint selection, and learning curves used for training on the sensorimotor task and its controls*.

#### Optimization, validation, and checkpoint selection

**Table 1:** Training, validation, and checkpoint reuse for the tracking models.

| **Setting** | **Value or procedure** |
|---|---|
| **Optimization and training schedule** |  |
| Training schedule | 2,200 updates per seed, with ten seeds per condition for the performance comparison in Figure 2d,e. |
| Rollout per update | 48 complete episodes of 128 steps each. |
| Optimizers | Sensory and motor learning proceed concurrently using separate Adam optimizers, each with learning rate 3 × 10<sup>−4</sup>. |
| Sensory learning | One Adam step per update; local loss weight 0.6. The prediction loss trains the sensory GRU and its linear output head. |
| Gradient separation | Communicated predictions are detached, so motor PPO gradients do not update the sensory module. |
| Motor learning | Recurrent proximal policy optimization (PPO), using 32-step sequences initialized from stored rollout hidden states. Gradients are computed within each sequence. |
| Minibatches and epochs | 24 sequences per minibatch; four PPO epochs per rollout. |
| Return estimation | Discount factor *γ* = 0.985; generalized advantage estimation parameter *λ*<sub>GAE</sub> = 0.95. |
| PPO objective | Clipping parameter 0.2; value-loss coefficient 0.5; entropy coefficient 0.002. |
| Policy initialization | Initial policy log standard deviation: −0.55. |
| Gradient clipping | Maximum gradient norm: 1. |
| **Validation, checkpoint selection, and reuse** |  |
| Validation schedule | Every 25 updates, using 120 fixed held-out episodes per seed. |
| Validation policy | Deterministic nominal commands, with task perturbations and process noise retained. |
| Checkpoint selection | For each seed, select the checkpoint with the lowest validation mean absolute tracking error over the entire training run. |
| Representation analyses | Figure 3 uses the same validation-selected checkpoints as the performance comparison. |
| Acute EC ablation | Figure 2f uses the same ten selected predictive-with-EC checkpoints, without retraining. |

#### Training cohort

All five learned conditions used ten training seeds and 2,200 updates per seed. All seeds were included, without selection by performance. Conditions with a sensory network used one sensory Adam step and 32 motor Adam steps per update; the raw delayed-state baseline had no sensory optimizer. The representation analyses in Figure 3 used the same validation-selected checkpoints as the performance comparisons. Efference-copy ablation used the ten predictive-with-EC checkpoints without retraining.

#### Training duration and learning curves

The tracking comparison uses ten training seeds for every learned condition, with 2,200 updates per seed. All ten seeds are shown regardless of performance. Curves retain every scheduled validation measurement rather than a running minimum; the selected performance checkpoints in Figure 2d,e minimize validation MAE over the entire run. The local-loss curves measure each condition’s own sensory objective and should not be interpreted as a common predictive-accuracy score across prediction and reconstruction. Raw delayed-state communication has no sensory network or local loss. The learning curves describe optimization progress; they do not establish convergence.

**Figure 2:**
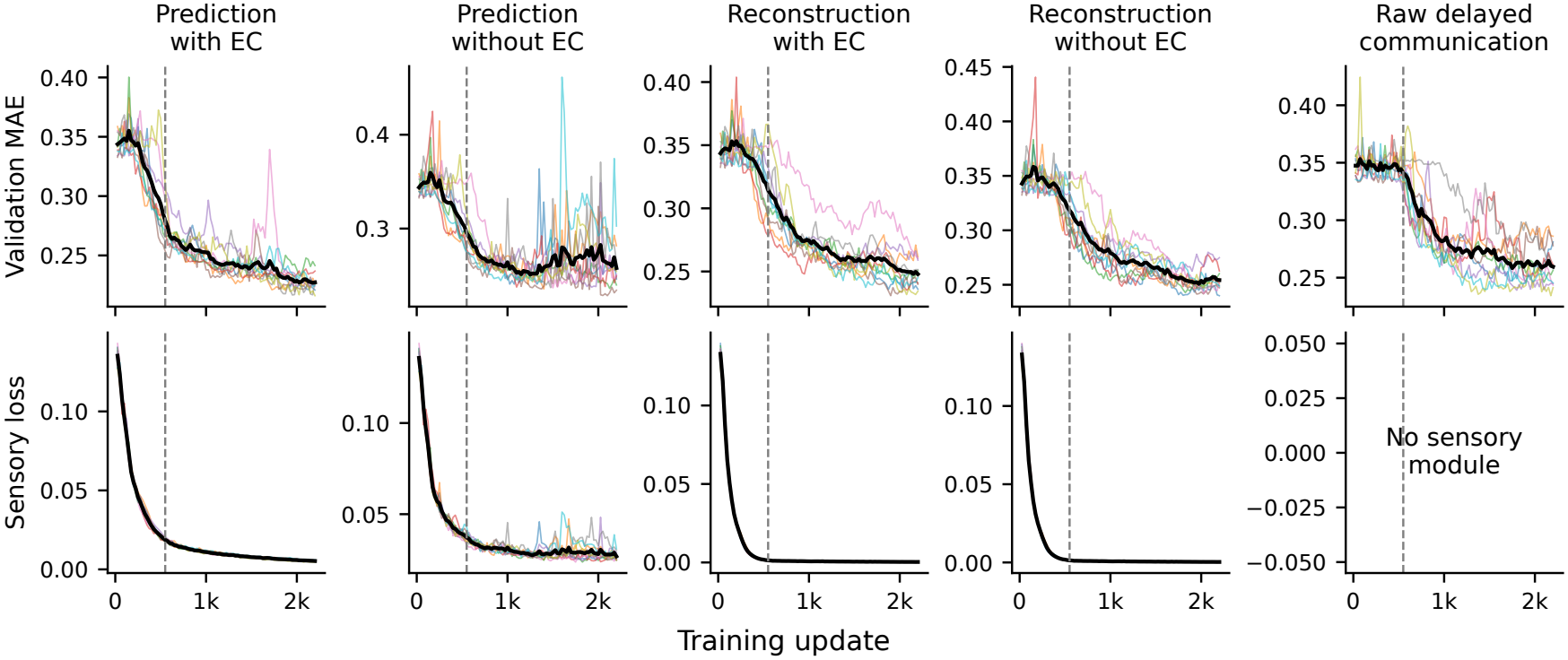
Appendix: Learning curves for the tracking models. Top: validation MAE for the five learned conditions. Bottom: sensory training loss, where applicable. Colored lines show the same ten training seeds within each condition; black lines show their arithmetic mean. The dashed vertical line marks update 550. Validation used 120 fixed episodes per seed, every 25 updates. Vertical scales differ across panels. These curves use validation and training data; held-out performance is reported separately in Figure 2d,e. Training and cohort methods are detailed in Appendix Optimization, validation, and checkpoint selection and Appendix Training cohort.

### Figure 2c: Appendix: Choosing and validating the sensorimotor tracking task

#### Results 2.2 · Methods

*Why we designed this task*. We wanted to test whether a network could use delayed sensory observations together with recent motor commands to estimate the current physical state. If the state changes very slowly, an old observation can already be a good estimate of the present. Accurate current-state decoding would then provide little evidence that the network had compensated for delays. We therefore sought a task in which delayed observations alone left room for improvement, while command history supplied useful information about how the state had changed. The task also needed to remain physically controllable, without relying on frequent command clipping or saturation.

##### How we tested candidate settings

We selected task parameters using a fixed, untrained diagnostic controller,

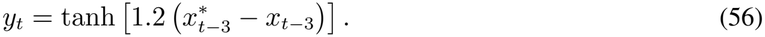

This controller responds to the tracking error visible through delayed observations. It allowed us to compare candidate tasks before training the neural models, rather than selecting a task based on their eventual performance or representations.

**Figure 2b:**
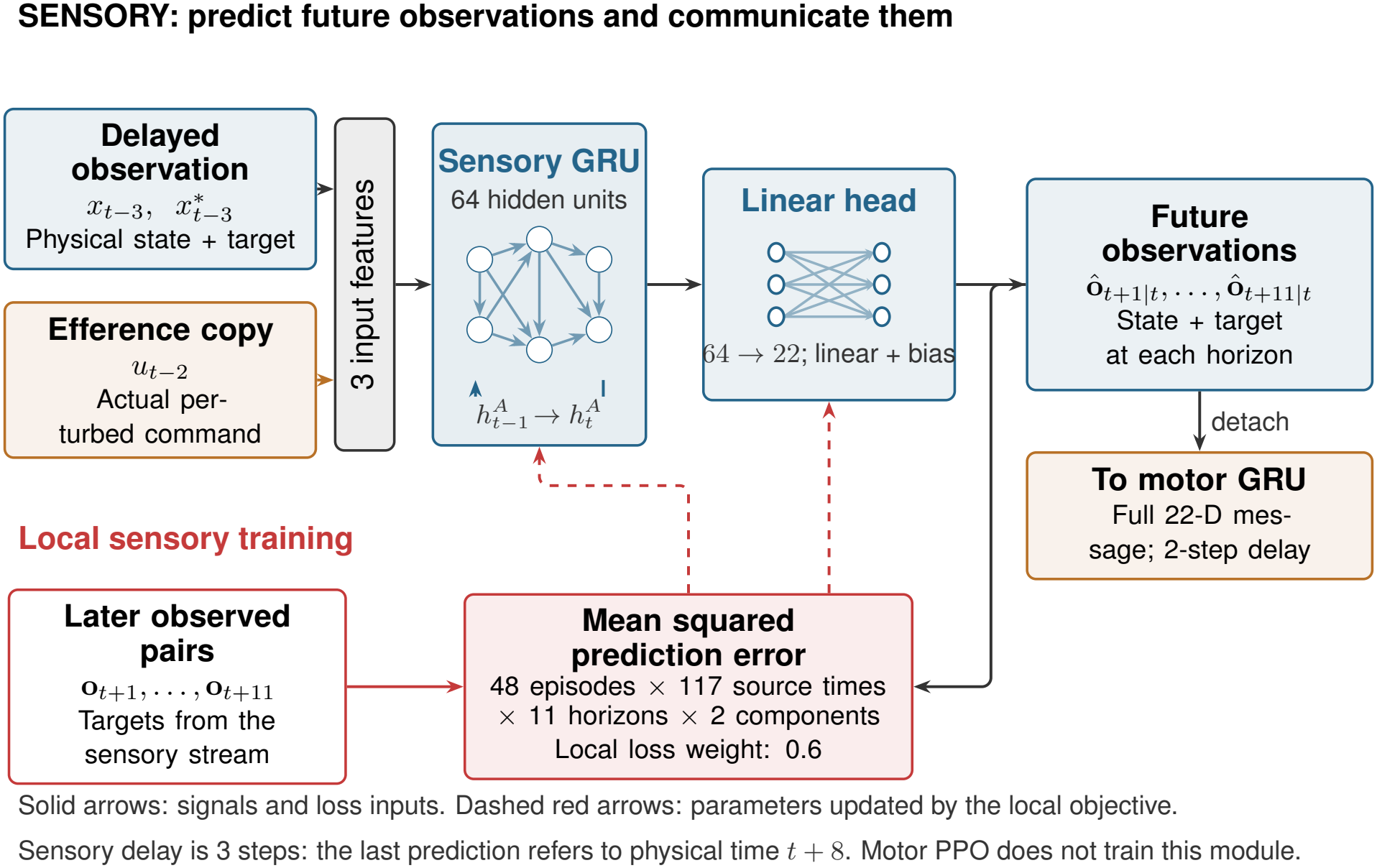
Appendix: Sensory module architecture, communication, and training. The predictive sensory module combines delayed state and target observations with a scalar copy of the actual issued command. A linear head produces 11 future sensory pairs, which serve both as local predictions and as the message to the motor module. Mean squared error against subsequently observed sensory pairs trains the sensory GRU and prediction head. Motor gradients stop at the communicated message. Recurrent populations are schematic. *Results 2.2 · Methods*.

Our first sweep varied state persistence, *a ∈*{0.5, 0.7, 0.9}, and additive command-perturbation amplitude, {0, 0.25, 0.5} , alongside an original-task reference. These candidates failed the initial acceptance criteria: commands were clipped too often, or adding command history did not improve state estimation enough. We therefore changed how perturbations were applied. Instead of adding a perturbation that could push a command outside its allowed range, we mixed the nominal command with a randomly chosen *−*1 or +1 command. The mixing weight *λ* controls the perturbation strength while keeping commands within [*−*1, 1].

The second sweep tested *a ∈{*0.5, 0.7, 0.9} and *λ ∈{*0, 0.25, 0.5, 0.75} , with perturbation probability fixed at 0.25. Each setting was tested in five independent cohorts of 1,536 episodes. We used ridge regression to estimate the current state from 21 consecutive available sensory observations, then repeated the fit with the corresponding available efference-copy history added. Evaluation used held-out episodes. One time point, sampled uniformly from steps 40–107, was used per episode, so the decoding dataset did not contain repeated samples from the same trajectory. This sampling choice did not remove correlations among task variables.

##### What a suitable task had to satisfy

Before the second sweep, we specified thresholds on cohort-averaged diagnostics. To limit the delayed-state shortcut, absolute current–delayed state correlation had to be at most 0.8 and sensory-history decoding *R*^2^ at most 0.9. Adding command history had to improve *R*^2^ by at least 0.1. To avoid nearly constant states or excessive boundary effects, state standard deviation had to be at least 0.1, command clipping at most 5% of steps, and command saturation (|*u*_*t*_| *≥* 0.95) at most 10%. Reconstruction using the known dynamics had to achieve *R*^2^ *≥* 0.9. Finally, a noise-free actuator-authority check had to find no more than 1% of reference transitions unreachable. This last check assessed physical feasibility, not whether a delayed controller would track successfully. Among settings that passed, we chose the smallest perturbation amplitude and then the highest persistence.

**Figure 2b:**
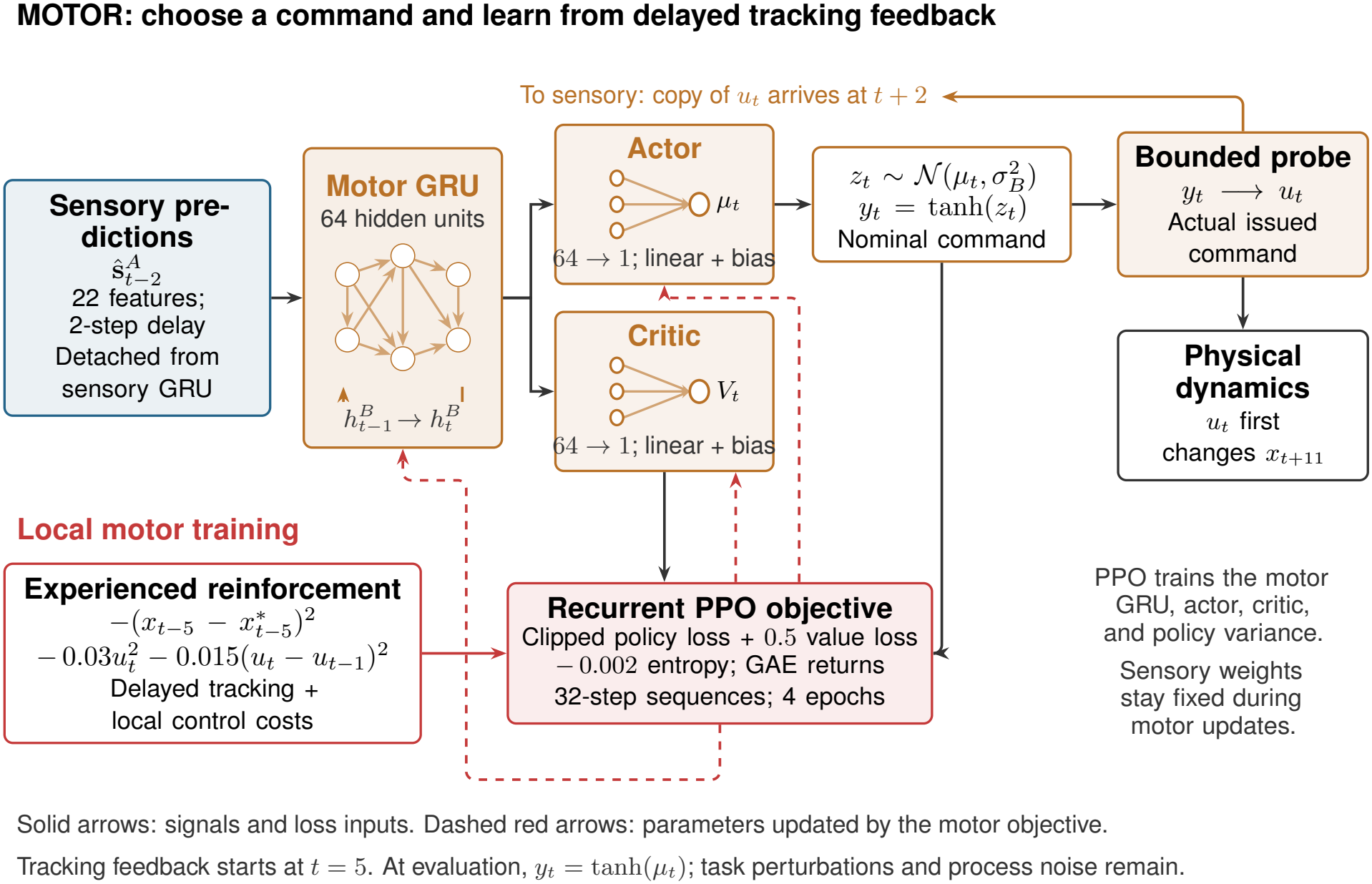
Appendix: Motor module architecture, action generation, and training. The predictive motor module receives the delayed 22-dimensional sensory prediction vector. Linear actor and critic heads produce the nominal policy mean and value estimate. The task perturbs the nominal command before physical execution and efference-copy transmission. Recurrent PPO trains the motor parameters using delayed sensory tracking feedback and local costs on actual issued commands. All neural conditions use a single-action motor with no future-command auxiliary head or loss. The matched conditions use 22-dimensional motor inputs (Table 2); raw delayed-state communication uses two-dimensional inputs. *Results 2.2 · Methods*.

##### What we selected and checked independently

The selected setting was *a* = 0.5 and *λ* = 0.5. We confirmed it in five fresh cohorts of 1,536 episodes each. Mean current–delayed state correlation was 0.653. Sensory-history decoding achieved *R*^2^ = 0.855; adding available command history raised it to 0.996, an improvement of 0.141. Known-dynamics reconstruction achieved *R*^2^ = 0.998. No commands were clipped, and approximately 1.27% were saturated. These measurements describe the diagnostic controller, not the subsequently trained neural policies.

The final task used 128-step episodes, independent Gaussian process noise with standard deviation 0.025, and noise-free steady-state authority 1.2. The moving target combined three sinusoids with episode-specific amplitudes and phases. Sensory, actuation, and bidirectional communication delays were three, ten, and two steps, respectively. After the first 20 steps, each command was independently perturbed with probability 0.25 using the equal-weight mixture (*λ* = 0.5). Efference copies reported the actual issued command, including perturbations. These settings were shared across learned conditions and reference controllers.

##### What this task selection establishes

This was adaptive task development followed by independent validation, not a preregistered selection procedure. The thresholds were engineering choices intended to make state estimation informative. Because usefulness of command history was an explicit design criterion, an advantage over a model without efference copy does not by itself establish a benefit of predictive training; that requires the matched prediction–reconstruction comparison. The task reduces the delayed-state shortcut without eliminating temporal correlation, and the correlations can change when learned policies control the system.

### Figure 2d,e: Appendix: Matched comparison conditions

#### Results 2.2 · Methods

We designed the comparison to separate two possible benefits: learning to predict future sensory inputs and receiving a copy of the motor command. We therefore trained four conditions, combining prediction or reconstruction with efference copy (EC) present or absent (Table 2). Prediction trains the sensory module to estimate what it will observe next; reconstruction trains it to reproduce what it currently observes. Because observations are delayed, reconstruction does not provide the current physical state. The raw delayed-state model provides a fifth learned comparison, while the inverse and zero-command controllers provide fixed references, as described in Methods.

To make the four-condition comparison fair, all four used the same architecture, message width, training schedule, and checkpoint-selection procedure. Each had three sensory input slots, a 64-unit sensory GRU, a 22-output linear communication head, and the same 64-unit single-action motor GRU and actor–critic heads: 14,678 sensory and 17,027 motor parameters. With EC present, the third sensory input was the delayed issued command *u*_*t−*2_; with EC absent, it was zero. We retained its input weights and provided no extra missing-input indicator, so parameter counts and initial weights were identical for a given seed. Weights attached to the zero input had no effect.

The two sensory objectives also used the same number of targets and the same training times. Let 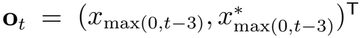 be the delayed state–target pair available at step *t*. Prediction estimates the next eleven observed pairs, whereas reconstruction fills those same eleven output slots with copies of the currently observed pair. For episodes of length *T* = 128, forecast horizon *H* = 11, and *N* = 48 episodes per update, the losses were

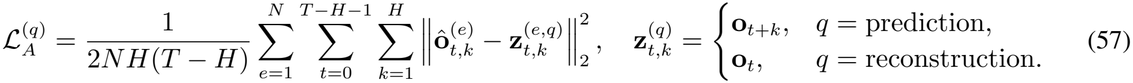

Both objectives therefore supervised 22 scalars at each of 117 source times, with identical averaging and local loss weight 0.6. Each output slot retained its own learned weights, even when reconstruction targets were repeated. Matching message width controls the number of channels, but does not guarantee equal information content or equal representational rank. The raw delayed-state model instead used a two-dimensional message and no sensory GRU, so it was a separate reference rather than part of this factorial comparison.

**Table 2:** Matched factorial conditions for tracking performance. Every cell uses 22 message channels and the same sensory and motor architectures.

| **Condition** | **Local target** | **Third sensory input** |
|---|---|---|
| Prediction + EC | Eleven future observed pairs | *u*<sub>*t*−2</sub> |
| Prediction, no EC | Eleven future observed pairs | Zero |
| Reconstruction + EC | Eleven copies of current observed pair | *u*<sub>*t*−2</sub> |
| Reconstruction, no EC | Eleven copies of current observed pair | Zero |

All five learned conditions used ten seeds trained for 2,200 updates, with settings in Table 1. Every seed was retained. Each model was evaluated at its validation-selected checkpoint; the representation analyses reused these checkpoints. This selection used validation performance, not performance on the test episodes (see Appendix: Optimization, validation, and checkpoint selection).

For testing, each model completed 1,536 fresh episodes: eight batches of 192 episodes per seed. We used deterministic nominal commands *y*_*t*_ = tanh(*µ*_*t*_), while retaining random command probes and process noise. Tracking MAE included all 128 transitions. Matching environment seeds across conditions ensured that comparisons used the same initial states, target trajectories, noise, and probe schedules. The illustrative trajectory likewise used one independently fixed environmental seed shared across conditions; it was not chosen for its tracking performance.

The inverse and zero-command controllers ran on the same 15,360 episodes pooled across the ten environmental groups. These fixed controllers were not trained independently in each group, so the groups were not treated as trained-controller replicates and were excluded from trained-seed error bars.

### Figure 3g: Appendix: Testing whether tracking depends on sensory forecasts

#### Results 2.4 · Methods

The sensory module sends forecasts to help the motor module track a moving target. To test whether the motor module uses this information, we temporarily gave it forecasts from a different episode. The replacement messages were genuine sensory-module outputs, but they described another episode’s state and target. The motor module continued acting in its own environment, so any resulting tracking error measured the behavioral consequence of receiving the wrong forecasts.

##### What we replaced

Starting at step 60, we replaced incoming messages for 1, 5, 10, or 20 consecutive steps. In the partial replacement, we changed only the six longest-range physical-state forecasts (horizons 6–11), retaining the shorter-range forecasts and all target forecasts. In the full replacement, we changed the entire 22-entry message: eleven state forecasts and eleven target forecasts. This let us compare brief and sustained disruptions, and disruption of part versus all of the message.

Each episode received a sequence of messages from one randomly assigned different episode in the same batch. These messages had been recorded during normal communication. We kept the same assignment across replacement types and durations, and matched messages by time: a message arriving at step *t* came from the other episode’s step *t −* 2. The usual two-step communication delay therefore remained unchanged. Once replacement ended, the motor module again received its own episode’s messages.

##### What we held constant

We evaluated all ten trained predictive-with-EC models without changing their weights. Each model completed 1,536 new episodes in eight batches of 192, with normal and altered communication tested from identical initial states, target trajectories, and process noise. Random command probes were disabled in every run, including those supplying replacement messages, to isolate the message intervention. Process noise remained active. The models had been trained with command probes and were not retrained for this evaluation.

The altered runs continued autonomously: each new action changed the physical state and hence the sensory inputs available later. We did not force the controller to follow its original trajectory. Paired motor states were identical just before replacement, and physical trajectories remained identical through step 70; the actuation delay meant that an altered step-60 command could first affect the physical state at step 71. We also checked that replacing messages with their own original values reproduced the original commands and trajectories exactly, for every replacement type and duration in the first batch of each model.

##### How we measured the effect

Tracking error was the mean absolute distance between the physical state and target over steps 71–110. The same 40-step window was used for every condition, beginning when movement could first change and covering the longest replacement’s direct effects plus 20 recovery steps. Higher values than the normal-communication baseline in panel g indicate worse tracking.

We first averaged episode errors within each model, then compared the ten paired altered-minus-normal errors. Pointwise 95% confidence intervals used 20,000 bootstrap resamples of model means, with matching resamples across conditions. Two-sided one-sample *t*-tests (nine degrees of freedom) tested each of the eight replacement-type and duration combinations against zero, with Holm correction across all eight tests. Episodes and time points were not counted as independent trained models.

##### What the comparison tells us

If tracking worsens, the motor module depends on sensory messages that fit its own ongoing episode. The experiment does not isolate the value of prediction over reconstruction: full replacement changes target information as well as state forecasts, and the two replacement types change different amounts of information. The recipient’s responses can also make its trajectory diverge further from the episode supplying the forecasts. The test therefore measures behavioral reliance on appropriate sensory communication, without establishing that forecasts are used optimally or that predictive messages outperform nonpredictive messages.

### Figure 4: Four-module reward-guided navigation system

### Figure 4b: Appendix: Training settings across modules

#### Results 2.5 · Methods: Training · VIS · HPC · BG · MOTOR

The table summarizes shared training settings and module-specific learning rules for sensory (VIS), hippocampal (HPC), basal ganglia (BG), and motor (MOTOR) modules, together with MOTOR architecture and execution details.

**Table 3:**
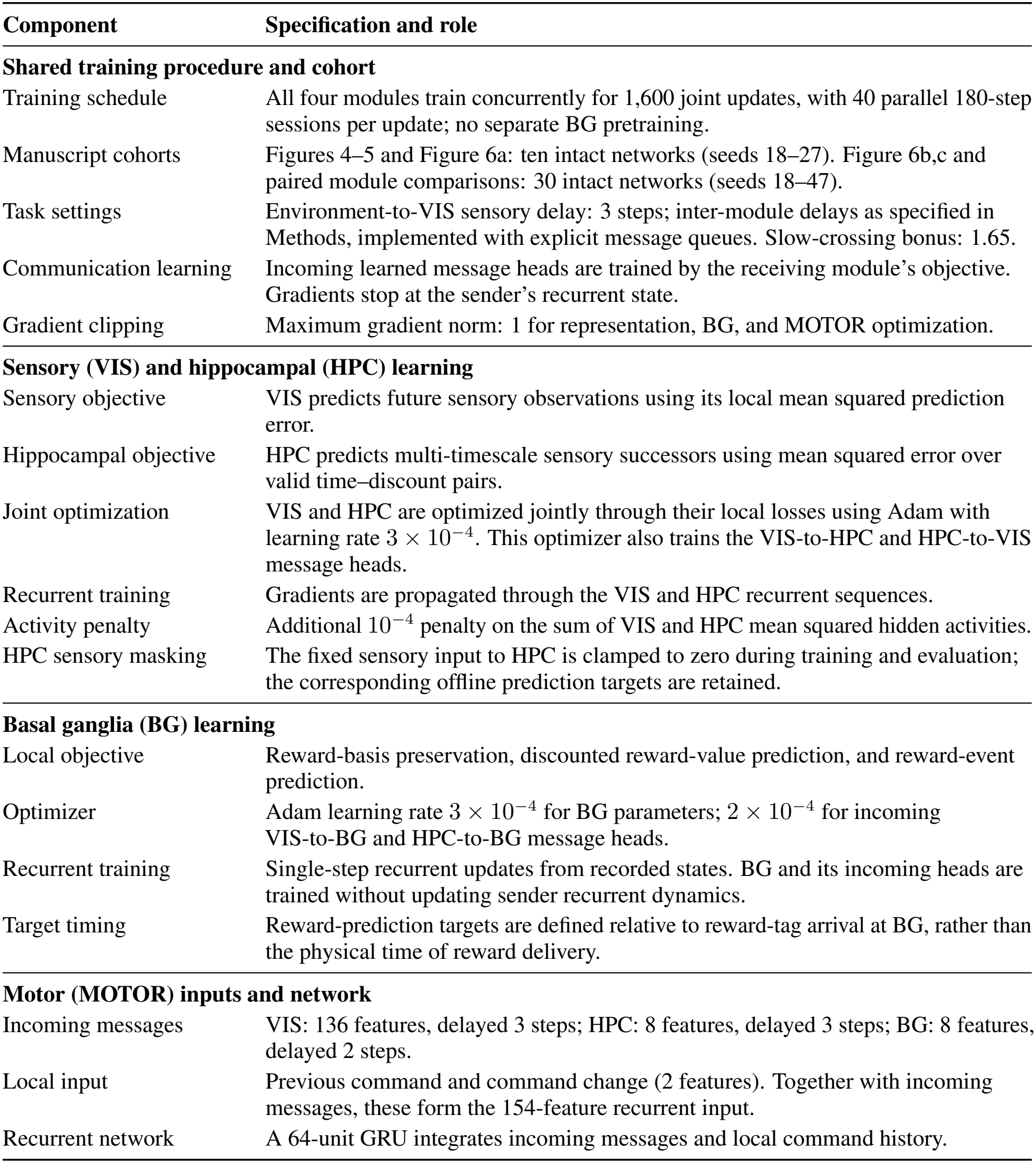
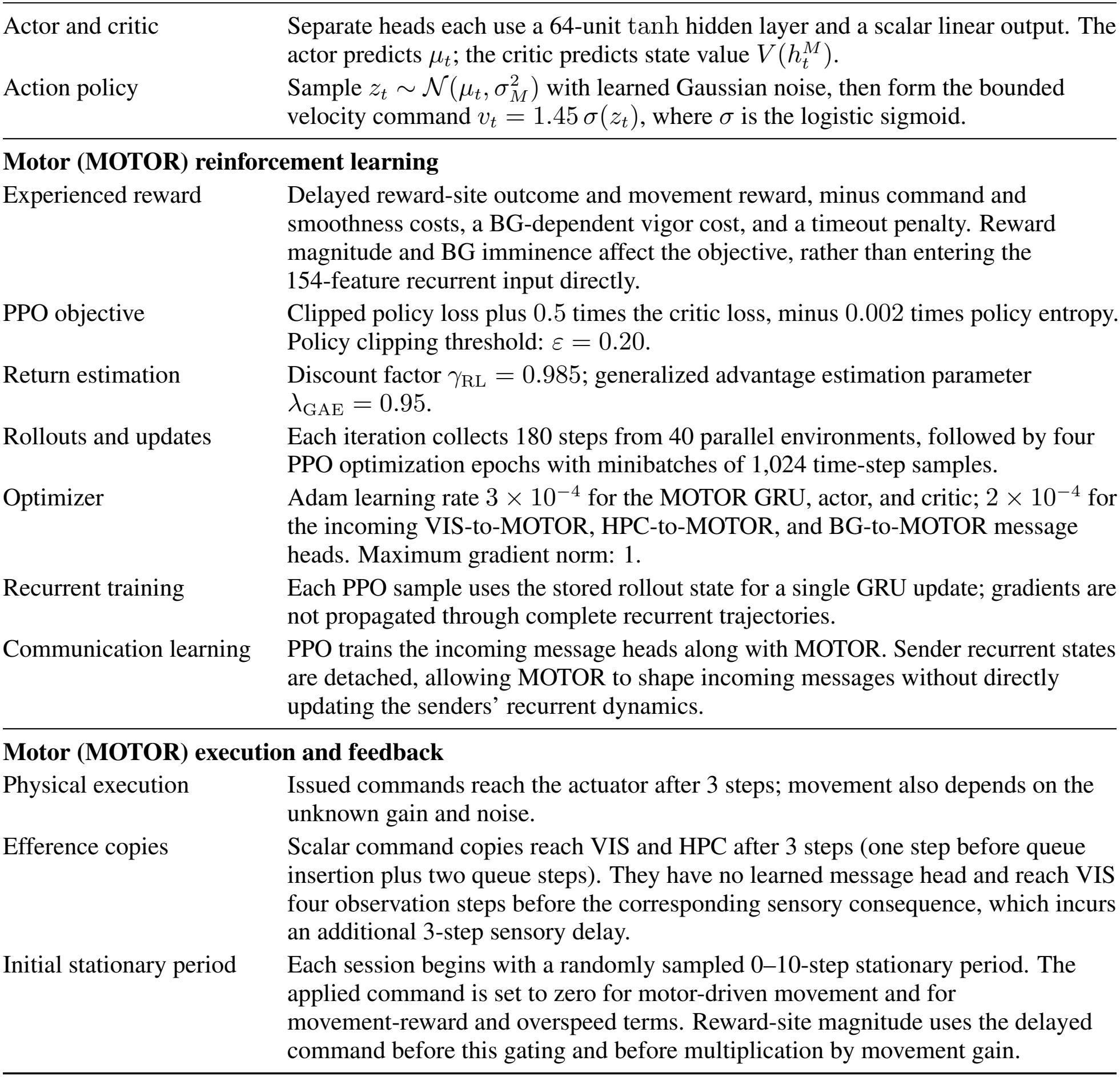
Four-module training, architecture, and execution settings.

| **Component** | **Specification and role** |
|---|---|
| **Shared training procedure and cohort** |  |
| Training schedule | All four modules train concurrently for 1,600 joint updates, with 40 parallel 180-step sessions per update; no separate BG pretraining. |
| Manuscript cohorts | Figures 4–5 and Figure 6a: ten intact networks (seeds 18–27). Figure 6b,c and paired module comparisons: 30 intact networks (seeds 18–47). |
| Task settings | Environment-to-VIS sensory delay: 3 steps; inter-module delays as specified in Methods, implemented with explicit message queues. Slow-crossing bonus: 1.65. |
| Communication learning | Incoming learned message heads are trained by the receiving module’s objective. Gradients stop at the sender’s recurrent state. |
| Gradient clipping | Maximum gradient norm: 1 for representation, BG, and MOTOR optimization. |
| **Sensory (VIS) and hippocampal (HPC) learning** |  |
| Sensory objective | VIS predicts future sensory observations using its local mean squared prediction error. |
| Hippocampal objective | HPC predicts multi-timescale sensory successors using mean squared error over valid time–discount pairs. |
| Joint optimization | VIS and HPC are optimized jointly through their local losses using Adam with learning rate 3 × 10<sup>−4</sup>. This optimizer also trains the VIS-to-HPC and HPC-to-VIS message heads. |
| Recurrent training | Gradients are propagated through the VIS and HPC recurrent sequences. |
| Activity penalty | Additional 10<sup>−4</sup> penalty on the sum of VIS and HPC mean squared hidden activities. |
| HPC sensory masking | The fixed sensory input to HPC is clamped to zero during training and evaluation; the corresponding offline prediction targets are retained. |
| **Basal ganglia (BG) learning** |  |
| Local objective | Reward-basis preservation, discounted reward-value prediction, and reward-event prediction. |
| Optimizer | Adam learning rate 3 × 10<sup>−4</sup> for BG parameters; 2 × 10<sup>−4</sup> for incoming VIS-to-BG and HPC-to-BG message heads. |
| Recurrent training | Single-step recurrent updates from recorded states. BG and its incoming heads are trained without updating sender recurrent dynamics. |
| Target timing | Reward-prediction targets are defined relative to reward-tag arrival at BG, rather than the physical time of reward delivery. |
| **Motor (MOTOR) inputs and network** |  |
| Incoming messages | VIS: 136 features, delayed 3 steps; HPC: 8 features, delayed 3 steps; BG: 8 features, delayed 2 steps. |
| Local input | Previous command and command change (2 features). Together with incoming messages, these form the 154-feature recurrent input. |
| Recurrent network | A 64-unit GRU integrates incoming messages and local command history. |
| Actor and critic | Separate heads each use a 64-unit tanh hidden layer and a scalar linear output. The actor predicts *μ*<sub>*t*</sub>; the critic predicts state value *V*(*h*<sub>*t*</sub><sup>*M*</sup>). |
| Action policy | Sample *z*<sub>*t*</sub> ∼ 𝒩(*μ*<sub>*t*</sub>, *σ*<sub>*M*</sub><sup>2</sup>) with learned Gaussian noise, then form the bounded velocity command *v*<sub>*t*</sub> = 1.45 *σ*(*z*<sub>*t*</sub>), where *σ* is the logistic sigmoid. |
| **Motor (MOTOR) reinforcement learning** |  |
| Experienced reward | Delayed reward-site outcome and movement reward, minus command and smoothness costs, a BG-dependent vigor cost, and a timeout penalty. Reward magnitude and BG imminence affect the objective, rather than entering the 154-feature recurrent input directly. |
| PPO objective | Clipped policy loss plus 0.5 times the critic loss, minus 0.002 times policy entropy. Policy clipping threshold: *ε* = 0.20. |
| Return estimation | Discount factor *γ*<sub>RL</sub> = 0.985; generalized advantage estimation parameter *λ*<sub>GAE</sub> = 0.95. |
| Rollouts and updates | Each iteration collects 180 steps from 40 parallel environments, followed by four PPO optimization epochs with minibatches of 1,024 time-step samples. |
| Optimizer | Adam learning rate 3 × 10<sup>−4</sup> for the MOTOR GRU, actor, and critic; 2 × 10<sup>−4</sup> for the incoming VIS-to-MOTOR, HPC-to-MOTOR, and BG-to-MOTOR message heads. Maximum gradient norm: 1. |
| Recurrent training | Each PPO sample uses the stored rollout state for a single GRU update; gradients are not propagated through complete recurrent trajectories. |
| Communication learning | PPO trains the incoming message heads along with MOTOR. Sender recurrent states are detached, allowing MOTOR to shape incoming messages without directly updating the senders’ recurrent dynamics. |
| **Motor (MOTOR) execution and feedback** |  |
| Physical execution | Issued commands reach the actuator after 3 steps; movement also depends on the unknown gain and noise. |
| Efference copies | Scalar command copies reach VIS and HPC after 3 steps (one step before queue insertion plus two queue steps). They have no learned message head and reach VIS four observation steps before the corresponding sensory consequence, which incurs an additional 3-step sensory delay. |
| Initial stationary period | Each session begins with a randomly sampled 0–10-step stationary period. The applied command is set to zero for motor-driven movement and for movement-reward and overspeed terms. Reward-site magnitude uses the delayed command before this gating and before multiplication by movement gain. |

**Figure 4b:**
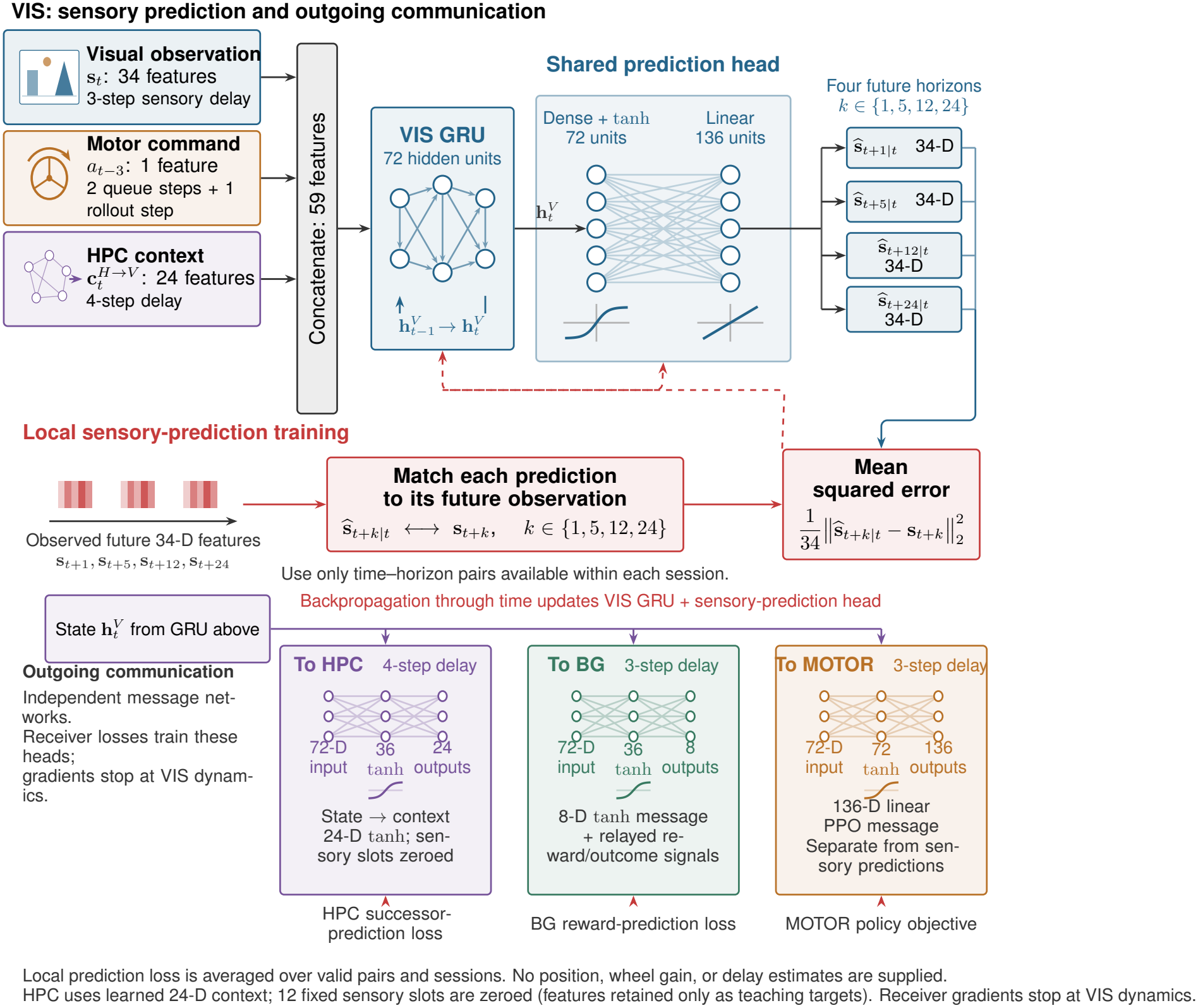
Appendix: Visual module architecture, communication, and training. Three inputs provide 59 features to the 72-unit VIS GRU. Its shared sensory-prediction head predicts 34-dimensional observations at horizons {1, 5, 12, 24} . Independent message networks send information to HPC, BG, and MOTOR. The HPC context head transforms the recurrent state through a 72 *→* 36 *→* 24 network, and appends a fixed 12-dimensional sensory encoding. For the manuscript cohort, those 12 slots are clamped to zero at the HPC input throughout training and evaluation; the encodings serve only as successor teaching targets. The BG and MOTOR heads use 72 *→* 36 *→* 8 and 72*→* 72*→* 136 transformations, respectively. All hidden layers use tanh; HPC and BG message outputs use tanh, while the MOTOR output is linear. Receiver objectives train message heads with gradients stopped at VIS dynamics. Local sensory mean squared error trains the VIS GRU and its prediction head. Illustrations are schematic. *Results 2.5 · Methods*.

**Figure 4b:**
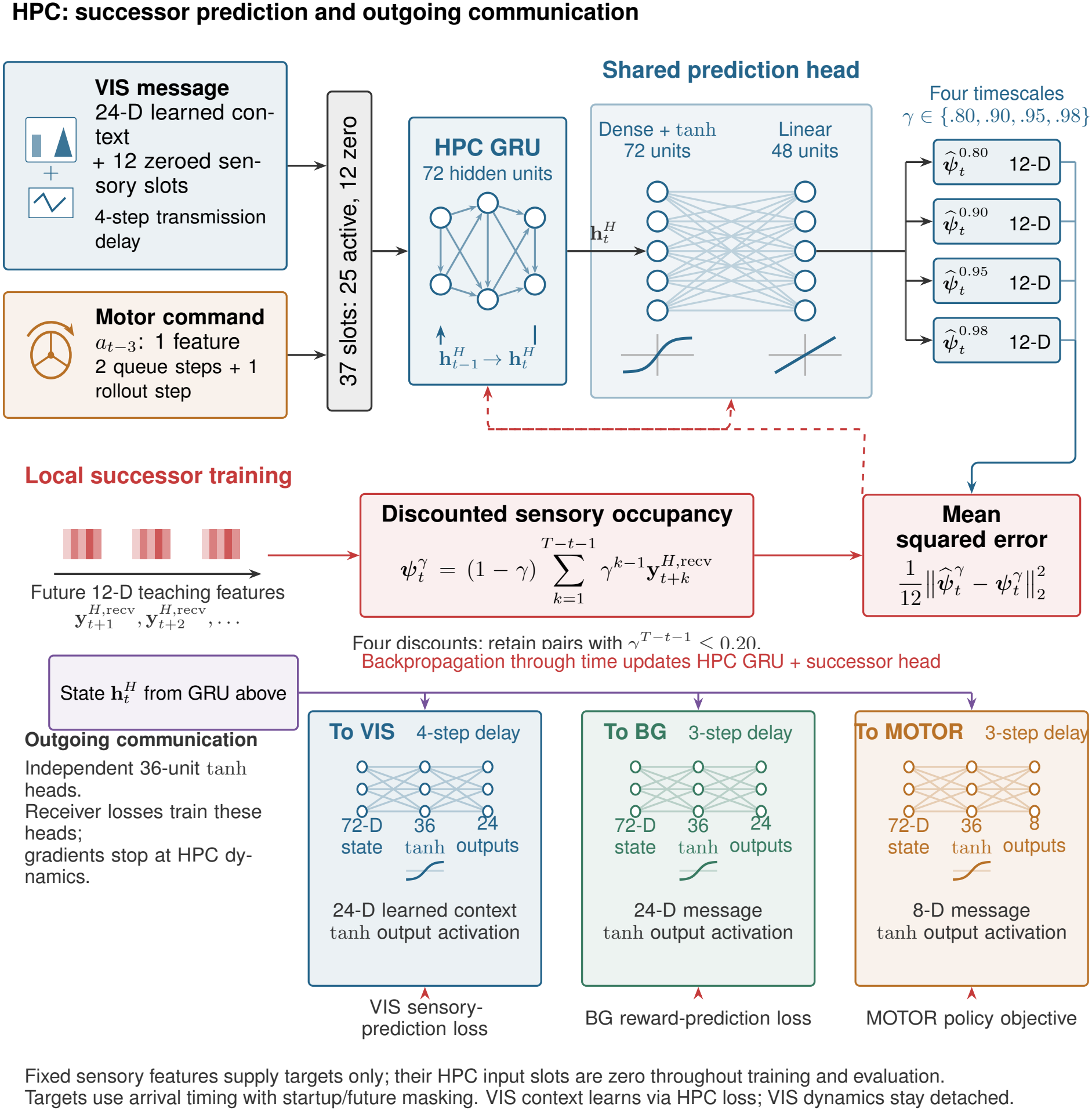
Appendix: Hippocampal architecture, communication, and training. The 72-unit HPC GRU has 37 input slots: 24 delayed learned VIS context features, one delayed motor command, and 12 fixed-sensory slots clamped to zero throughout training and evaluation. A shared successor head predicts 12-dimensional sensory occupancy at discounts {0.80, 0.90, 0.95, 0.98} . Independent communication heads transform the same recurrent state into feedback for VIS and messages for BG and MOTOR; receiver objectives train these heads without updating HPC recurrent dynamics. Local targets are discounted sums of future fixed sensory encodings at their scheduled arrival times, with no delay compensation; these encodings are teaching targets, not recurrent inputs. Mean squared error over valid time–discount pairs trains the HPC GRU and successor head, and also the incoming VIS context head with gradients stopped at VIS dynamics. Illustrations are schematic. *Results 2.5 · Methods*.

**Figure 4b:**
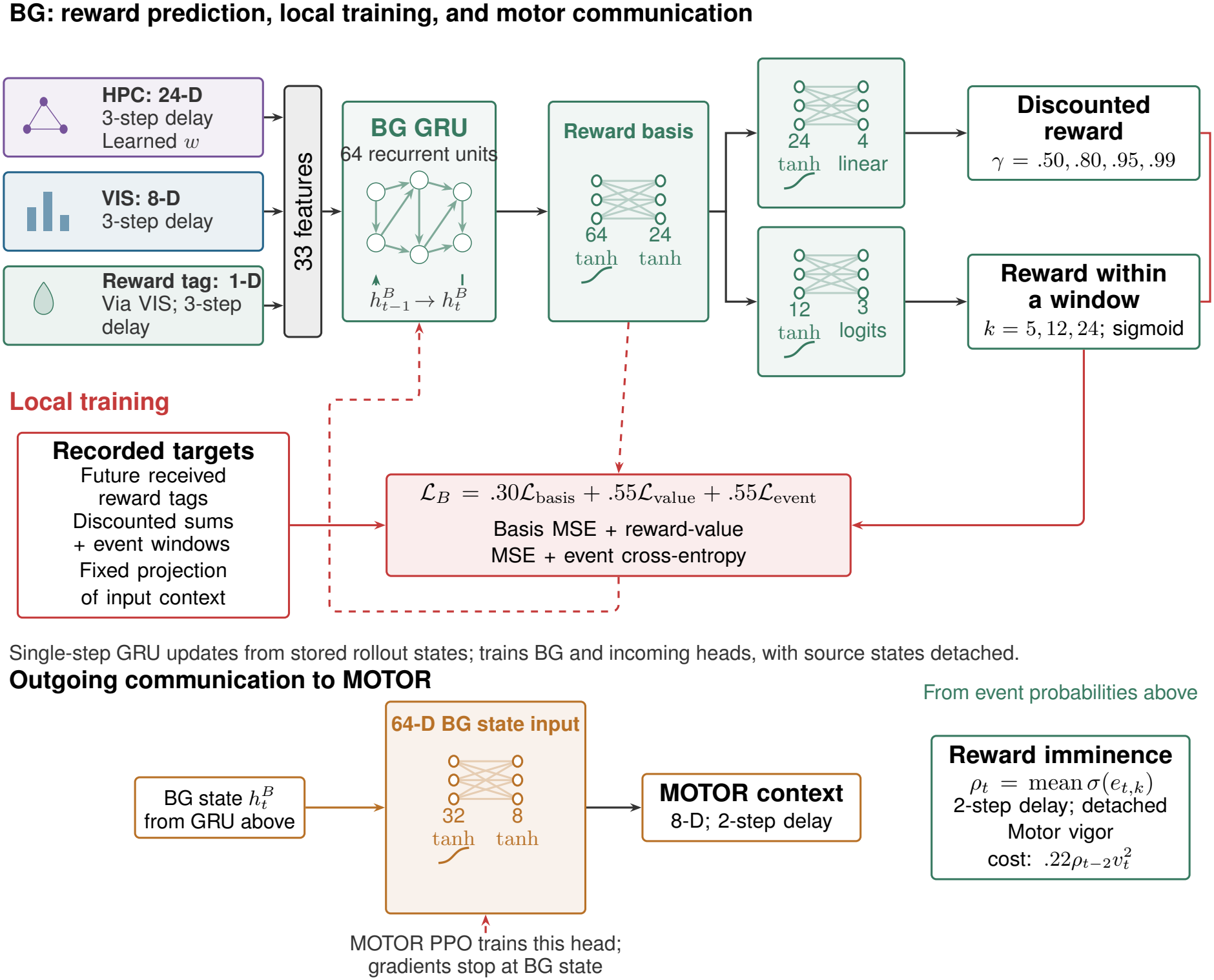
Appendix: Basal ganglia architecture, training, and motor communication. Delayed HPC and VIS messages and a received reward tag enter a 64-unit GRU. A 24-dimensional reward basis supports discounted reward and event-window predictions. Local training combines basis preservation, reward-value MSE, and event cross-entropy using single-step recurrent updates. A separate 64 *→*32 *→*8 message head is trained by MOTOR PPO with BG states detached. Reward imminence separately modulates motor vigor without receiving PPO gradients. Neurons and input icons are schematic. *Results 2.5 · Methods*.

**Figure 4b:**
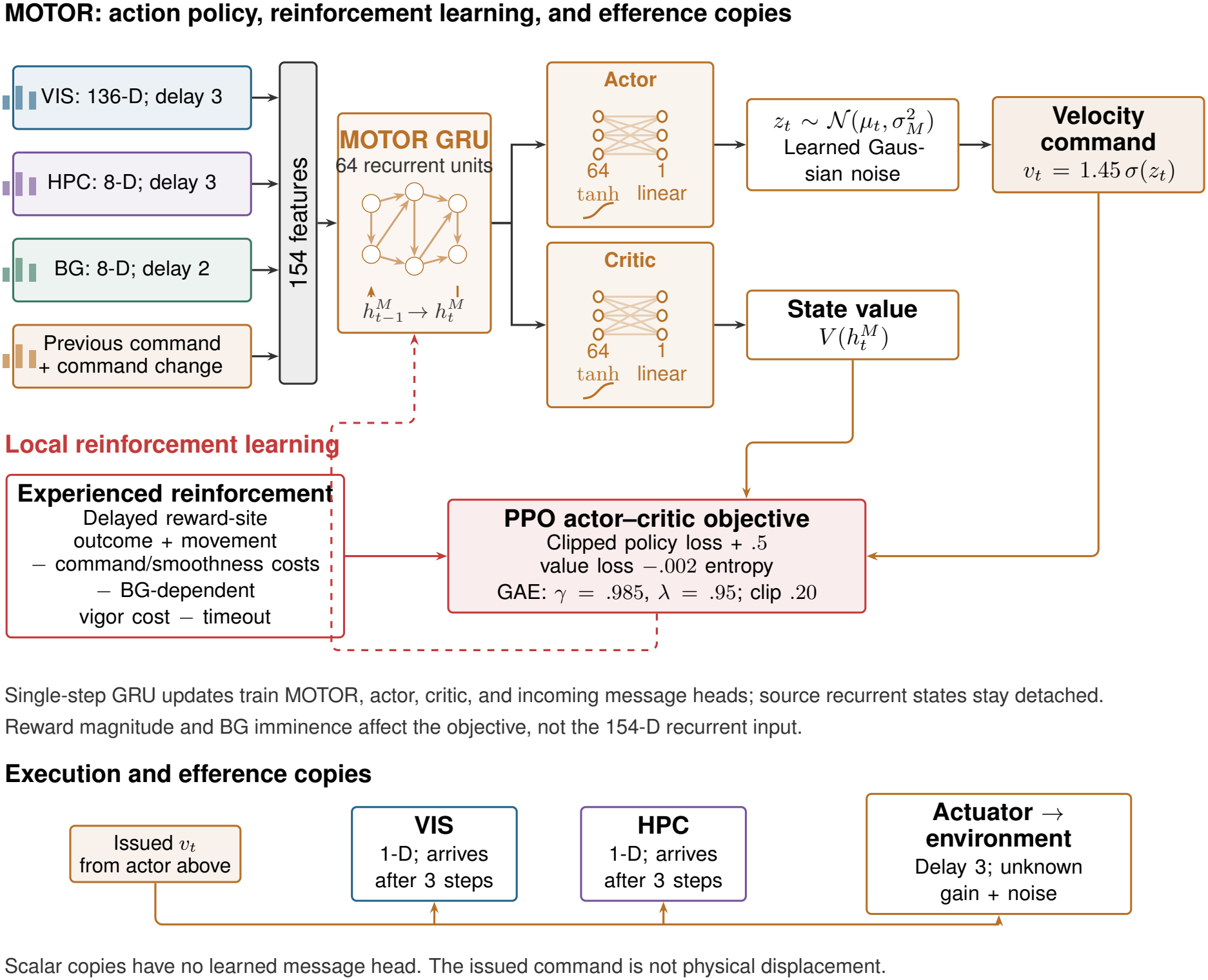
Appendix: Motor architecture, reinforcement learning, and command communication. Delayed messages and local command history enter a 64-unit GRU. Separate actor and critic heads parameterize a bounded Gaussian policy and state value. PPO uses experienced reinforcement and single-step recurrent updates, and also trains incoming message heads with source states detached. Issued scalar commands act after a three-step delay, and their efference copies reach VIS and HPC three steps after issuance (one step before queue insertion plus two queue steps), four observation steps before the corresponding sensory consequence reaches VIS after its additional three-step sensory delay; these copies have no learned message head. Neurons and input icons are schematic. Training settings are summarized in Table 3. *Results 2.5 · Methods*.

### Figure 4d and Figure 5a,e,f: Appendix: Navigation and representations after HPC lesion before training

#### Results 2.5 · Results 2.6 · Methods: Training · Spatial tuning · Population decoding

HPC was silenced from initialization by holding its recurrent state and all outgoing messages, including message-head biases, at zero and disabling its successor-prediction loss. The lesioned networks used the same seeds, training settings, and evaluation and analysis procedures as the intact cohort described in the linked Methods sections. Each lesioned network performed the task autonomously before its population decoders were refitted.

**Figure 4d and Figure 5a,e,f:**
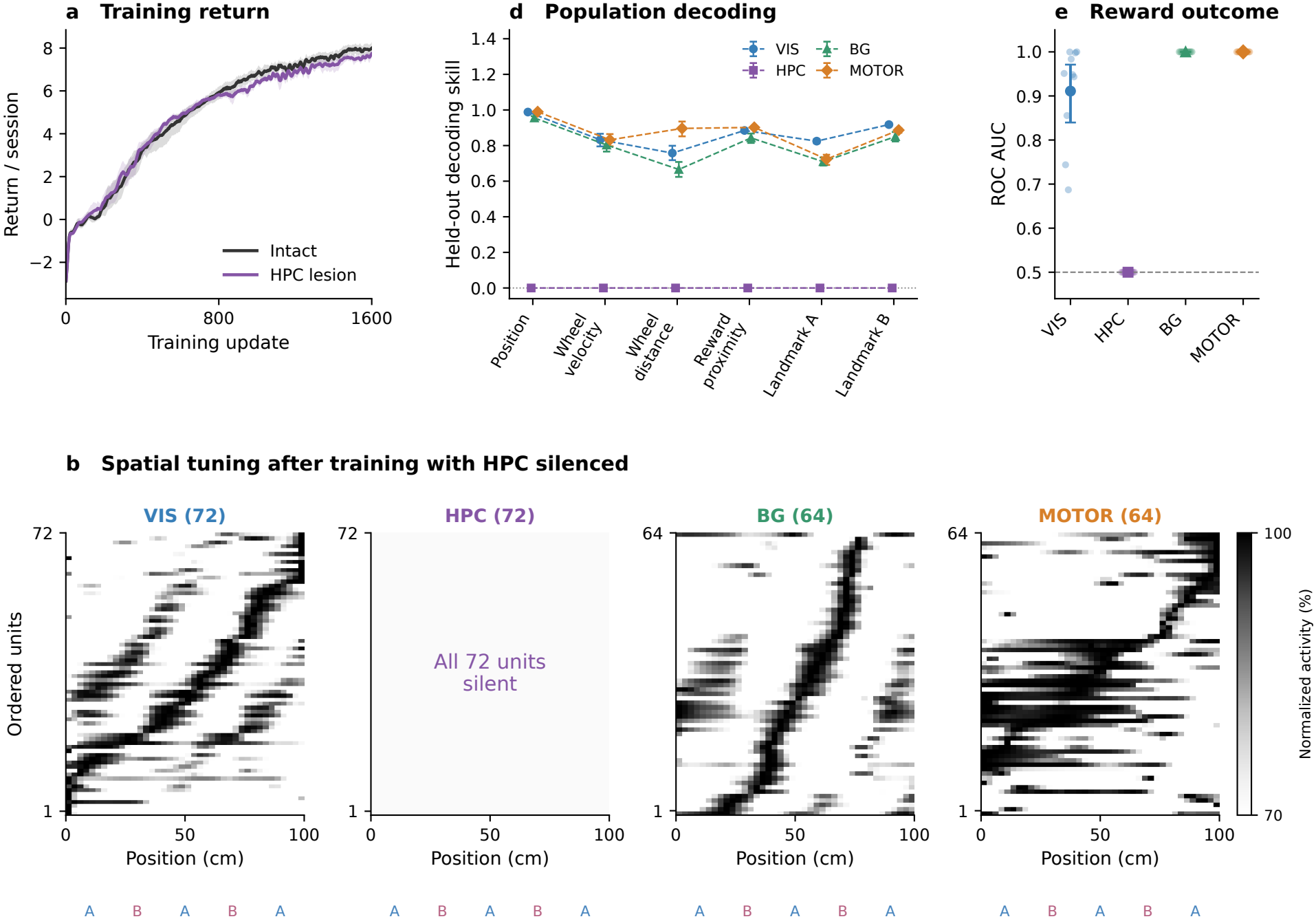
and Figure 5a,e,f: Appendix: Navigation with HPC silenced before training. **(a)** Overlaid training-return curves for intact and pre-training HPC-lesioned networks (ten seeds per condition; 15-update smoothing). Bands show pointwise 95% seed-bootstrap intervals. **(b)** Spatial tuning in the lesioned seed-18 network. Active-module rows are ordered on odd complete laps and displayed on even laps. The HPC panel indicates all 72 units have zero activity; no normalization is applied to that panel. A/B mark landmarks. **(d**,**e)** Lesion versions of Figure 5e,f: population decoding of six navigation variables (d) and delivered-versus-omitted reward decoding (e). Fits use held-out sessions and ten independently trained lesioned networks. HPC has zero decoding skill beyond the time baseline and reward AUC 0.5. Points in e show individual seeds. Error bars show 95% seed-bootstrap intervals. *Appendix methods*

### Figure 6b,c: Appendix: Paired module comparisons

#### Results 2.8 · Methods

##### Do the same task events produce different functional readouts across modules?

###### What we compared and why

Figure 6 asks whether each module’s hypothetical BOLD signal carries a task-related effect. Here, we ask whether that effect differs between modules. For example, a significant reward effect in BG and a nonsignificant effect in MOTOR does not, by itself, show that BG has the larger effect. To test that difference directly, we compared BG and MOTOR within each network, then examined whether the difference was consistent across the 30 independently trained networks (seeds 18–47). We applied the same procedure to every module pair. These comparisons were exploratory and were chosen after inspecting the original results.

For each of the two BOLD proxies, we compared readouts for reward outcome, velocity level, absolute velocity change, reward proximity, landmark insertion, and landmark context. For the four task variables, the readout was the observed improvement in held-out prediction, 100Δ*R*^2^, in percentage points. For the landmark interventions, it was the paired response difference: inserted minus unchanged, or familiar minus altered. Landmark responses were expressed in normal-run BOLD standard-deviation units, using the centered reference scale described in Methods and excluding startup samples before step 20. Thus, each comparison used the same readout and experimental conditions for all four modules within a network.

###### How we tested module differences

We first tested whether VIS, HPC, BG, and MOTOR had different mean readouts for each variable or landmark contrast. A repeated-measures ANOVA treated each network as one subject, with four module measurements. Greenhouse–Geisser correction accommodated unequal variances of the differences between module pairs, giving degrees of freedom 3*ϵ* and 87*ϵ*, where 1*/*3*≤ ϵ ≤*1. Holm correction accounted for the 12 overall tests: six comparisons under each of two proxies. For each pair, we calculated one difference per network, *d*_*s*_ = *Y*_*s,a*_ *− Y*_*s,b*_. A positive mean indicates a larger readout in module *a*; a negative mean indicates a larger readout in module *b*. To assess the evidence for a consistent difference, we randomly reversed the signs of these network-level differences 99,999 times and compared the resulting means with the observed mean. The same sign assignments were used across comparisons. The two-sided probability was (1 + *K*)*/*100,000, where *K* counts randomizations whose absolute mean was at least as large as the observed one; the minimum probability was 10^*−*5^. We report both the mean difference in the readout’s original units and the paired effect size *d*_*z*_ = *d̄/s*_*d*_, where *s*_*d*_ is the sample standard deviation of the 30 differences. The latter describes how large the average difference is relative to its variation across networks. Holm correction covered all 72 pairwise tests: six module pairs, six comparisons, and two proxies. Velocity level remained in this correction even though it is not displayed in the paired-readout plot, and the test family was not reduced according to the overall ANOVA results.

###### How to read and interpret the comparisons

In the paired-readout plot, each grey line connects the four modules from one network; coloured points show the means across networks. Brackets identify pairs for which both the overall ANOVA and the direct pairwise comparison passed their respective Holm-corrected 0.05 thresholds.

In the activity-magnitude and hidden-state-updating matrices, every entry means *row module minus column module*. The lower triangle gives the mean difference; the upper triangle gives *d*_*z*_. Matrix asterisks mark corrected pairwise significance alone, so an asterisk can appear without a corresponding bracket in the paired-readout plot.

The plot’s 95% Cousineau–Morey intervals emphasize differences within networks by removing each network’s overall offset. We calculated 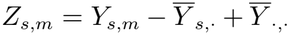 and plotted half-width 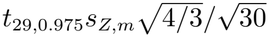 around the original module mean. Interval overlap is not a substitute for the paired tests.

These tests identify differences in standardized predictive contributions or landmark responses under the chosen hypothetical BOLD proxy. They do not measure absolute metabolic activity or establish a unique biological role. The controls differ across task variables and can explain different amounts of variance across modules; BG also receives the reward tag directly. A difference between modules for one variable does not establish that their difference changes across variables, which requires a module-by-task interaction test. Sign-flip tests assume independent networks and symmetric paired differences under the null. Some contrasts were strongly skewed, and neither Greenhouse–Geisser correction nor the within-network intervals resolves that limitation. Sign-flip assumptions follow the FSL randomise documentation; the interval correction follows Morey (2008).

**Figure 6b,c:**
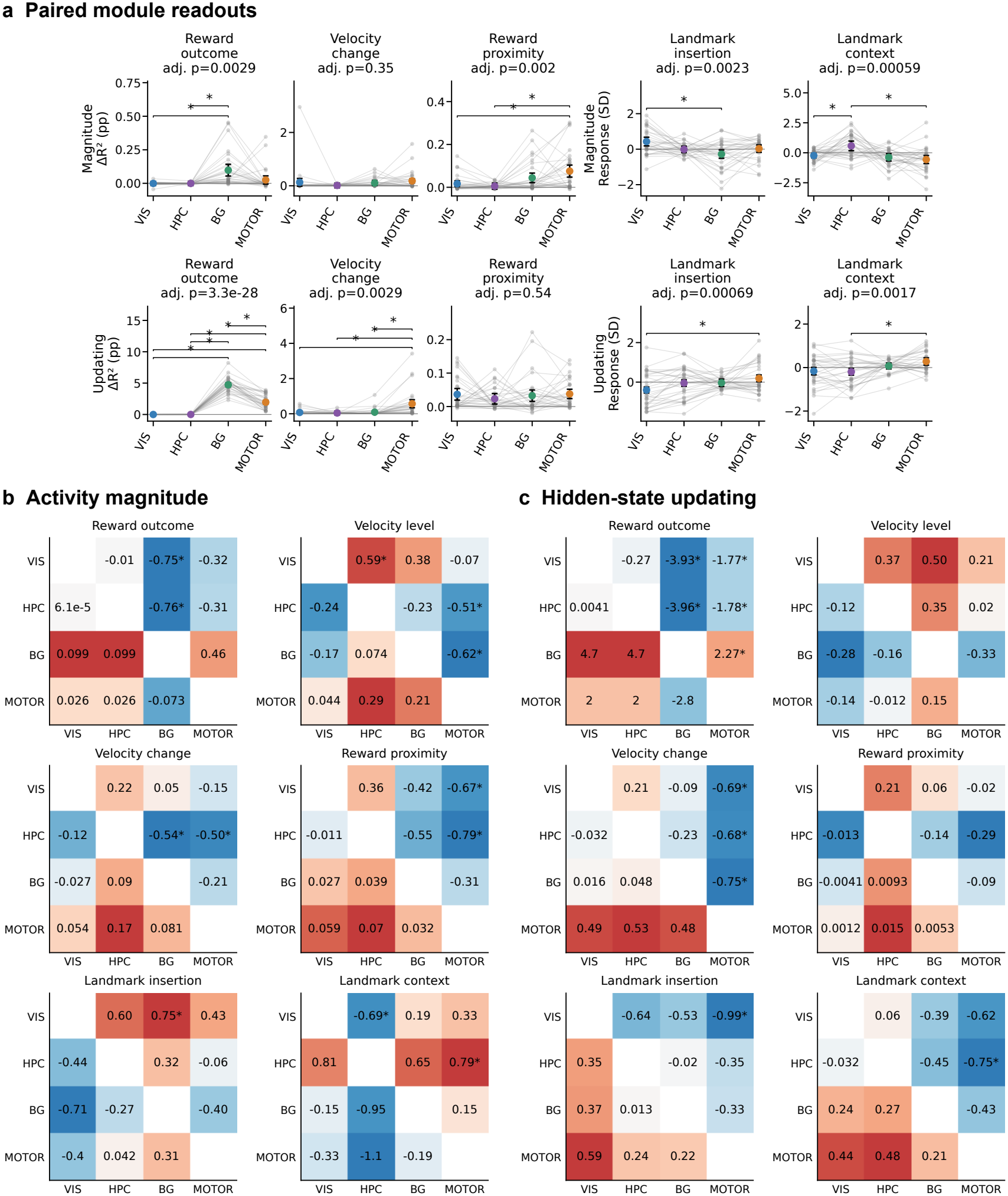
Appendix: Paired module comparisons across 30 networks. **(a)** Paired readouts: activity magnitude (top) and hidden-state updating (bottom). Grey lines connect modules within each network; coloured points are means with 95% Cousineau–Morey within-network intervals. First three columns: predictive gains in percentage points; last two: landmark responses in centered reference-SD units. Context is familiar minus altered. Titles give Greenhouse–Geisser omnibus probabilities, Holm-adjusted across 12 tests. Brackets require both the omnibus and pairwise tests to pass their respective corrected 0.05 thresholds. Axes have separate scales; interval overlap is not a pairwise test. **(b**,**c)** Pairwise matrices for activity magnitude (b) and hidden-state updating (c). Each entry compares row minus column module. Lower triangles: mean differences (percentage points for task Δ*R*^2^; centered reference-SD units for landmark responses). Upper triangles: paired effect size *d*_*z*_ . Asterisks mark two-sided sign-flip tests with Holm-adjusted *p <* 0.05 across all 72 comparisons, including velocity level, without omnibus gating. Red/blue indicate positive/negative differences; triangles are colour-normalized separately within each matrix. The same 72-test family applies to brackets in a. All tests pair the same 30 networks. These exploratory comparisons concern standardized readouts, not absolute metabolic activity or a module-by-task interaction. *Paired-comparison methods*

